# Continuous live imaging reconstructs a virtual mouse embryo with transcription factor programs and lineage trajectories

**DOI:** 10.64898/2026.12.18.775063

**Authors:** Kexin Xian, Shuaifang Yan, Xiaofeng Hua, Yingying Han, Fei Wu, Hongyu Zhou, Aibin He

**Author notes:** Correspondence (A.H.). Contributed equally to this work (Kexin Xian, Shuaifang Yan).

## Abstract

During mammalian gastrulation, coordinated changes in cell position, transcription factor (TF) activity, and developmental potential establish the embryonic body plan. How these processes unfold together remains difficult to resolve because continuous live imaging, lineage reconstruction, and molecular profiling are typically performed separately. Here, we combine long-term, single-cell-resolved live imaging with cross-embryo registration to reconstruct a spatiotemporal virtual mouse embryo spanning E5.5 to E8.5. By mapping six independently imaged TF reporters onto a common spatiotemporal reference, we reconstruct TF programs alongside cellular movements and probabilistic lineage trajectories. Continuous imaging reveals coordinated cell movements during primitive-streak formation and mesoderm specification. The virtual embryo reconstructs developing lineage trajectories across all three germ layers, revealing spatially heterogeneous TF programs and tissue-specific timing of fate bias and restriction. Retrospective lineage tracing maps ectoderm and notochord lineages to their E5.5 epiblast founders, identifying a single strongly fate-biased founder for the notochord. Together, these results establish a lineage-resolved virtual embryo that places TF programs, morphogenesis, and tissue allocation within a common four-dimensional framework.

**HIGHLIGHTS:**

- Continuous in toto live imaging resolves mouse development from E5.5 to E8.5 at single-cell resolution.
- Long-term cell tracking reveals coordinated morphogenesis and lineage allocation during gastrulation.
- A virtual embryo brings spatiotemporal TF dynamics and lineage trajectories into a shared framework.
- Digital lineage tracing maps tissue origins and the timing of lineage-associated fate bias and restriction.

## INTRODUCTION

Embryonic development requires the coordinated control of molecular state, cell behavior, and tissue organization. During mouse gastrulation, a geometrically simple epiblast is reorganized into ectoderm, mesoderm, and endoderm while the anterior-posterior (AP) axis is established and progenitors are positioned for subsequent organogenesis^1–8^. This transformation is accompanied by dramatic changes in embryonic morphology and the progressive diversification of lineage states and tissue fates^9,10^. Cells in different spatial and lineage contexts undergo dynamic changes in transcriptional and epigenetic programs^11–13^, while large-scale migration, ingression, proliferation, and tissue rearrangement reshape the developing embryo^14–19^. These processes are tightly coupled: molecular state influences cellular competence and behavior^20–22^, whereas spatial position, movement history, and local cellular interactions expose cells to changing developmental signals^23,24^ and influence their future potential^25,26^. The central developmental problem is therefore not simply to identify which genes mark a germ layer, but to determine how molecular state, spatial position, movement history, and lineage potential are coupled over time in individual cells.

Reconstructing lineage relationships across mammalian development has been approached using complementary molecular-recording and live-imaging strategies^27–29^. Recent prime-editing-based lineage-recording studies have substantially expanded the scale at which lineage diversification in the mouse can be measured^30,31^. By installing heritable molecular marks^32–35^ and coupling them with transcriptional profiling^36–39^, these approaches link ancestry to cell state and tissue fate across embryogenesis^30,31^. Their molecular readouts, however, do not directly record the continuous three-dimensional movements or changing spatial relationships of living cells in situ. Thus, how cell behavior and spatial context accumulate into lineage-resolved tissue organization throughout mouse gastrulation remains unresolved.

Transcription factors (TFs) provide a molecular entry point into this problem, but their interpretation requires temporal and spatial context^20–22,40^. Eomesodermin and Brachyury/T participate in exit from pluripotency, mesoderm specification, and the acquisition of migratory competence^41–46^; Foxa2 and Sox17 are associated with organizer and endoderm programs^47–50^; and Sox2 and Otx2 report early epiblast or ectoderm-associated states^51–53^. These factors are not static fate stamps. Their expression domains expand, contract, overlap, and shift as cells move through the primitive streak (PS) and as tissue composition changes^41,52,54,55^. Eomes, for example, contributes to both axis patterning and epithelial–mesenchymal transition (EMT)-related events^41,56^, whereas T and Eomes can jointly alter chromatin accessibility and the balance between pluripotency, mesendoderm, and ectoderm programs^42^. Foxa2 and Sox17 are similarly coupled to both identity and morphogenesis^23,57–60^. Thus, a population-level TF curve can reflect at least three processes: changes within individual cells, recruitment of new cells into the population, and changes in the mixture of current tissue states. Resolving these contributions requires measurements that preserve molecular signal together with cell position, movement, and native parent-daughter relationships.

Single-cell and spatial transcriptomic atlases have transformed our understanding of mouse gastrulation and early organogenesis by resolving cell-state diversity, transcriptional transitions, and regionalized gene-expression programs^61–72^. Dense temporal sampling has additionally enabled reconstruction of differentiation flows and multifurcating fate trajectories from molecular snapshots^73–79^, while spatial integration has situated these states within an anatomical reference^63,66,80–84^. These complementary approaches provide powerful molecular descriptions, but destructive sampling does not measure the continuous movement, division history, or parent–daughter relationships of the same living cells. Molecular lineage-recording approaches address ancestry over larger developmental intervals and can quantify reproducible fate biases and restriction across many cells, including in recently reported mouse embryonic lineage atlases^30,31,85^. However, recorded ancestry and inferred transcriptional transitions are not equivalent to direct observation of a cell’s changing three-dimensional position and reporter dynamics. An unmet need is therefore a common reference that places experimentally measured cellular behavior, independently measured fate regulation, and lineage-informed tissue outcomes into the same developmental coordinates.

Long-term live imaging provides the complementary measurement needed to address this gap. Selective-plane illumination and light-sheet microscopy made it possible to image large, developing embryos with reduced phototoxicity^86–89^, and whole-embryo studies demonstrated that cell movements can be reconstructed across gastrulation and early organogenesis^90–96^. Adaptive in toto imaging^93,97^ further showed that segmentation, cell linking, and embryo-scale reconstruction^95,98–101^ can remain feasible despite dramatic changes in embryo size and optical properties. However, the biological value of a 4D reconstruction depends on more than image acquisition. Segmentation errors, identity switches, missing links, cell divisions, left-censored trajectories, and tissue-label uncertainty can propagate through every downstream fate calculation. Benchmarking studies have therefore emphasized the need for explicit tracking quality control^102,103^, while recent scalable algorithms have made it practical to retain multiple segmentation hypotheses and resolve dense 3D trajectories^104^. In parallel, embryo-like stem-cell systems have demonstrated that many aspects of axis formation and germ-layer patterning can self-organize in vitro^105–110^, but these models do not replace the need to measure the native embryo when the question concerns embryo-wide geometry, lineage allocation, and the temporal coupling of cell movement to molecular state.

These complementary observations motivate an observational virtual embryo: an embryo-wide, cell-resolved reference that aligns developmental time, three-dimensional anatomy, molecular state, and representative lineage relationships^29,74,80,84,111–113^. Such a construct differs both from a conventional spatial expression atlas^80,114^ and from a purely molecular fate-trajectory model^73,115–118^. It can accommodate TF reporters measured in distinct living embryos, retain their experimental provenance, and associate changing expression domains with tissue movements and reconstructed ancestry. Crucially, the cross-embryo lineage forest represents statistically inferred correspondences among registered cells, not a single continuously observed native embryo or a validated prediction of an individual cell’s fate.

Here, we combine long-term in toto live imaging from E5.5 to E8.5, single-cell nuclear tracking, and cross-embryo spatiotemporal registration to construct a lineage-resolved virtual mouse embryo. Six TF reporters—Sox2, Otx2, T, Eomes, Foxa2, and Sox17—were imaged separately and computationally positioned within the same developmental reference. We first quantify germ-layer-associated cell movements and the spatial relationship between primitive-streak specification and later mesodermal positions in individual embryos. We then integrate tissue geometry, TF-expression dynamics, and representative lineage trajectories into a common virtual embryo, with independent spatial transcriptomic measurements supporting regional reporter patterns. Finally, retrospective descendants-based analyses identify the spatial origins of ectoderm- and notochord-contributing populations and reveal tissue-dependent timing of operational fate bias and restriction. Together, these data establish an experimentally grounded framework for relating molecular dynamics, morphogenesis, and reconstructed tissue allocation without assuming that statistical lineage correspondence itself proves irreversible fate commitment.

## RESULTS

### Long-term in toto imaging captures cellular and TF dynamics across early mouse development

To follow cell behavior alongside TF reporter activity, we combined long-term *ex vivo* culture, multiview light-sheet fluorescence microscopy, and computational reconstruction of nuclei and their trajectories (Figure 1A). Together, the datasets span approximately E5.5–E8.5 and include embryos carrying a ubiquitous nuclear label, as well as dual-color embryos carrying a nuclear label and one of six TF reporters: Sox2, Otx2, T, Eomes, Foxa2, or Sox17. Importantly, each dual-color dataset records a single TF reporter; the six reporters were imaged in separate embryos.

**Figure 1.**
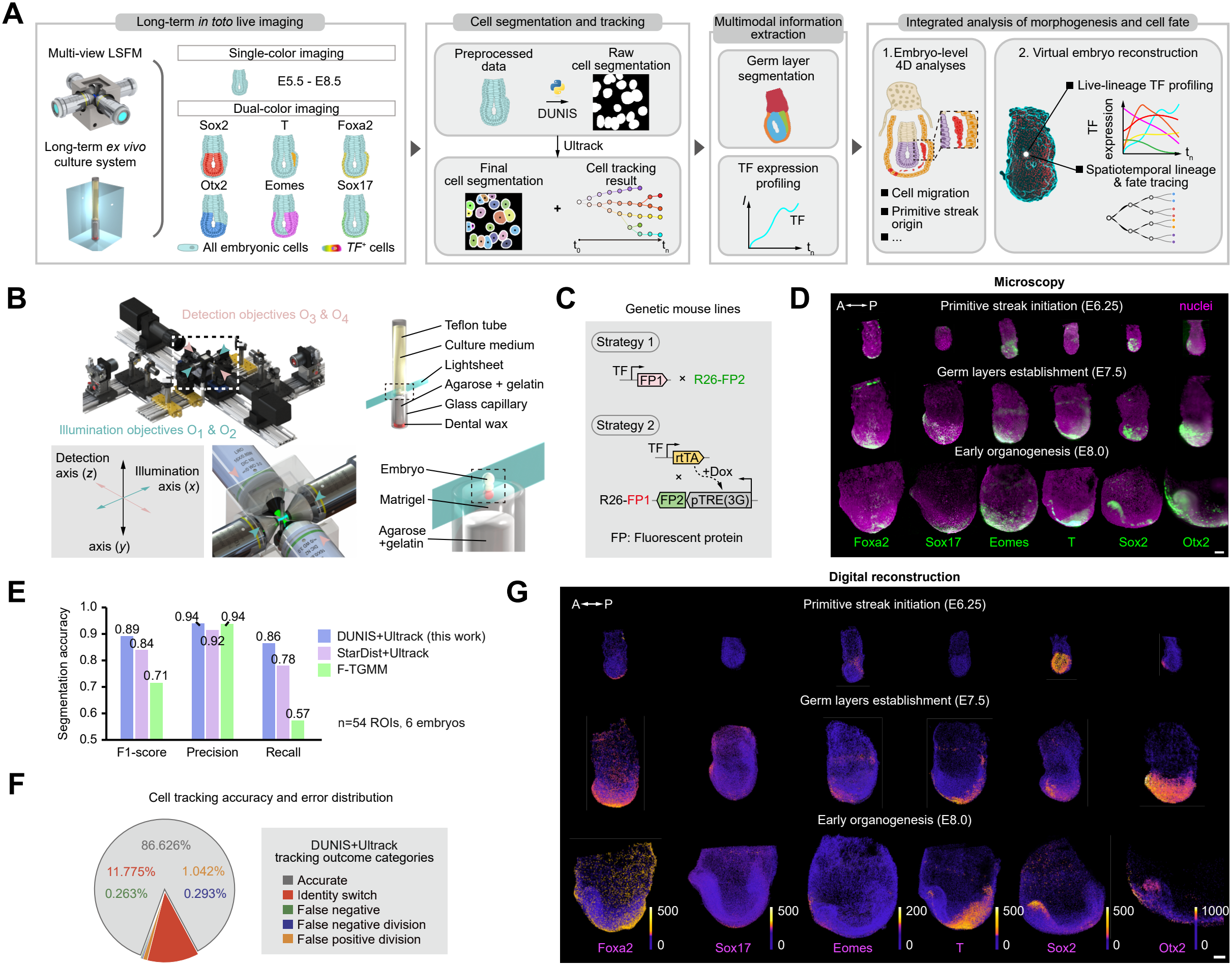
Long-term *in toto* multi-TF imaging reconstructs mouse development from E5.5 to E8.5 in 4D at single-cell resolution. **(A)** Overview of the experimental and computational workflow. Embryos expressing a ubiquitous nuclear marker, either alone or together with one of six TF reporters, were imaged. Image preprocessing, cell segmentation and tracking, germ-layer segmentation, and reporter-intensity extraction produced 4D reconstructed digital embryos for analysis of cell behavior and reconstruction of an average embryo. Each TF embryo was imaged separately. **(B)** Schematic of the multiview light-sheet microscope for live imaging and embryo mounting. The ectoplacental region was embedded in Matrigel supported by agarose-gelatin mixture. **(C)** Schematic of the genetic strategies used for dual-color imaging. Both strategies enable simultaneous visualization of TF expression and ubiquitous nuclear labeling throughout the embryo (See also Star Methods). **(D)** Representative dual-color maximum projections display the ubiquitous nuclear labeling (magenta) and the TF reporter (green) at approximately E6.25, E7.5, and E8.0. **(E)** Comparison of DUNIS+Ultrack, StarDist+Ultrack, and F-TGMM. Segmentation was assessed by comparing automated segmentation results with manual segmentation ground truth including 54 matched three-dimensional regions of interest (ROIs) from six embryos. F-TGMM was evaluated using its post-tracking segmentation output. Precision, recall, and F1 were calculated separately for each ROI, and bars show the median of each ROI-level metric. **(F)** Manual cell tracking quality assessment, classifying annotations as correct associations, identity switches, false-negative, false-negative divisions, or false-positive divisions. **(G)** Digital reconstructions showing the relative expression patterns of Foxa2, Sox17, Eomes, T, Sox2, and Otx2 at approximately E6.25, E7.5, and E8.0. Each point represents a tracked nucleus colored by fluorescence intensity (I) of the corresponding TF reporter. The six reporters were imaged in separate embryos. See also Star Methods. PS, primitive streak; Meso, mesoderm; Epi, epiblast; Ecto, ectoderm; ExE, extraembryonic compartment; A, anterior; P, posterior; SEM, standard error of the mean. Scale bars,100 µm (in D and G).

Building on methods for in toto imaging of post-implantation development and *ex vivo* embryo culture^119^, we adapted specimen support and optical access for sustained multiview acquisition^97,98^. The ectoplacental cone was embedded in Matrigel within an agarose-gelatin mounting assembly, while the embryonic body remained exposed to culture medium in a fluorinated ethylene propylene (FEP) tube (Figure 1B). This configuration accommodated changes in embryo size and shape while maintaining access from the illumination and detection axes.

We assessed developmental progression from E5.5 using morphology, embryo growth, and tissue-marker expression (Figure S1A-E). Embryos cultured for 24, 48, and 60 h underwent morphological changes broadly resembling those of freshly dissected E6.5, E7.5, and E8.0 embryos, respectively (Figure S1A). The proportion of embryos classified as developing normally declined with culture duration across five experiments (Figure S1B). Embryo length did not differ significantly between 24-h cultures and fresh E6.5 embryos (P = 0.79), whereas embryos cultured for 60 h were slightly longer than fresh E8.0 embryos (P = 0.001; Figure S1C). Immunostaining supported appropriate tissue organization: after 24 h, Foxa2, Brachyury, and Otx2 marked endodermal, mesodermal, and ectodermal territories, respectively; after 60 h, Foxa2, TnnI, and Otx2 marked endoderm, the developing cardiac region, and ectoderm (Figures S1D and S1E). Together, these observations support continued gastrulation and early organogenesis under the imaging conditions.

Two genetic strategies combined ubiquitous nuclear labeling with TF reporting: fluorescent reporters introduced at endogenous TF loci and TF-specific internal ribosome entry site-reverse tetracycline-controlled transactivator (IRES-rtTA) drivers coupled to doxycycline-responsive nuclear reporters (Figure 1C and Figure S2A-D). Immunostaining for the corresponding endogenous proteins supported spatial concordance with reporter fluorescence in the six reporter configurations examined (Figure S3). The live datasets showed the expected reorganization of TF expression domains: Eomes and T became enriched in the posterior PS region, consistent with prior studies documenting dynamic Eomes and T activity during axis formation, PS development, and germ-layer specification^41,54^. Sox2 remained broadly expressed in the epiblast early in gastrulation and became restricted toward anterior presumptive neuroectoderm, whereas Otx2 was initially expressed throughout the epiblast and progressively confined to anterior embryonic ectoderm^51,52^. Foxa2 was associated with axial and endodermal populations, consistent with its established expression and function in the node, notochord, axial mesendoderm, and endoderm^47,58^. Sox17 became enriched in endoderm and subsequently showed regionalized expression along the gut endoderm, consistent with its requirement for definitive endoderm development^49,57^. These dual-color image series could then place these reporter domains within the changing morphology of the whole embryo, from PS initiation through germ-layer establishment and early organogenesis, consistent with published molecular maps of mouse gastrulation and tissue organization (Figure 1D)^61,63^.

### Single-cell reconstruction connects cell behaviors with TF expression

We next converted the multiview image series into digital embryos through image preprocessing, nuclear instance segmentation and tracking (Figures 1A and S4A and S4B). We developed DUNIS (Dual U-Net Nuclear Instance Segmentation), a deep-learning-based nuclear instance segmentation pipeline. The segmentation network detected candidate nuclear centers and generated local three-dimensional masks, which were converted into foreground and contour representations. Ultrack combined these representations with interframe displacement information to select compatible segmentation hypotheses and temporal links, including parent-daughter relationships at divisions^104^. The resulting DUNIS–Ultrack workflow produced instance masks and trajectories that could be inspected against the original fluorescence images (Figure S5A).

We benchmarked nuclear instance detection against manually generated annotations from 54 matched 3D regions of interest (ROIs) across six embryos, including three single-color and three dual-color datasets (Figures 1E and S5B-S5E). Ground-truth masks for full stack and ROIs were produced through initial annotation followed by review and correction (Figure S6A and S6B). Median ROI-level F1 scores were 0.89 for DUNIS–Ultrack^104^, 0.84 for StarDist–Ultrack^104,120^, and 0.71 for the post-tracking F-TGMM^95^ output. Corresponding median precision values were 0.94, 0.92, and 0.94, while recall values were 0.86, 0.78, and 0.57, respectively. Thus, under a shared centroid-matching criterion, DUNIS–Ultrack primarily improved nuclear recovery while maintaining high precision (Figures 1E and S5B and S5C).

Manual tracking assessment classified linkages as correct or as identity switches, missed links, missed divisions, or spurious divisions (Figures 1F and S5D). Correct associations represented 86.626% of evaluated linkages, with identity switches accounting for the largest error category (11.775%; Figure 1F). Correct-linkage fractions were 86.949%, 87.136%, and 85.859% in the early, middle, and late intervals, respectively (Figure S5D and S5E). These results indicate broadly comparable tracking performance across developmental stages despite increasing tissue complexity.

Mapping TF reporter intensity to tracked nuclei further generated TF-resolved digital embryos (Figure 1G and Video S1). Eomes and T signals highlighted posterior streak-associated territories, consistent with their documented expression during mesoderm formation^41,54^. Sox2 and Otx2 reporters marked broader epiblast and anterior embryonic domains, whereas Foxa2 and Sox17 reporters sampled axial and endoderm-associated territories. Together, these reconstructions integrated nuclear position, movement, lineage relationships, and individual TF reporter signals, providing the data for embryo-level analysis and subsequent construction of the virtual embryo.

### Single-cell trajectories reveal coordinated movements during primitive-streak formation and mesoderm specification

In the mouse, PS develops adjacent to the posterior epiblast, where cells undergo ingression during gastrulation^17,121–123^. We then asked how cell behavior differs among embryonic germ layers, changes around stable ingression into the streak, and relates to the subsequent spatial distribution of mesodermal descendants. Representative time series showed the emergence and distal extension of PS over the first 6 h after PS onset (Figure 2A).

**Figure 2.**
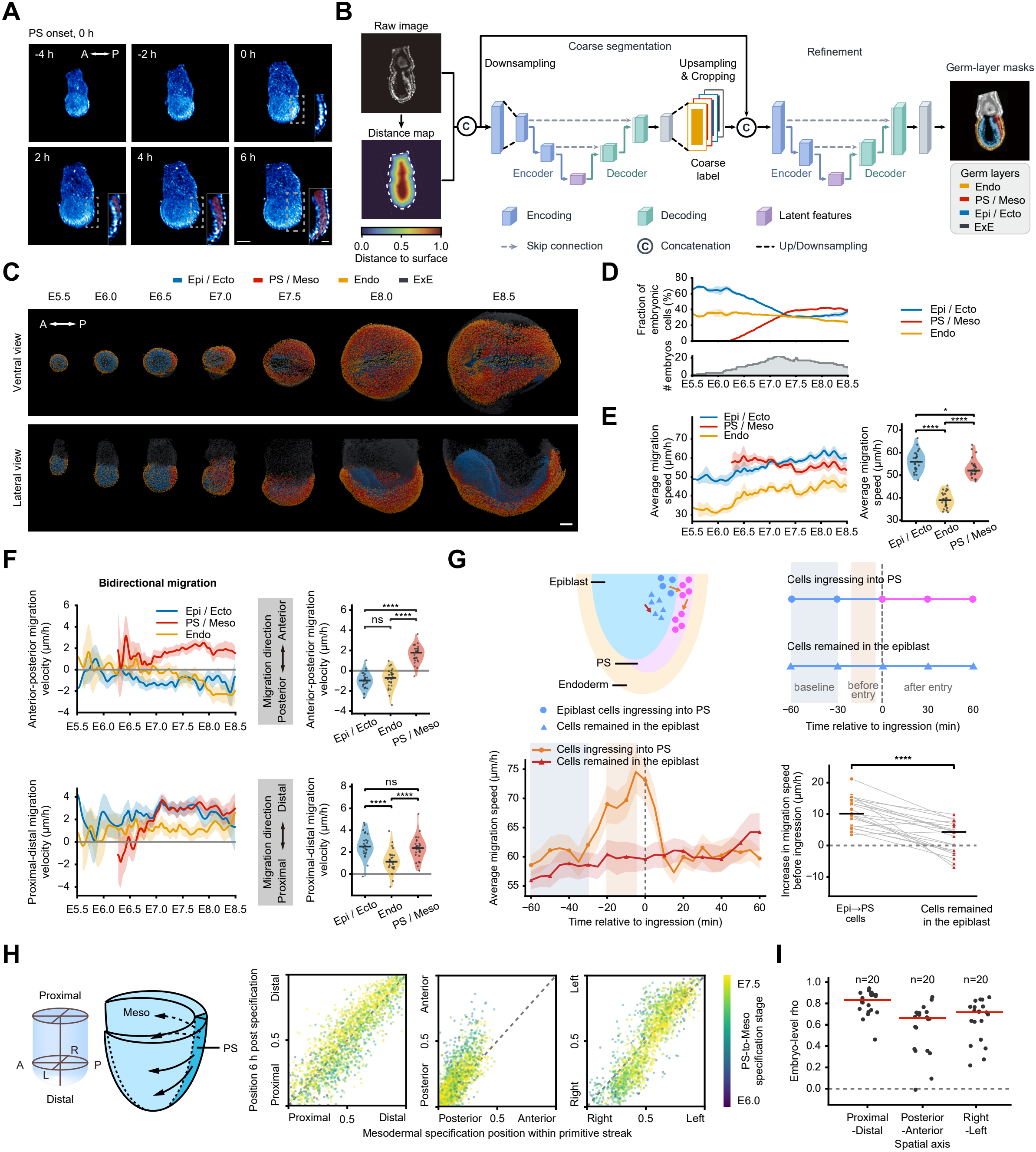
Lineage-resolved 4D reconstruction reveals coordinated cell migration during primitive streak formation and mesoderm specification. **(A)** Representative whole-embryo maximum-intensity projections from 4 h before to 6 h after primitive streak (PS) onset (0 h). Insets show the posterior region, with PS cells highlighted in red. The anterior–posterior orientation is indicated. Scale bars, 100 µm (whole-embryo views) and 20 µm (insets). **(B)** Schematic of germ-layer segmentation and reconstruction of germ layer organization. Raw image and corresponding normalized distance map were concatenated as a two-channel input to a cascaded nnU-Net-based model. The first stage generated coarse segmentations from downsampled inputs. Coarse predictions were then upsampled and cropped, and concatenated with the full-resolution image for refinement. The predicted masks were curated, and the resulting tissue labels were transferred to tracked nuclei to reconstruct germ-layer organization. **(C)** Representative ventral and lateral views of digital embryo reconstructions at E5.5–E8.5. Reconstructions were derived from three independently imaged embryos: one spanning E5.5–E6.5, a second spanning E7.0–E7.5, and a third spanning E8.0–E8.5. Scale bar, 100 µm. **(D)** Temporal changes in embryonic cell composition across 26 embryos, comprising 7 single-color and 19 dual-color TF-reporter datasets. For each embryo, cell fractions were calculated at each available imaging frame relative to the total number of epiblast/ectoderm (Epi/Ecto), primitive streak/mesoderm (PS/Meso), and endoderm (Endo) cells, excluding ExE, and then aligned to the reference developmental timeline. Curves and shaded ribbons show embryo-level means ± SEM, with coverage-weighted Gaussian smoothing for display (σ = 3 template frames). The lower gray plot indicates the number of contributing embryos. PS/Meso fractions below 0.2% were omitted from the displayed curve and ribbon to clarify the onset region. **(E)** Cell migration speeds across embryonic cell populations. Speeds were calculated from displacements between consecutive frames acquired at 5-min intervals and expressed in µm/h. Division-associated linkages and the fastest 0.1% of displacement measurements were excluded from speed and directional velocity analyses. Cell identity was assigned at the start of each displacement. Each embryo–frame–population combination with at least 20 valid linkages contributed its median speed. Left, time courses show across-embryo means ± SEM, with Gaussian smoothing for display (σ = 5 template frames) within continuous intervals supported by at least three embryos. Right, violin plots summarize one median speed per embryo and population; points represent embryos, and horizontal bars indicate across-embryo medians (n = 26 embryos). **(F)** Directional cell migration along the anterior–posterior (AP; top) and proximal–distal (PD; bottom) axes. Signed velocities were calculated using the same displacement linkages and embryo-level aggregation as in (E). Positive values indicate anterior or distal movement; negative values indicate posterior or proximal movement. Curves, shading, points, and horizontal bars are defined as in (E). **(G)** Increased migration speed before epiblast-to-PS ingression. Top, schematic of ingressing cells and matched cells that remained in the epiblast, with analysis windows defined relative to ingression (0 min). Bottom left, embryo-level mean migration speeds ± SEM for ingressing cells (orange circles) and retained epiblast cells (red triangles). Shaded regions indicate the baseline (−60 to −30 min) and pre-entry (−20 to −5 min) windows. Bottom right, changes in migration speed from baseline to the pre-entry window. Gray lines connect matched embryo-level observations; black bars indicate medians. The analysis included 1,194 matched cell pairs from 21 embryos. **(H–I)** Spatial correspondence between the site of PS-to-mesoderm specification and subsequent mesodermal position. (H) Schematic of the spatial coordinate system and scatter plots comparing source positions immediately before stable PS-to-mesoderm specification with the branch-weighted mean positions of observed mesodermal descendants 6 h later along the PD, AP, and left–right (LR) axes. Each point represents one specification event, colored by its approximate developmental stage. Dashed diagonals indicate identical source and descendant positions. (I) Embryo-level Spearman correlations between source and descendant positions along each spatial axis. Points represent individual embryos, and red lines indicate median correlations (n = 20 embryos). Statistical comparisons in (E–G) used two-sided paired Wilcoxon signed-rank tests with Benjamini–Hochberg (BH) correction. For (E) and (F), correction was applied to the three pairwise population comparisons for each metric. ****, BH-adjusted q < 0.0001; *, q < 0.05; ns, q ≥ 0.05. SEM, standard error of the mean.

To connect nuclear trajectories with tissue identity, we developed a germ-layer segmentation framework based on nnU-Net^124^ that combined nuclear fluorescence with a distance field encoding depth relative to the outer embryo surface (Figures 2B and S7A). Germ-layer masks predicted at five-frame intervals were curated and transferred to tracked nuclei, and identities were propagated along the intervening lineages. The reconstructions delineated the epiblast/ectoderm (Epi/Ecto), PS/mesoderm (PS/Meso), endoderm, and extraembryonic (ExE) compartments across the imaged stages (Figures 2C, S7B and S7C, Video S2). Agreement with manual germ-layer masks was evaluated separately by developmental interval and compartment using Dice coefficient, precision, and recall in nuclear EGFP and mCherry images (Figures S7D and S7E). For downstream analyses, cells assigned PS/Meso were designated as PS only when located within ±15° of the posterior midline before E7.5, and as mesoderm otherwise; cells assigned the Epi/Ecto label were designated as epiblast before E7.5 and as ectoderm from E7.5 onward.

To compare cellular behaviors across embryos, morphology-based temporal alignment mapped individual imaging series onto a common developmental timeline (Figure S8A). We then quantified embryonic germ-layer composition across 26 embryos (Figure 2D). Each embryo contributed equally wherever it provided observations, with up to 20 embryos represented at individual aligned time points. As development proceeded, the PS/mesoderm fraction increased while the epiblast/ectoderm fraction decreased; endoderm remained a substantial component. Extraembryonic cells were analyzed as a separate compartment and excluded from calculations of embryonic germ-layer proportions.

We first compared speed and direction of cell migration across three germ layers in 26 embryos. Cell migration speeds were measured over the native 5-min acquisition interval. Across 26 embryos, endodermal cells had lower migration speeds than Epi/Ecto and PS/Meso (median paired differences of 16.63 and 13.61 µm/h, respectively, for the other germ layers minus endoderm; q = 4.47 × 10^-8^ for both comparisons; Figure 2E). This relationship was retained with a 15-min measurement interval (Figure S8B), whereas the relative speed ordering of Epi/Ecto and PS/Meso changed with the measurement interval. Lower endodermal displacement speed was therefore the consistent germ-layer-level contrast. A notable feature of these data was that rapid cell migration was not restricted to PS/Meso cells, Epi/Ecto cells also showed high migration speeds, and before the early organogenesis interval ending around E8.5 their aligned mean speed could exceed that of PS/Meso cells (Figure 2E).

We then performed a more detailed analysis of where Epi/Ecto cells move rapidly and which movement directions contribute to their speed. Directional cell migration analysis revealed additional spatial organization (Figure 2F and S8C and S8D). The PS/Meso cells had a more anteriorly directed migration component than Epi/Ecto and endodermal cells, with median paired differences of 2.77 and 2.25 µm/h, respectively (q = 8.94 × 10^-8^ for both comparisons). Both Epi/Ecto and PS/Meso had greater distal-directed migration than endodermal cells (q = 4.92 × 10^-6^ and 7.75 × 10^-5^, respectively), whereas the Epi/Ecto-versus-PS/Meso proximal-distal (PD) contrast was not significant (q = 0.380), and no difference in migration speed along the left-right (LR) axis was found (Figure S8D). These comparisons identify germ-layer-associated differences in cell migration direction throughout the gastrulation. The directional results do not identify a single AP, PD, or LR bias that explains the higher Epi/Ecto migration speed. In a descriptive component decomposition, the 5-min embryo-level medians of absolute AP, PD, and LR components were each slightly higher for Epi/Ecto than for PS/Meso (24.48 versus 23.52, 20.60 versus 19.55, and 27.80 versus 25.93 µm/h, respectively; Figure S8E). These findings suggest that the higher Epi/Ecto displacement speed reflects larger or more heterogeneous movements across multiple axes, rather than a single preferred direction, and motivate subsequent analyses of where the rapid movement occurs and how its directional composition changes across development.

To investigate cellular behavior around primitive-streak ingression, we aligned stable epiblast-to-PS transitions and compared ingressing cells with nearby epiblast cells that did not enter the streak (Figure 2G). Controls were selected from the same embryo and frame within 30 μm of each ingressing cell. Both trajectories had to be continuously observable and free of divisions for 60 min before and after the transition.

Relative to the −60 to −30 min baseline, ingressing cells exhibited a larger speed increase during the −20 to −5 min pre-ingression interval. Across 1,194 matched pairs from 21 embryos, the median within-embryo difference in the speed change was 8.30 μm/h (q = 1.43 × 10⁻⁵). Thus, increased cell motility preceded the operationally defined onset of stable primitive-streak ingression.

Classical fate mapping established ordered relationships between PS origin and later mesodermal contribution, and live imaging has connected mesodermal trajectories to spatial assembly and cardiac allocation^1,2,7–10,95,125–132^. To determine whether the position at which cells undergo mesodermal specification within the PS is associated with their subsequent spatial distribution, we identified PS-to-mesoderm specification events and tracked their descendants over 6 h and 12 h (Figures 2H and S8F and S8G). We quantified the relative positions of cells along the proximal–distal (PD), anterior–posterior (AP), and left–right (LR) embryonic axes, accounting for changes in embryo size and cell divisions.

Across 20 embryos comprising 2,001 specification events, the positions of mesodermal descendants 6 h after specification were positively correlated with their original positions within the PS along all three axes (Figures 2H and 2I). The strongest spatial correspondence was observed along the PD axis (median embryo-level Spearman’s ρ = 0.831), followed by the AP (ρ = 0.663) and LR (ρ = 0.718) axes. Positive correlations were observed in 20/20, 19/20, and 20/20 embryos, respectively, indicating that mesodermal cells retain substantial positional organization despite extensive migration and proliferation. A separate 12-h analysis of 11 embryos (780 specification events) revealed similarly positive spatial associations (median ρ = 0.817, 0.717, and 0.651 for PD, AP, and LR, respectively; Figures S8F and S8G).

Together, these findings reveal that the position of mesodermal specification within the primitive streak is strongly associated with the subsequent spatial distribution of mesodermal descendants, indicating that spatial organization established during gastrulation persists despite extensive cellular rearrangements.

### A virtual embryo integrates TF dynamics, morphogenesis, and lineage trajectories

To combine cellular and molecular measurements obtained from different embryos, we developed DIGTRACING, a computational framework for reconstructing a virtual embryo spanning gastrulation and early organogenesis (Figure 3A). Embryos were first matched in developmental timing using morphology and anatomical landmarks, allowing differences in developmental rate while preserving event order. Similarity alignment followed by germ-layer-aware non-rigid registration parameterized by radial basis functions brought tissue geometry into a common spatial reference. Registered cells were aggregated within embryos and then across embryos using embryo-balanced weights to construct metacells, thereby limiting domination by heavily sampled specimens. Potential ancestral relationships between consecutive metacells were then evaluated using motion consistency, changes in TF expression, germ-layer correspondence, and evidence from native parent–daughter trajectories. These features defined candidate-parent probabilities, from which constrained sequential assignment selected representative lineage connections. The resulting lineage forest represents cross-embryo statistical correspondences, not a directly observed parent–daughter tree from one embryo.

**Figure 3.**
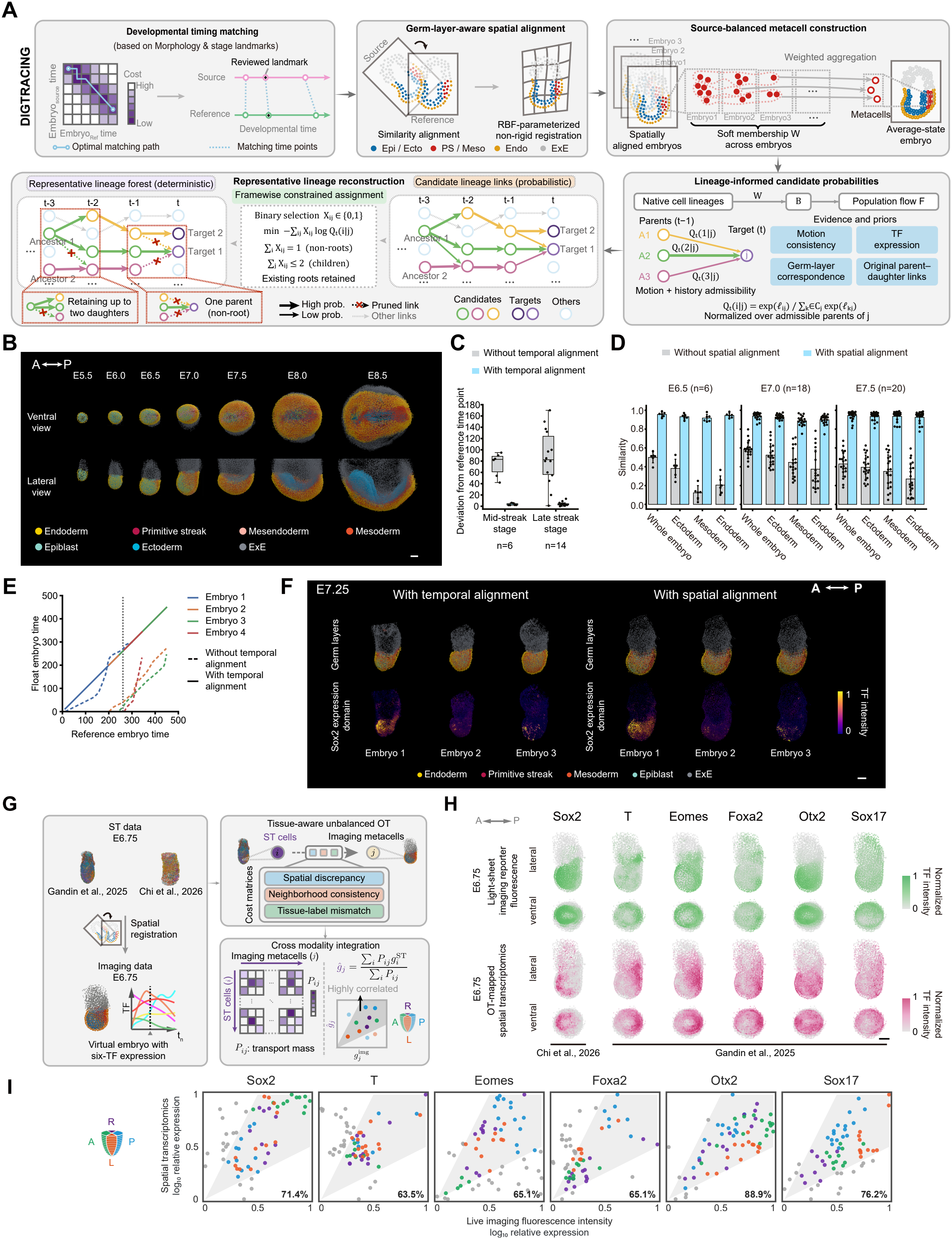
A spatiotemporal virtual embryo integrates lineage trajectories and transcription factor expression. **(A)** Overview of the DIGTRACING framework for constructing a spatiotemporal virtual embryo, integrating transcription factor (TF) reporter dynamics, and reconstructing average lineage trajectories. See also Star Methods. **(B)** Ventral and lateral views of the reconstructed virtual embryo from E5.5 to E8.5, colored by cell-type annotation. The arrow indicates the anterior–posterior axis. Scale bar, 100 µm. **(C)** Evaluation of temporal alignment at the mid-streak (n = 6) and late-streak (n = 14) stages. Points indicate deviations from the corresponding reference developmental time without (gray) and with (blue) temporal alignment, with zero indicating exact agreement. Box plots summarize the distributions. **(D)** Evaluation of spatial alignment at E6.5 (n = 6), E7.0 (n = 18), and E7.5 (n = 20). Morphometric similarity was quantified by Dice coefficient for the whole embryo and separately for ectoderm, mesoderm, and endoderm without (gray) and with (cyan) spatial alignment. Points represent individual embryos in comparison with the reference embryo. **(E)** Temporal mappings between the reference embryo and four Sox2 reporter embryos without (dashed lines) and with (solid lines) temporal alignment. Colors denote individual embryos. **(F)** Representative views of three Sox2 reporter embryos at E7.25 with temporal alignment alone (left) and with subsequent spatial alignment (right). Cell-type annotations (top) and normalized Sox2 reporter fluorescence (bottom) illustrate correspondence in embryo morphology, tissue organization, and TF expression across embryos. Reporter fluorescence was normalized independently for each TF to 0–1. Scale bar, 100 µm. **(G)** Integration of E6.75 spatial transcriptomic (ST) data with the imaging-derived average embryo. ST datasets (Gandin et al., 2025; Chi et al., 2026) were spatially registered to the stage-matched virtual embryo containing six imaging-derived TF reporter profiles. Tissue-aware unbalanced optimal transport (OT) establishes probabilistic correspondences between ST cells and imaging metacells using a composite cost incorporating spatial discrepancy, neighborhood consistency, and tissue-label mismatch. ST expression is then mapped to each imaging metacell as a transport-mass-weighted mean, enabling direct comparison of spatial gene-expression patterns between transcriptomic and live-imaging modalities. **(H)** Spatial distributions of Sox2, T, Eomes, Foxa2, Otx2, and Sox17 at E6.75 in lateral and ventral views. Live imaging-derived reporter fluorescence is shown in green, and OT-mapped ST expression is shown in magenta; gray points indicate low or undetected signal. For visualization, ST expression values were clipped to the 10th–100th percentile range for Sox2 and the 20th–100th percentile range for the remaining TFs, followed by rescaling to 0–1. Reporter fluorescence was normalized independently for each TF to 0–1. ST expression was derived from MERFISH for Sox2 (Chi et al., 2026) and CycleHCR for the remaining TFs (Gandin et al., 2025). Scale bar, 100 µm. **(I)** Regional comparison of imaging-derived reporter fluorescence and OT-mapped ST expression. The average embryo was partitioned into 64 candidate regions by intersecting four anatomical sectors—anterior (green), posterior (blue), right (purple), and left (orange)—with 16 compartments, excluding extraembryonic cells; 63 regions were retained for analysis. Each point represents paired regional mean values after transformation to log10 relative expression and subsequent per-gene min–max normalization. Gray shading indicates the interval between y = 0.5x and y = 2x on the normalized log10 relative-expression scale. Points within this interval are colored by anatomical sector, whereas points outside the interval are shown in gray. Percentages indicate the fraction of displayed regions falling within the shaded interval.

By integrating independently imaged reporters, this reconstruction placed six TF-expression domains within a shared anatomical and developmental framework. Registered molecular signals could therefore be compared at corresponding positions and stages, while reconstructed trajectories described plausible relationships between successive metacell states. The virtual embryo represented growth, primitive-streak extension, and the reorganization of embryonic and extraembryonic tissues from E5.5 to E8.5 (Figure 3B and Video S3). Each metacell retained information about its source observations, allowing integrated states to be traced back to the original datasets. Thus, the virtual embryo provided a shared reference for analyzing TF dynamics, morphogenesis, and inferred ancestry.

Temporal and spatial quality-control analyses supported this integration. Using manually annotated developmental landmarks, temporal alignment reduced the median absolute deviation from 83 to 2 frames at the mid-streak stage and from 82 to 3 frames at the late-streak stage (Figure 3C). We next assessed the effectiveness of spatial registration by quantifying morphological similarity between individual embryos and the stage-matched reference embryo using Dice coefficients, calculated for the whole embryo and separately for ectoderm, mesoderm, and endoderm. Spatial registration consistently improved morphological concordance across all four compartments at E6.5, E7.0, and E7.5 (Figure 3D). Temporal alignment of four independently imaged Sox2 reporter embryos demonstrated how differences in developmental progression were reconciled within a common developmental timeline (Figure 3E). Subsequent spatial registration improved anatomical correspondence among representative Sox2 embryos while preserving their original reporter expression patterns (Figure 3F).

We then assessed whether the integrated molecular domains agreed with spatial RNA measurements. At E6.75, tissue-aware unbalanced optimal transport^133–135^ mapped spatial transcriptomic expression onto the virtual-embryo coordinates using spatial proximity, neighborhood consistency and tissue-label match (Figure 3G). MERFISH measurements of Sox2^172^ and cycleHCR^136^ measurements of T, Eomes, Foxa2, Otx2 and Sox17 showed broadly similar expression patterns to their corresponding reporters (Figure 3H). Across 63 valid spatial regions, the fraction falling within the predefined comparison band on separately normalized fluorescence and RNA scales ranged from 63.5% for T to 88.9% for Otx2 (Figure 3I). We also compared RNA expression domains in Geo-seq-derived data with TF expression domains in the virtual embryo at E6.75 (Figure S9). These comparisons supported spatial agreement between the reconstructed reporter domains and an independently measured molecular modality.

Together, these results establish a data-driven virtual embryo that situates TF activity within a common developmental geometry and a statistically reconstructed lineage framework. This reference enables joint analysis of TF regionalization, germ-layer transitions, and subsequent tissue allocation.

### Spatiotemporal TF programs and lineage trajectories reveal germ-layer allocation in the virtual embryo

Having established a common spatiotemporal coordinate system, we next explored how TF programs unfold along developmental lineage trajectories during germ-layer formation. Mapping six independently imaged TF reporters onto the virtual embryo revealed distinct spatial and temporal expression patterns across germ layers (Figure 4A and Video S4). Before and around PS onset, Sox2 and Otx2 were broadly expressed in the epiblast, with stronger expression in anterior regions. As gastrulation progressed, Sox2 became increasingly restricted to the anterior epiblast and ectoderm, whereas Otx2 was also detected in anterior endodermal regions. Eomes emerged earlier and across broader domains than T, which became enriched in the PS and mesendodermal regions. In contrast, Foxa2 and Sox17 were predominantly expressed in endodermal and mesendodermal populations. These observations reveal temporally ordered and spatially heterogeneous TF programs accompanying germ-layer diversification.

**Figure 4.**
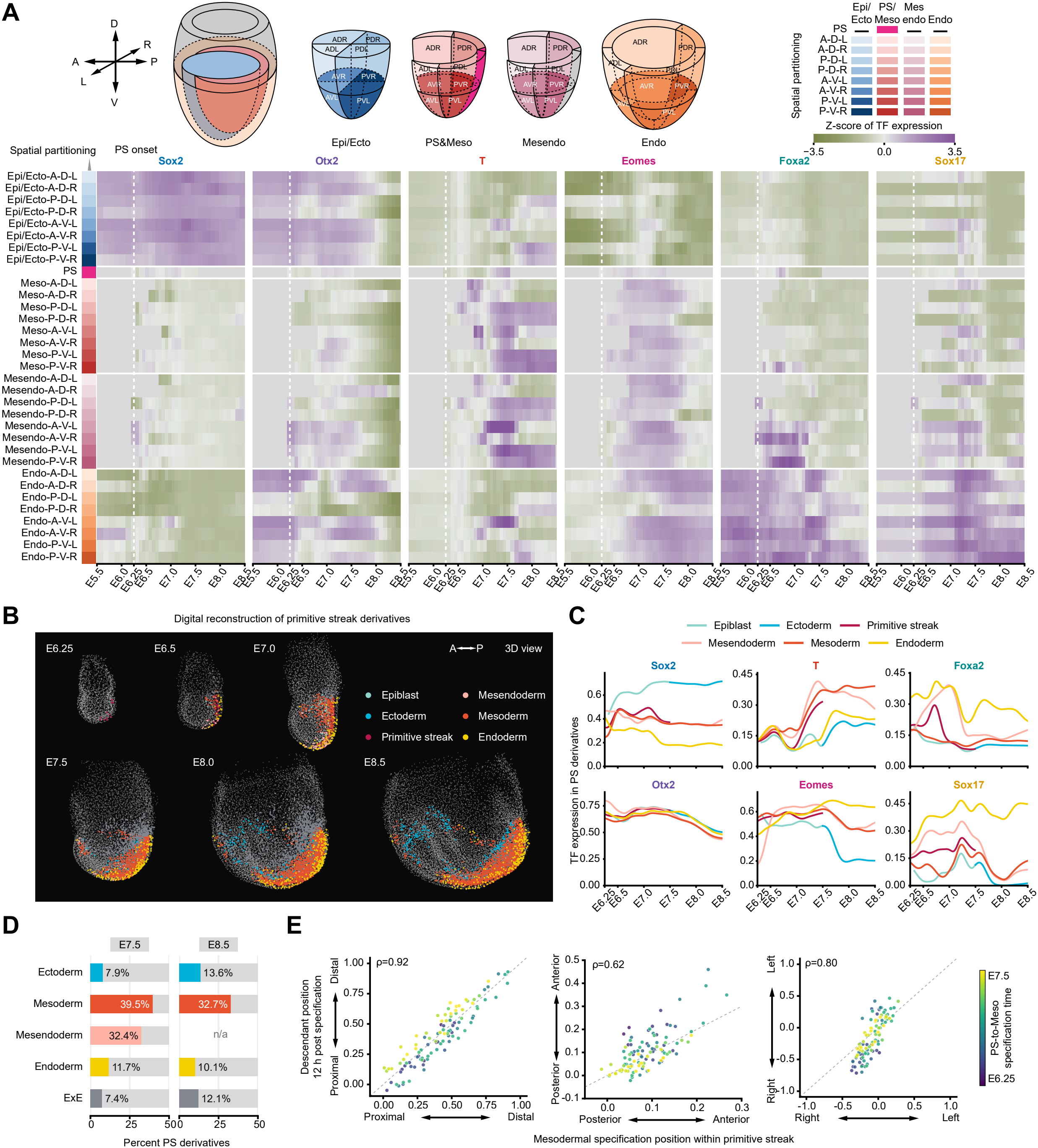
Spatiotemporal transcription factor dynamics and lineage allocation across early mouse development. **(A)** Spatiotemporal patterns of six transcription factors (TFs) across anatomically defined regions of the reconstructed average embryo from E5.5 to E8.5. Schematics illustrate the anatomical coordinates and spatial partitioning of the epiblast/ectoderm (Epi/Ecto), primitive streak and mesoderm (PS/Meso), mesendoderm (Mesendo), and endoderm (Endo). Each compartment was further subdivided according to anterior–posterior (A–P), dorsal–ventral (D–V), and left–right (L–R) coordinates. Heatmaps show the temporal expression profiles of Sox2, Otx2, T, Eomes, Foxa2, and Sox17 across these spatial regions. Rows represent anatomical regions grouped by tissue identity, and columns represent developmental time. Colors indicate Z-scored TF reporter expression. White dashed lines indicate the onset of primitive streak formation (PS onset). **(B)** Digital reconstruction of primitive-streak-derived populations during gastrulation. Representative 3D views of the average embryo from E6.25 to E8.5 show cells colored by cell-type annotation, illustrating the spatial distribution and developmental progression of primitive-streak derivatives. Gray points represent cells outside the highlighted populations. The arrow indicates the anterior–posterior axis. **(C)** Temporal dynamics of six TFs across germ-layer populations from E6.25 to E8.5. Line plots show mean reporter expression of Sox2, T, Foxa2, Otx2, Eomes, and Sox17 in the epiblast, ectoderm, primitive streak, mesendoderm, mesoderm, and endoderm. Colors indicate the corresponding populations. The profiles reveal distinct temporal patterns of TF expression during germ-layer specification and differentiation. **(D)** Primitive-streak contributions to individual germ-layer populations at E7.5 and E8.5. Horizontal bar plots show the percentage of cells within each indicated population that originated from the primitive streak, as determined by retrospective lineage reconstruction. **(E)** Spatial relationships between PS-to-mesoderm specification positions and the subsequent positions of their descendants. Scatter plots compare the spatial coordinates of cells at primitive-streak entry/mesodermal specification with those of their lineage-traced descendants along the proximal–distal (left), anterior–posterior (middle), and left–right (right) axes. Each point represents a reconstructed lineage correspondence, colored by the developmental stage of primitive-streak-to-mesoderm specification (E6.25–E7.5). Dashed lines indicate identity lines. Spearman’s rank correlation coefficients (ρ) are indicated.

We next used the virtual embryo to reconstruct the developmental trajectories of PS-derived cells (Figure 4B and S10A). PS-associated populations first emerged in posterior regions and progressively extended distally around E6.5. Their reconstructed descendants subsequently dispersed into distinct embryonic territories, with mesodermal cells spreading laterally and anteriorly, while mesendodermal descendants populated anterior endodermal regions. By E8.5, PS-derived lineages occupied diverse spatial domains corresponding to developing germ layers and tissues. These reconstructed trajectories provide a developmental context for examining how TF programs accompany lineage allocation.

To characterize these molecular transitions, we quantified TF reporter expression across reconstructed PS-derived populations (Figure 4C and Video S5). Sox2 remained enriched in epiblast and ectodermal populations, whereas T and Eomes increased in mesodermal and mesendodermal derivatives. Foxa2 and Sox17 were preferentially expressed in endodermal populations, while mesendodermal cells exhibited overlapping TF-expression patterns. Further analysis of lineage-associated specification potential revealed distinct TF profiles (Figure S10B): ectoderm-biased lineages retained higher Sox2 expression, endoderm-biased lineages were enriched for Eomes, Foxa2, and Sox17, and mesendodermal lineages displayed combined expression of Foxa2, Eomes, and T. Together, these findings reveal how spatially heterogeneous TF programs accompany the progressive diversification of PS-derived lineages.

We further quantified the distribution of reconstructed PS-derived cells across embryonic compartments (Figure 4D). At E7.5, PS-history cells accounted for 7.9%, 39.5%, 32.4%, 11.7%, and 7.4% in the ectodermal, mesodermal, mesendodermal, endodermal, and extraembryonic categories, respectively. At E8.5, the corresponding values were 13.6%, 32.7%, 10.1%, and 12.1% for ectodermal, mesodermal, endodermal, and extraembryonic categories, respectively. These analyses provide a quantitative view of the distribution of reconstructed PS descendants across developing embryonic compartments.

Finally, we examined whether the spatial position of mesodermal specification within the PS was associated with the subsequent distribution of reconstructed mesodermal descendants (Figure 4E). Across 102 specification events, source positions were strongly correlated with descendant positions along the proximal–distal axis (Spearman’s ρ = 0.924), with additional positive associations along the anterior–posterior (ρ = 0.621) and left–right (ρ = 0.798) axes. These associations were robust to alternative specification criteria (Figure S10C), indicating that the spatial organization of mesodermal specification within the PS remains reflected in the subsequent distribution of its descendants. These findings complement the directly observed cell trajectories in individual embryos (Figures 2H and 2I) and extend the analysis to reconstructed developmental lineages.

Together, these analyses demonstrate how the virtual embryo enables TF programs, developmental lineage trajectories, and spatial tissue allocation to be examined within a unified four-dimensional reference, providing a framework for investigating the molecular and cellular organization of mammalian gastrulation.

### Digital lineage tracing reveals the timing and spatial origins of embryonic tissue fates

Having established a lineage-resolved virtual embryo, we next investigated when and where embryonic tissue fates emerge during mouse development. The terminal tissue annotations used in this analysis were assigned manually from image-based tissue annotation and then transferred to the reconstructed cell records. We first reconstructed the developmental progression of germ-layer populations from E5.5 to E8.5 and their correspondence to embryonic tissues (Figure 5A and Video S3). The stage-resolved reconstruction captured the emergence of PS, mesoderm, and mesendoderm populations from E6.25 onward, followed by progressive diversification into embryonic tissues. At E8.5, ectoderm, mesoderm, and endoderm accounted for 42.6%, 41.4%, and 16.0% of embryonic cells, respectively. These analyses provide an embryo-wide reference for examining how early germ-layer populations correspond to later tissue identities.

**Figure 5.**
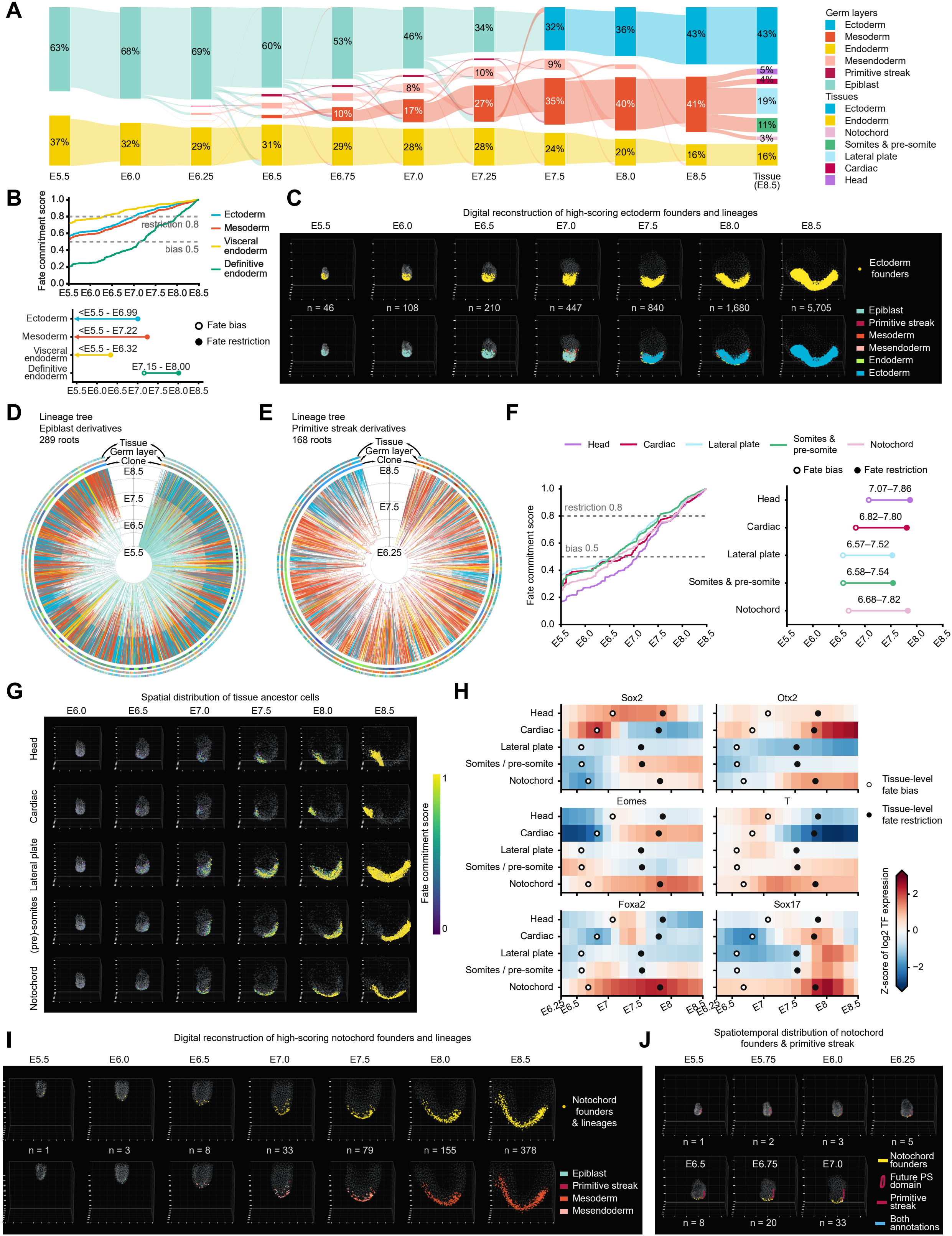
Digital lineage tracing reveals the timing and spatial origins of embryonic tissue fates. **(A)** Stage-resolved Sankey diagram showing germ-layer composition and transitions from E5.5 to E8.5, followed by the distribution of E8.5 cells across terminal tissue annotations. Ribbon widths represent the relative contributions between successive germ-layer annotations. The final germ-layer-to-tissue column represents a same-stage correspondence between germ-layer and tissue annotations among E8.5 cells, rather than an additional developmental transition. See also Star Methods. **(B)** Temporal emergence of lineage-based fate bias and restriction in progenitor populations contributing to ectoderm, mesoderm, visceral endoderm (VE), and definitive endoderm (DE). Top, population-level fate commitment scores, calculated as the number-of-descendants-weighted mean of individual ancestral fate scores within each target cohort. The cell-level fate commitment score is defined as the fraction of a cell’s reconstructed E8.5 descendants assigned to the target population, relative to all its reconstructed E8.5 descendants, including extraembryonic cells. VE-associated cohorts were defined by E5.5 endoderm ancestry, whereas DE-associated cohorts were defined by E5.5 epiblast ancestry with a recorded mesendoderm intermediate. Dashed lines indicate the operational thresholds for fate bias (0.5) and fate restriction (0.8). Bottom, developmental intervals between the first sustained crossings of these thresholds, requiring at least three consecutive template frames. Open and filled circles indicate fate bias and restriction, respectively. Left-pointing arrows indicate populations that had already reached the fate-bias threshold at E5.5. **(C)** Spatiotemporal reconstruction of high-scoring ectoderm founders from E5.5 to E8.5. Cells with an ectoderm fate commitment score greater than 0.8 were retrospectively identified based on the fraction of their reconstructed E8.5 descendants assigned to ectoderm. The same selected cells are shown in yellow (top) or colored according to their contemporaneous germ-layer annotations (bottom). Cell numbers at each stage are indicated. **(D** and **E)** Lineage forests reconstructed from epiblast-derived (D) and primitive-streak-derived (E) ancestral populations. The complete reconstructions included 443 epiblast roots present at E5.5 and 273 first-primitive-streak roots, respectively. For visualization, clones containing more than two observed terminal leaf nodes were retained, yielding 289 epiblast roots with 33,332 observed terminal leaves (D) and 168 primitive-streak roots with 8,067 observed terminal leaves (E). An observed terminal leaf represents the last recorded node of the reconstructed representative single-parent lineage forest of the virtual embryo and may occur before E8.5; earlier-ending branches were retained without additional filtering based on terminal survival, peak descendant number, or branch continuation. Radial position represents developmental time, and branch colors indicate the contemporaneous germ-layer annotations of daughter cells. From inner to outer, the peripheral rings indicate clone sectors, last recorded germ-layer identities, and last recorded tissue identities. **(F)** Temporal emergence of lineage-based fate bias and restriction toward five terminal tissue classes. Curves show population-level fate commitment scores, calculated as the descendant-number-weighted mean of cell-level fate commitment scores for the corresponding tissue-contributing ancestral populations. Dashed lines indicate the operational thresholds for fate bias (0.5) and fate restriction (0.8). Open and filled circles indicate the first threshold crossings sustained for at least three consecutive unsmoothed template frames, respectively. The corresponding developmental intervals are shown on the right. These lineage-derived landmarks reflect increasing enrichment of specific tissue outcomes among reconstructed descendants rather than direct measurements of irreversible fate commitment. **(G)** Spatiotemporal distributions of ancestors contributing to five terminal tissue classes. Three-dimensional reconstructions show the positions of tissue-contributing ancestors from E6.0 to E8.5 within the virtual embryo. Colored points represent contributing ancestors, with colors indicating their tissue-specific fate commitment scores. Gray points denote stage-matched background cells from the complete reconstructed embryo. **(H)** Spatiotemporal TF expression patterns associated with ancestral populations contributing to the five terminal tissue classes. Heatmaps show Sox2, Otx2, Eomes, T, Foxa2 and Sox17 across the ancestral populations contributing to Head, Cardiac, Lateral plate, Somites/pre-somite and Notochord. Signals were aggregated into 24 developmental template-frame bins and normalized relative to the five-tissue progenitor-union baseline. Colors indicate Z-scored log2-transformed TF expression. Open and filled circles indicate the tissue-level fate-bias (0.5) and fate-restriction (0.8) landmarks identified in (F), respectively, allowing comparison of TF-expression dynamics with the emergence of lineage-based tissue fate bias and restriction. **(I)** Spatiotemporal reconstruction of high-scoring notochord founders from E5.5 to E8.5. Cells with a notochord fate commitment score greater than 0.8 were retrospectively identified based on the fraction of their reconstructed E8.5 descendants assigned to the notochord. The same selected cells are shown in yellow (top) or colored according to their contemporaneous germ-layer annotations (bottom). Cell numbers at each stage are indicated. **(J)** Spatiotemporal relationship between retrospectively identified high-scoring notochord founders and cells annotated as primitive streak during early gastrulation. Three-dimensional reconstructions from E5.5 to E7.0 show high-scoring notochord founders (score greater than 0.8) that are not currently annotated as primitive streak (yellow), primitive-streak cells outside the high-score notochord cohort (magenta), and cells satisfying both criteria (cyan). Cell numbers at each stage are indicated.

We next quantified the emergence of lineage-associated fate bias and restriction by measuring the distributions of reconstructed E8.5 descendants among ancestral populations (Figure 5B). Using descendant-based fate commitment scores, we defined thresholds for fate bias (0.5) and restriction (0.8). Ectoderm, mesoderm, and visceral endoderm exhibited fate bias as early as E5.5 but reached the restriction threshold at distinct developmental stages (E6.99, E7.22, and E6.32, respectively). In contrast, definitive endoderm showed delayed fate bias and restriction, at E7.15 and E8.00, respectively. These findings reveal asynchronous emergence of lineage-associated fate bias and restriction across germ layers, with distinct developmental trajectories for visceral and definitive endoderm.

To identify the early origins of embryonic ectoderm, we retrospectively traced E8.5 ectodermal descendants to their ancestral populations (Figure 5C and Video S6). Remarkably, 46 epiblast cells at E5.5 exhibited strongly biased ectodermal lineage outcomes and were identified as high-scoring ectodermal lineage founders. Their reconstructed high-scoring cells increased to 447 cells at E7.0 and 5,705 cells at E8.5, occupying increasingly broad ectodermal territories. These early founders were preferentially distributed in the anterior epiblast, indicating that spatially biased ectodermal ancestry could be identified before the emergence of overt ectodermal tissue organization.

We further reconstructed embryo-wide lineage forests rooted in E5.5 epiblast cells or cells at their first recorded PS state (Figures 5D and 5E). These lineage forests captured heterogeneous developmental trajectories and tissue outcomes, revealing distinct patterns of lineage allocation from epiblast and PS progenitors. Notably, mesodermal descendants were more prominently represented in the PS-rooted forest than in the epiblast-rooted forest (48.7% versus 35.3% of observed terminal leaves). Applying a more stringent threshold of at least 20 descendants per root retained complex lineage branching patterns while preferentially displaying larger lineage families (Figures S10D and S10E). Together, these reconstructions provide an embryo-wide framework for exploring how early developmental progenitors contribute to diverse tissue outcomes.

Extending the fate-commitment-score analysis to embryonic tissues revealed distinct developmental schedules of lineage-associated fate bias and restriction (Figure 5F). Lateral-plate and somite/pre-somite lineages exhibited early fate bias around E6.57–E6.58, followed by notochord (E6.68), cardiac (E6.82), and head (E7.07) populations. In contrast, fate restriction occurred later, around E7.52–E7.54 for lateral-plate and somite/pre-somite lineages and E7.80–E7.86 for cardiac, notochord, and head lineages. Thus, embryonic tissue lineages exhibited distinct temporal patterns of fate bias and subsequent restriction, revealing developmental heterochrony in tissue-associated lineage allocation.

These changes in lineage-associated fate were accompanied by progressive spatial organization and distinct TF-expression programs (Figures 5G and 5H). Early tissue-contributing ancestors showed substantial spatial overlap, whereas tissue-associated populations progressively occupied more distinct territories, including the axial localization of notochord-associated cells and broader distributions of lateral-plate and somite/pre-somite populations. Correspondingly, TF-expression trajectories differed among tissue-associated lineages, with early Sox2 enrichment in head- and cardiac-associated ancestors, subsequent Otx2 and Eomes enrichment in cardiac-associated populations, and later T expression in somite/pre-somite lineages. Notochord-associated cells exhibited dynamic combinations of T, Eomes, Foxa2, Sox17, and Otx2, illustrating the molecular heterogeneity accompanying the emergence of distinct tissue lineages.

Together, these findings establish the virtual embryo as a framework for retrospectively reconstructing the spatial origins, developmental trajectories, and timing of fate bias and restriction across embryonic tissues. By placing reconstructed ancestry, spatial organization, and TF-expression dynamics within a common developmental reference, this virtual embryo provides new opportunities to investigate how embryonic tissue identities emerge during mammalian development.

### Retrospective lineage tracing identifies a high-scoring notochord lineage founder at E5.5

Finally, we asked whether the virtual embryo could retrospectively identify the earliest ancestors of the notochord (Figures 5I and 5J; Video S7). Tracing 378 E8.5 notochord cells back through reconstructed developmental lineages identified 41 notochord ancestral cells at E5.5. Strikingly, only one of these 41 cells, an epiblast cell with a notochord fate commitment score of 0.850, had already reached a strongly notochord-biased state at E5.5. This cell therefore represented the earliest retrospectively identifiable high-scoring notochord lineage founder in the reconstruction. The number of high-scoring cells increased from 1 at E5.5 to 3, 8, 33, 79, 155 and 378 at E6.0, E6.5, E7.0, E7.5, E8.0 and E8.5, respectively (Figure 5I), progressively acquiring mesendodermal and mesodermal identities while becoming concentrated along the embryonic axis. Spatial mapping further localized these early high-scoring notochord founders near the prospective distal PS region before streak formation and subsequently near the distal region of the established PS (Figure 5J). These findings demonstrate the capacity of the virtual embryo to retrospectively identify an early notochord lineage founder and reconstruct its subsequent developmental trajectory.

We next reconstructed the lineage trees of the 41 E5.5 ancestor cells to quantify their later notochord-associated output (Figure S10F). These ancestors generated 4,840 E8.5 terminal descendants, including 378 notochord cells and 4,462 cells of other terminal tissues. The unique high-scoring E5.5 founder generated 17 notochord descendants, corresponding to 4.5% of the total E8.5 notochord output. None of the other 40 E5.5 ancestors showed a comparable fate commitment score; their scores ranged from 0.004 to 0.466. The ancestor that generated the largest number of notochord cells produced 49 notochord descendants, accounting for 12.96% of the total E8.5 notochord output, but its fate commitment score was only 0.216 because these cells arose among 227 total E8.5 terminal descendants. Thus, the lineage reconstruction distinguishes a single early strongly fate-biased founder for the notochord, from other ancestor cells that contributed to notochord lineages.

Together, these analyses provide a direct example of how the virtual embryo can retrospectively identify an early, spatially positioned notochord founder and reconstruct the subsequent distribution of its tissue-associated output. By placing reconstructed ancestry, spatial organization and TF dynamics within a common developmental reference, the virtual embryo provides a framework for resolving how early cellular states and positions relate to later tissue allocation during mammalian development.

## DISCUSSION

Our study establishes a four-dimensional virtual mouse embryo that brings continuous cellular dynamics, spatiotemporal transcription factor (TF) programs, and developmental lineage trajectories into a common reference spanning E5.5 to E8.5. By combining long-term in toto live imaging with cross-embryo registration and digital lineage reconstruction, we extend conventional developmental atlases beyond separately acquired molecular states and cellular trajectories. The virtual embryo provides a quantitative reference for examining how cell movements, transcriptional programs, and developmental ancestry unfold together during gastrulation and early organogenesis. It enables retrospective mapping of tissue progenitors, identification of their early spatial origins, and characterization of the timing of lineage-associated fate bias and restriction. Rather than merely visualizing embryonic morphology, this framework makes it possible to ask when and where developmental lineages emerge within the evolving embryo.

A particularly important advance is extending continuous in toto imaging to E5.5, capturing a biologically distinct period before primitive-streak (PS) formation. Landmark embryo-wide imaging studies, including McDole and colleagues, principally reconstructed development from the early-streak E6.5 stage onward^93^. The preceding E5.5–E6.5 interval encompasses anterior–posterior patterning^137,138^, establishment of the prospective streak territory, PS initiation, and the onset of germ-layer specification^4–6^. Beginning at E5.5 therefore does more than extend the observation window: it enables direct examination of the pre-streak epiblast and retrospective tracing of later tissue lineages to ancestors present before gastrulation. We detected a transient acceleration of epiblast cells before PS ingression and found that mesodermal specification positions within the PS were strongly associated with subsequent descendant distributions. Together, these observations connect early cell behavior and positional organization with the transition from the pluripotent epiblast to spatially organized germ layers.

A second advance is the reconstruction of developmental ancestry within an embryo-wide, continuously evolving anatomical reference. Genetic lineage-recording approaches have generated extensive cell ancestry histories and important insights into developmental fate diversification^30,31^. Our virtual embryo offers a complementary view: lineage trajectories can be examined together with cellular movements, tissue geometry, and registered TF programs in four dimensions. Epiblast- and PS-rooted lineage forests captured heterogeneous developmental trajectories and distinct tissue outcomes. Moreover, the spatial positions of mesodermal specification events remained associated with later descendant positions along all three embryonic axes, both in directly tracked embryos and in virtual-embryo analyses. These results provide a way to investigate how early positional organization is reflected in subsequent tissue allocation.

The virtual embryo also reveals that lineage-associated fate bias and restriction arise on distinct developmental schedules. Descendant-based quantitative analyses identified early fate bias in ectoderm, mesoderm, and visceral endoderm, but delayed enrichment and restriction of definitive-endoderm-associated outcomes. At the tissue level, lateral-plate and somite/pre-somite populations reached fate-bias and restriction landmarks earlier than cardiac, notochord, and head-associated populations. These tissue-specific trajectories reveal pronounced developmental heterochrony, rather than a single synchronous progression of fate allocation. Distinguishing visceral-endoderm and epiblast-derived definitive-endoderm histories is particularly informative because their different developmental origins^139–141^ lead to markedly different lineage-output trajectories.

Retrospective reconstruction further identified the early spatial origins of embryonic tissue lineages. At E5.5, 46 high-scoring ectoderm lineage founders were concentrated preferentially in the anterior epiblast; their reconstructed descendants subsequently occupied the expanding ectoderm. In the notochord analysis, tracing 378 E8.5 notochord cells backward identified 41 E5.5 ancestors, among which a single epiblast cell met the high-scoring notochord-founder criterion. The high-scoring cells expanded and became progressively concentrated along the embryonic axis, with early positions near the prospective distal PS territory. These examples demonstrate how the virtual embryo can recover candidate ancestral populations and spatial trajectories for specific tissues, providing testable starting points for the study of early tissue origins.

An important distinguishing feature of this resource is the mapping of six independently imaged TF reporters onto the same developmental reference. Cross-embryo registration reveals temporally ordered and spatially heterogeneous TF programs across germ layers, PS derivatives, and tissue-associated ancestral populations. Placing these programs alongside reconstructed lineage trajectories enables molecular-state changes to be examined with respect to cell movements and the emergence of tissue-specific lineage outcomes. Independent spatial transcriptomic comparisons provide complementary support for the regional expression patterns. Thus, the virtual embryo adds a molecular dimension to embryo-wide live imaging and a continuous anatomical and lineage context to molecular developmental atlases.

Looking ahead, the virtual embryo provides a foundation for increasingly comprehensive and predictive studies of embryogenesis^142^. Additional TF and signaling reporters, spatial transcriptomics^84,143,144^ and single-cell multi-omics^12^ can expand molecular coverage, while prospective clonal tracing^145^ and targeted perturbations can test predicted tissue origins and relationships between regulatory programs and cell-fate allocation. Extending the approach to later organogenesis^119^ and stem-cell-based embryo models^108,109^ may enable comparative studies of developmental trajectories across biological contexts^80,146^. By establishing a continuous, lineage-resolved reference from the pre-streak epiblast to early organogenesis, our study provides a framework for understanding how the mammalian body plan emerges in space and time.

## LIMITATIONS OF THE STUDY

Several limitations should be considered when interpreting the virtual embryo. First, the six TF reporters were imaged in separate embryos and registered to a shared developmental reference; the resulting TF programs are not simultaneous measurements of all six factors in the same living cell. Second, although native cell trajectories were experimentally tracked within individual embryos, cross-embryo lineage relationships were computationally reconstructed. The representative lineage forest therefore captures inferred, probabilistic developmental ancestry rather than a complete, experimentally observed genealogy of one embryo. Tracking accuracy, alignment, and germ-layer annotation can affect downstream analyses.

Third, fate-bias and restriction landmarks are retrospective measures based on the distributions of reconstructed E8.5 descendants; they do not independently demonstrate irreversible fate commitment. Likewise, the identified E5.5 ectoderm and notochord founders represent high-scoring reconstructed ancestors rather than proven exclusive founders. Prospective lineage labeling and perturbations will be needed to validate these predictions. Finally, the present virtual embryo spans mouse E5.5–E8.5; future extensions will require additional temporal coverage and molecular measurements, particularly for later organogenesis and other developmental systems.

## RESOURCE AVAILABILITY

### Lead contact

Requests for further information and resources should be directed to and will be fulfilled by the lead contact, Aibin He.

### Materials availability

All resources generated in this study are available from the lead contact with a completed materials transfer agreement upon reasonable request.

### Data and code availability

- Processed datasets, including single-embryo lineage and tissue annotations, TF intensity measurements and the reconstructed spatiotemporal virtual embryo atlas, will be made available through https://github.com/Helab-bioinformatics/VirtualEmbryoDataset.
- The core analysis code supporting this study, including cell segmentation and tracking, germ-layer segmentation, virtual embryo reconstruction, and spatial transcriptomic mapping and validation, has been deposited in the https://github.com/Helab-bioinformatics/VirtualEmbryo.
- Any additional information required to reanalyze the data reported in this paper is available from the lead contact upon request.

## ACKNOWLEDGMENTS

We thank all members of the He Laboratory for comments on this article; members of the Neil C. Chi laboratory for the MERFISH data at E6.75; Ruibin Xi for providing technical support; staff at the Laboratory Animal Research Center at Peking University for assistance with animal experiments; staff at Optical Imaging Core Facility of National Center for Protein Sciences at Peking University in Beijing, China, for technical help with the Confocal LSM 710 and Dragonfly High Speed Spinning Disk Confocal Microscope. Part of the analyses was performed on the Biomedical Computing Platform of National Biomedical Imaging Center, Peking University. A.H. was supported by grants from the National Natural Science Foundation of China (32192401 and 32625003), the National Basic Research Program of China (2021YFA1100100), and the Peking-Tsinghua Center for Life Sciences.

## AUTHOR CONTRIBUTIONS

A.H. conceived and supervised the study. K.X. imaged live embryos, performed immunostaining and imaging, and analyzed the data. S.Y. developed computational algorithms and performed video visualization. X.H. contributed to germ layer segmentation analyses. Y.H. contributed to F-TGMM parameter adjustment and mapping of imaging and ST data. F.W. contributed to mouse characterization. H.Z. provided the technical assistance for cell segmentation and tracking. K.X., S.Y., and A.H. wrote the paper. All authors participated in data discussion and interpretation.

## DECLARATION OF GENERATIVE AI AND AI-ASSISTED TECHNOLOGIES IN THE WRITING PROCESS

During the preparation of this work, the authors used ChatGPT and Codex to assist with code development and manuscript proofreading. After using these tools, the authors reviewed and edited the content as needed and take full responsibility for the content of the published article.

## SUPPLEMENTAL INFORMATION

Document S1. Figures S1–S10 and Tables S1-S5

Video S1. Transcription factor expression dynamics in individual gastrulating mouse embryos, related to Figure 1

Video S2. 4D digital reconstruction of cell lineages during mouse gastrulation, related to Figure 2

Video S3. Cell lineage and tissue organization in the virtual mouse embryo, related to Figure 3

Video S4. Spatiotemporal transcription factor expression in the virtual mouse embryo, related to Figure 4

Video S5. Transcription factor expression dynamics across germ layers in primitive streak derivatives, related to Figure 4

Video S6. Retrospective tracing of the ectoderm lineage in the virtual mouse embryo, related to Figure 5

Video S7. Bidirectional tracing of the notochord lineage in the virtual mouse embryo, related to Figure 5

## STAR★METHODS

### KEY RESOURCES TABLE

| REAGENT OR RESOURCE | SOURCE | IDENTIFIER |
|---|---|---|
| Antibodies |  |  |
| Goat anti-SOX2 | R&D | Cat# AF2018; RRID:AB_355110 |
| Goat anti-OTX2 | R&D | Cat# AF1979;<br>RRID:AB_2157172 |
| Rabbit anti-FOXA2 | CST | Cat# 8186S;<br>RRID:AB_10891055 |
| Goat anti-SOX17 | R&D | Cat# AF1924;<br>RRID:AB_355060 |
| Rabbit anti-Brachyury | CST | Cat# 81694S;<br>RRID:AB_2799983 |
| Rabbit anti-EOMES | Abcam | Cat# ab183991;<br>RRID:AB_2721040 |
| Goat anti-cardiac troponin I | Abcam | Cat# ab56357;<br>RRID:AB_880622 |
| Alexa Fluor 488 Donkey anti-mouse | Thermo Fisher | Cat# A21202;<br>RRID:AB_141607 |
| Alexa Fluor 555 Donkey anti-goat | Thermo Fisher | Cat# A21432; RRID:AB_2535853 |
| Alexa Fluor 555 Donkey anti-rabbit | Thermo Fisher | Cat# A31572; RRID:AB_162543 |
| Alexa Fluor 647 Donkey anti-goat | Thermo Fisher | Cat# A21447; RRID:AB_2535864 |
| Chemicals, peptides, and recombinant proteins |  |  |
| DMEM | Thermo Fisher | Cat# 11054020 |
| Fetal bovine serum | Gibco | Cat# 16000–044 |
| Penicillin–streptomycin | HyClone | Cat# SV30010 |
| HEPES | Zenith biotech | Cat# ZEHP-050 |
| GlutaMAX | Gibco | Cat# 35050-061 |
| Matrigel | ABW | Cat# 827035 |
| Gelatin | Sigma | Cat# G1890 |
| Agarose, low gelling temperature | Macklin | Cat# A916128 |
| PFA | Sigma | Cat# P6148 |
| DAPI | Thermo Fisher | Cat# P36935 |
| Triton X-100 | Sigma | Cat# T8787-50ML |
| Glycine | AMRESCO | Cat# 0167-1KG |
| Experimental models: Organisms/strains |  |  |
| Mouse: Rosa26-nTnG | Jackson lab | No.023537 |
| Mouse: Rosa26-nMnG-pTRE(3G)-H2BGFP | This paper | N/A |
| Mouse: Eomes-IRES-rtTA | This paper | N/A |
| Mouse: T-IRES-rtTA | This paper | N/A |
| Mouse: Sox17-mCherry | This paper | N/A |
| Mouse: Foxa2-loxP-EGFP-loxP-IRES-rtTA | This paper | N/A |
| Mouse: Otx2-mKate2 | This paper | N/A |
| Mouse: Otx2-IRES-rtTA | This paper | N/A |
| Mouse: Sox2-IRES-rtTA | This paper | N/A |
| Mouse: Col1a1-TRE-H2BGFP | This paper | N/A |
| Software and algorithms |  |  |
| DIGTRACING | This paper | https://github.com/Helab-bioinformatics/VirtualEmbryo |
| DUNIS | This paper | https://github.com/Helab-bioinformatics/VirtualEmbryo |
| Tissue-aware unbalanced OT | This paper | https://github.com/Helab-bioinformatics/VirtualEmbryo |
| Python 3.11.14 | Python Software Foundation | https://www.python.org/ |
| Ultrack 0.7.1 | Bragantini et al. | https://github.com/royerlab/ultrack |
| PyTorch 2.9.0+cu128 | PyTorch contributors | https://pytorch.org/ |
| MONAI 1.6.0 | MONAI Consortium | https://github.com/Project-MONAI/MONAI |
| NumPy 2.2.6 | NumPy developers | https://numpy.org/ |
| SciPy 1.17.1 | SciPy developers | https://github.com/scipy/scipy |
| pandas 3.0.1 | pandas development team | https://pandas.pydata.org/ |
| scikit-image 0.26.0 | scikit-image contributors | https://scikit-image.org/ |
| Zarr 3.1.5 | Zarr developers | https://zarr.dev/ |
| Matplotlib 3.10.8 | Matplotlib development team | https://matplotlib.org/ |
| scikit-learn 1.9.0 | scikit-learn developers | https://scikit-learn.org/ |
| Other |  |  |
| Teflon FEP Tubes | Zeus Inc. | Custom order |
| Petri dishes | Falcon | 351008 |
| Incubator | Thermo Fisher | Forma 371 |
| Confocal microscope | Zeiss | LSM 710 |
| Epifluorescence microscope | Nikon | Ts2R |
| 488-nm laser | Coherent | OBIS 488-50 |
| 561-nm laser | Coherent | OBIS 561-50 |
| Galvanometric scanner | Thorlabs | GVS001 |
| Scan lens | Thorlabs | SL50-CLS2 |
| CFI Plan Fluor 10X W water-dipping objective | Nikon | CFI Plan Fluor 10X W |
| Objective piezo stage | Physik Instrumente | P-625.1CD |
| Light-sheet piezo stage | Physik Instrumente | Q-545 |
| CFI75 LWD 16X W water-dipping objective | Nikon | CFI75 LWD 16X W |
| ORCA-Flash4.0 V3 scientific CMOS camera | Hamamatsu Photonics | C13440-20CU |
| Gas mixer | Live Cell Instrument | FC-9 |
| Water-bath unit | Spring Instrument | HH-US |
| Peristaltic pump | Masterflex | 77200-62 |

## EXPERIMENTAL MODEL AND STUDY PARTICIPANT DETAILS

### Animals

All experiments were performed according to the protocols (IMM-HeAiB-1) approved by the IACUC of Peking University. All mice were maintained on a C57BL/6 background and housed under standard 12-h light-dark cycle conditions in a certified animal facility.

The following mouse lines were used in this study: C57BL/6J for WT, ROSA-nTnG (JAX#023537), ROSA26-loxp-mCherry-SRm160-wpre-bGHpA-loxp-EGFP-SRm160-pA&pTRE(3G)-H2BGFP-pA (abbreviated as ROSA26-nMnG), Eomes-2×HA-3×Flag-IRES-rtTA-wpre-pA (abbreviated as Eomes-rtTA), Sox17-2×HA-3×Flag-P2A-3×NLS-mCherry-wpre-pA (abbreviated as Sox17-mCherry), Otx2-2×HA-3×Flag-P2A-2×NLS-mKate2-NLS-wpre-pA (abbreviated as Otx2-mKate2), Otx2-2×HA-3×Flag-IRES-rtTA-wpre-pA (abbreviated as Otx2-rtTA), T-2×HA-3×Flag-IRES-rtTA-wpre-pA (abbreviated as T-rtTA), Sox2-2×HA-3×Flag-IRES-rtTA-wpre-pA (abbreviated as Sox2-rtTA), Foxa2-2×HA-3×Flag-loxp-P2A-3×NLS-EGFP-wpre-pA-loxp-IRES-rtTA-wpre-pA (abbreviated as Foxa2-EGFP-rtTA), Col1a1-TRE-H2BGFP and EIIa-cre. Pregnant TF-rtTA::ROSA-nMnG mice were injected with 2 mg doxycycline intraperitoneally 12 h before dissection and live imaging.

ROSA26-nMnG, Eomes-rtTA, Sox17-mCherry, Otx2-mKate2, Otx2-rtTA, T-rtTA, Sox2-rtTA and Foxa2-EGFP-rtTA mouse lines were generated by Gempharmatech Co. Ltd. Targeted genome modification was accomplished through zygote microinjection of the donor vector together with Cas9 and gRNAs. Founder mice were subsequently genotyped by PCR analysis of genomic DNA extracted from tail biopsies.

## METHOD DETAILS

### Microscope layout and main system components

We constructed a custom light-sheet fluorescence microscope for live imaging. The system comprised four principal modules: (1) two opposing light-sheet illumination arms, (2) two opposing fluorescence-detection arms, (3) an environmental-control system for *ex vivo* culture, and (4) an electronic control and data-acquisition system.

The two illumination arms provided bilateral excitation. Excitation at 488 and 561 nm was supplied by OBIS 488-50 and OBIS 561-50 lasers, respectively (Coherent). Beam scanning was implemented using GVS001 galvanometric scanners and SL50-CLS2 scan lenses (Thorlabs). The positions of the illumination objectives were adjusted using Q-545 piezo stages (Physik Instrumente). Each illumination arm terminated in a CFI Plan Fluor 10X W water-dipping objective (10x, NA 0.30; Nikon).

Fluorescence was collected from opposite sides of the specimen through the two detection arms. Each detection arm used a CFI75 LWD 16X W water-dipping objective (16x, NA 0.80; Nikon) and a 200-mm-focal-length tube lens (ITL200; Thorlabs). The detection objectives were mounted on piezoelectric stages (P-625.1CD; Physik Instrumente) to enable rapid scanning along the z axis. Images were recorded using ORCA-Flash4.0 V3 scientific CMOS (sCMOS) cameras (C13440-20CU; Hamamatsu Photonics). The illumination and detection objectives were arranged around a shared culture chamber to enable dual-sided excitation and dual-sided detection. The system provided an imaging volume of 832 × 832 × 800 μm³ (x × y × z). The spatial resolution of the imaging system, measured using sub-diffraction fluorescent beads (T7270; Life Technologies), was 450 ± 10 nm laterally and 2.0 ± 0.2 μm axially.

The environmental-control module maintained the specimen under *ex vivo* culture conditions throughout image acquisition. Gas composition was regulated using an FC-9 gas mixer (Live Cell Instrument). Temperature control was provided by HH-US water-bath units (Spring Instrument). Temperature probes and an oxygen meter were used to monitor the culture environment.

The electronic-control system synchronized the lasers, galvanometric scanners, piezoelectric stages, and cameras during volumetric acquisition. Image acquisition and downstream processing were performed on two high-performance workstations configured with Intel Xeon E5-2687W v2 processors, 256 GB DDR3 memory, Adaptec 72405 RAID controllers, and Samsung 840 EVO 1-TB solid-state-drive arrays.

### Embryo culture

Female mice aged 6–8 weeks were housed with sexually mature male mice (8–12 weeks old) for mating at 4 p.m. The presence of a copulatory plug the following morning was denoted as embryonic day 0.5 (E0.5), after which plug-positive females were housed individually.

Pregnant females were euthanized by cervical dislocation, and the abdominal cavity was opened to isolate the uterus containing the embryos. The uterus was immediately transferred into pre-warmed dissection medium (DM; DMEM supplemented with 1% penicillin–streptomycin, 11 mM HEPES, 1× GlutaMAX, and 10% fetal bovine serum; filter-sterilized) maintained at 37°C. All surgical instruments used for embryo dissection were sterilized with 75% ethanol prior to use.

Under a stereomicroscope, uterine muscle layers and surrounding adipose tissue were carefully removed using fine forceps. The isolated decidua was transferred into DM. A small opening was made on the decidua followed by the gentle removal of the decidual tissue surrounding the embryo which would release the embryo. A 32G needle attached to a 1 mL syringe was then used to carefully remove Reichert’s membrane. Throughout the embryo isolation procedure, direct mechanical contact with the embryo itself was strictly avoided, as physical damage can result in abnormal development or embryonic lethality.

Embryos with Reichert’s membrane removed were transferred into culture medium (25% CM; DMEM supplemented with 1% penicillin–streptomycin, 11 mM HEPES, 1× GlutaMAX, and 75% homemade rat serum; filter-sterilized) and cultured long-term in a humidified incubator at 37°C with 5% CO2.

### Sample preparation and imaging of mouse embryos

Embryos were cultured for 1 h prior to live imaging to select those exhibiting normal developmental morphology. The concentration of doxycycline was 0.05 mg/mL in the medium when imaging the TF-rtTA::ROSA26-nMnG embryos. Glass capillary tubes were sequentially filled with a mixture of 2% low-melting-point agarose supplemented with 3% gelatin, followed by Matrigel. Embryos selected for imaging were transferred into the capillary and immobilized by embedding the ectoplacental cone within the Matrigel. A fluorinated ethylene propylene (FEP) tube filled with culture medium (CM) was then carefully inserted into the capillary, which was subsequently tightly sealed using dental wax and affixed to a nickel-plated ring. The assembled module was transferred into the imaging chamber, where a strong magnet at the bottom of the chamber immobilized the nickel-plated ring. During imaging, the chamber atmosphere was maintained with 5% CO_2_, 20% O_2_, and nitrogen supplied at a flow rate of 120 cc/min. Time-lapse volumetric imaging datasets were typically acquired with a z-step interval of 2 or 2.5 μm. To minimize phototoxicity and photobleaching, images were acquired every 5 min for ubiquitously expressed fluorescent signals and every 25 min for TF signals. Following acquisition, imaging datasets were temporally trimmed based on embryonic morphology and image quality to define the time windows retained for analysis (Table S1).

### Whole-mount immunostaining of E5.5–E8.5 mouse embryos

E5.5-E8.5 mouse embryos were dissected and washed once with 1× PBS, then embryos were fixed with 4% PFA in PBS at 4 °C overnight. Embryos were then washed in 1× PBS for 5 min three times at room temperature, permeabilized in 1× PBS supplemented with 0.5% Triton X-100 and 0.1 M glycine for 30 min at room temperature. After permeabilization, embryos were blocked in 1× PBS supplemented with 10% normal donkey serum and 0.1% Triton X-100 for 1-2 h at room temperature, and incubated overnight at 4 °C with primary antibodies, diluted in blocking solution. Then, embryos were rinsed in 1× PBS supplemented with 0.2% TritonX-100 three times for 5 min each, incubated for 2 h at room temperature with secondary antibodies diluted in blocking solution, counterstained with DAPI (1 μg/mL in PBS) for 10 min, and washed with PBS for 5 min three times. For E8.5 mouse embryos, they were additionally embedded in 2% low-melting-point agarose for fixation during imaging. Embryos stained were further imaged with Confocal LSM 710 and dragonfly high speed spinning disk confocal microscope for E8.5 embryos.

### Image preprocessing

Volumetric fluorescence time series were stored as chunked Zarr arrays in (time, z, y, x) order and processed independently for each embryo. Preprocessing comprised restoration and fusion of opposing detection views, exclusion of the ectoplacental cone (EPC), and correction of translational and rotational drift. For dual-color acquisitions, the nuclear reference channel provided the spatial transformations used to align the secondary fluorescence channel.

The opposing detection views of the reference channel were deconvolved independently using DEXP^147^. Deconvolution was performed for five iterations using a theoretical 31 × 31 × 31-voxel point-spread function parameterized by the detection optics and the lateral and axial sampling intervals, together with Wiener–Butterworth back-projection^148^. Camera-offset subtraction and removal of slowly varying haze were applied according to the settings specified for each image series. View-intensity equalization was disabled.

The second-camera volume was mirrored along the final spatial axis to match the orientation of the first-camera volume. Opposing views were aligned by three-dimensional translational registration, and the estimated registration models were stored and applied to the corresponding frames during fusion. Padding accommodated the inter-camera displacement. Registered views were combined using local Tenengrad-gradient weights^147^, which weighted the contribution of each view according to local image sharpness. Fused volumes were assembled on a common spatial canvas and stored as unsigned 16-bit Zarr arrays.

The EPC was excluded using time-resolved binary masks defining the embryonic region. Each mask was a two-dimensional image in the (y, x) plane and was broadcast along the z axis. Voxels outside the mask were set to zero, whereas intensities within the retained region were preserved. For dual-color acquisitions, masks were matched between channels using the recorded correspondence between acquisition time points and applied in the appropriate image coordinate system.

Global translational drift was corrected using the register_timelapse function in Ultrack^104^. Images were down-sampled twofold in the lateral dimensions while retaining the original axial sampling. Relative displacements between neighboring volumes were estimated by multidimensional phase cross-correlation^149^ and accumulated to obtain the temporal registration transforms. Translations were applied using first-order interpolation, with zero-valued padding outside the image support. The voxel spacing associated with the resulting analysis grid was updated to reflect the lateral downsampling.

Residual rotation about the optical z axis was corrected using axial maximum-intensity projections. Background-corrected projections were transformed to polar coordinates around their intensity-weighted centers, and angular displacements were estimated by phase cross-correlation^149,150^. The resulting rotations were applied to the corresponding three-dimensional volumes by rotating each (y, x) plane about the recorded center, using first-order interpolation and zero-valued boundaries.

For dual-color data, the secondary channel was resampled to the same lateral resolution and aligned using the time-matched transformations derived from the reference channel. The recorded operations were applied in their prescribed order: spatial padding, an initial three-dimensional translation, rotation about the optical z axis, and a subsequent translation. This preserved the ordering of the geometric transformations and placed both channels on a shared spatial grid. The resulting preprocessed volumes were used for nuclear segmentation and cell tracking.

### Nuclear segmentation and cell tracking

Nuclei were segmented independently at each time point from preprocessed images using DUNIS (Dual U-Net Nuclear Instance Segmentation), a two-stage three-dimensional convolutional neural network pipeline. The first stage identified candidate nuclear centers and estimated their spatial extents, whereas the second stage predicted an instance mask around each retained center^151^. Inference was restricted to foreground bounding boxes, and image intensities were transformed as log(1 + intensity) before being supplied to either network. Both networks were used with pretrained weights in evaluation mode.

Candidate centers were identified using a three-dimensional U-Net–based detector with auxiliary center-localization and spatial-extent outputs. The detector incorporated instance normalization and encoder–decoder skip connections, with downsampling and upsampling restricted to the lateral dimensions to accommodate anisotropic image sampling. Images were processed in overlapping tiles of 256 × 256 × 32 voxels, with strides of 240 × 240 × 24 voxels, in (y, x, z) order. Candidate centers were defined by local maxima in the localization response within the predicted foreground. Tile-edge predictions were cropped, and duplicate detections in overlapping regions were suppressed during assembly. Candidate-specific bounding boxes were reconstructed from six predicted directional extents. Three-dimensional non-maximum suppression was subsequently applied using an intersection-over-union threshold of 0.3, with candidates ranked by predicted bounding-box volume.

For each retained center, a 48 × 48 × 16-voxel patch in (y, x, z) order was extracted directly from the fluorescence image without resizing; regions extending beyond the image boundary were zero padded. Following the same logarithmic intensity transformation, patches were processed by a compact residual three-dimensional U-Net^152^ with a base width of eight channels, instance normalization, encoder–decoder skip connections, and squeeze-and-excitation blocks^153^. The network produced two-class voxel logits, and the class with the larger logit determined the binary instance mask. Predicted masks were returned to the original (z, y, x) axis order and positioned in the full image volume using the corresponding detection coordinates and crop offsets.

Overlapping masks were reconciled in descending order of predicted mask volume. A candidate was associated with the dominant existing instance when their overlap covered at least 85% of the candidate mask. Otherwise, a candidate was retained as a new instance only if it contributed at least 64 previously unlabeled voxels and these represented at least 35% of its predicted volume. Accepted masks filled only previously unlabeled voxels. Candidates failing these criteria were associated with an overlapping instance or omitted, and merged identifiers were reconciled after all candidates had been processed. The resulting per-frame instance maps were stored as 32-bit unsigned-integer Zarr arrays on the input spatial grid, with zero representing background. These initial instance identifiers did not encode temporal identity.

For cell tracking, per-frame instance maps generated by DUNIS were converted into foreground and contour maps using the labels_to_contours function in Ultrack^104^. Nonzero instance labels defined the Boolean foreground map, and outer instance boundaries defined the floating-point contour map. No Gaussian smoothing was applied (sigma=None). These maps, together with image-derived inter-frame displacement fields, were supplied to Ultrack for tracking.

Ultrack generated segmentation hypotheses using an area-based hierarchical watershed (ws_hierarchy=“area”). The foreground threshold was set to 0.5, the minimum and maximum region-size parameters were set to 50 and 2,000 voxels, respectively (min_area=50, max_area=2000), and small-component prefiltering used min_area_factor=4.0. The minimum frontier threshold was set to 0.01 (min_frontier=0.01). Candidate links between consecutive time points were constructed with displacement-field compensation. Distances were calculated using the dataset-specific voxel spacing to account for anisotropic sampling. Candidate predecessors were searched within 10 μm of each motion-compensated target position (max_distance=10.0), and at most 12 candidate links were retained per target hypothesis (max_neighbors=12). The distance-weight coefficient was set to zero (distance_weight=0.0).

Compatible segmentation hypotheses and temporal links were jointly selected by integer linear programming using Gurobi. Link weights were transformed using a power function with an exponent of 2 and zero bias (link_function=“power”, power=2.0, bias=0.0). Appearance, disappearance, and division weights were each set to −0.001 (appear_weight, disappear_weight, and division_weight). Optimization used 50-frame core windows (window_size=50), with up to five additional frames on each side for overlap handling (overlap_size=5), and a relative optimality-gap tolerance of 0.01 (solution_gap=0.01). The selected solution was exported as cell trajectories and track-labeled segmentations.

### Ground-truth annotation for nuclear instance segmentation

Ground-truth masks for nuclear instance segmentation were established using both full-stack and region-level annotation. For model development, one whole-expression training dataset was manually annotated throughout the complete three-dimensional image stack. Every visible nucleus across the stack was manually delineated and assigned a unique instance label. The full-stack masks were reviewed against the corresponding raw light-sheet fluorescence volume using orthogonal views when necessary, and nuclear boundaries and instance labels were corrected until agreement was reached (Tables S2 and S3).

For quantitative evaluation, we generated 54 independent three-dimensional ROIs from six mouse embryos, including three whole-expression and three dual-channel datasets, spanning different developmental stages. Each ROI comprised 64 × 64 × 20 voxels in (x, y, z) order. One annotator manually delineated each nucleus as a uniquely labeled three-dimensional mask, and a second annotator reviewed the complete ROI against the corresponding fluorescence images using orthogonal views when necessary. Annotations were corrected until both annotators agreed on the final nuclear boundaries and instance labels (Tables S2 and S3). The full-stack annotations were used for model development, whereas the 54 verified ROI annotations constituted the test reference for comparing nuclear instance detection across the three segmentation pipelines.

### Evaluation of nuclear instance detection

Nuclear instance detection was evaluated by comparing the segmentation outputs of DUNIS–Ultrack, StarDist–Ultrack, and F-TGMM (F-TGMM parameter settings are shown in Table S4) against the same ground-truth annotations. For all three pipelines, evaluation used the final segmentations exported after tracking. Ground-truth labels, ROI coordinates, voxel spacing, and matching parameters were identical across methods.

For each ROI, the predicted segmentation was extracted from the corresponding full-frame volume using the recorded spatial offset, with an additional 5-μm margin on each side. Nuclear centroids were calculated as the centers of mass of individual labeled connected components in the ground-truth and predicted masks. Voxel coordinates were converted to physical coordinates using the dataset-specific sampling intervals: 0.812 μm along both lateral axes and 2.5 μm along the z axis for nG embryos, or 2.0 μm along the z axis for the remaining datasets. All subsequent matching was performed in micrometers.

Ground-truth and predicted centroids were paired using the Hungarian algorithm to minimize the total three-dimensional Euclidean distance under a one-to-one assignment. Assigned pairs separated by ≤10 μm were counted as true positives (TP). Ground-truth nuclei without a valid match were counted as false negatives (FN). Predicted nuclei without a valid match were counted as false positives (FP) only when their centroids lay within the core annotated ROI. Predictions in the surrounding margin were eligible for matching but did not contribute to the FP count when unmatched, reducing sensitivity to boundary effects at the edges of the annotated region.

Precision, recall, and F1 score were calculated separately for each ROI as TP/(TP + FP), TP/(TP + FN), and 2TP/(2TP + FP + FN), respectively. Performance for each method was summarized by the median of each metric across all 54 ROIs, limiting the influence of individual ROIs with extreme values.

### Manual evaluation of cell tracking

Automated tracking results were imported into Mastodon^154^ and evaluated against the corresponding time-lapse fluorescence images. Nine embryo datasets were included, with three embryos evaluated in each of the early (E6.0-6.5), middle (E7.0-7.5) and late (E8.0-8.5) developmental stages. Selected cell trajectories were followed through consecutive frames, yielding 9,885 manually reviewed temporal linkages (Figure S5D). For each trajectory, the annotator navigated through consecutive time points and compared cell identities and temporal linkages, including parent–daughter relationships at divisions, with the raw images using orthogonal views when necessary. Each reviewed linkage was classified as correct or assigned a predefined tracking-error category.

Tracking errors were classified into four categories adapted from previous work: identity switch (IS), in which a linkage connected different biological cells across consecutive frames; false-negative linkage (FN), in which the correct connection between consecutive detections of the same cell was missing; false-positive division (FP-D), in which a non-dividing cell was incorrectly assigned a daughter branch; and false-negative division (FN-D), in which a true division was not correctly reconstructed^155^. For scoring, missing linkages were manually added in Mastodon and annotated as FN. Linkage accuracy was calculated as the fraction of reviewed linkage annotations classified as correct, with all of the aforementioned error categories included in the denominator.

### Germ-layer segmentation and temporal label assignment

Germ layers were segmented into ectoderm, mesoderm, endoderm and extraembryonic tissue (labels 1–4, respectively; background, 0) using a customized two-channel implementation of nnU-Net v2 (version 2.6.2)^124^. The two input channels comprised the ubiquitous nuclear fluorescence image—EGFP in nG embryos and mCherry in TF-rtTA::ROSA26-nMnG embryos—and distance map derived from the same image. Because the germ layers are approximately organized according to their depth from the outer embryo surface, the distance channel was included to encode this spatial information. Nuclear fluorescence images were first bilinearly downsampled in the xy plane from 1,024 × 1,024 to 512 × 512 pixels, reducing GPU memory usage while allowing the low-resolution network to capture whole-embryo spatial context. The distance channel was then generated from the downsampled nuclear image. Briefly, the image was thresholded and smoothed to obtain an embryo mask, retaining the largest connected component. Following three-dimensional morphological closing, internal holes were filled separately in each xy plane to generate a solid embryo mask, from which the outer embryo surface was extracted. An anisotropic signed Euclidean distance field was calculated relative to this surface, with positive values inside the embryo and negative values outside, and linearly normalized to the range 0–1. The paired nuclear fluorescence and distance channels were subsequently processed using the nnU-Net 3D low-resolution configuration followed by the cascade full-resolution configuration.

The initial training set contained densely sampled annotations from two nG time-lapse datasets spanning E5.5–E7.5 and E6.75–E8.25. The model was subsequently refined through iterative, error-guided fine-tuning, in which time points showing critical segmentation errors were manually corrected and incorporated into the next round of training. In total, 53 manually annotated 3D stacks from the nuclear-EGFP channels of 10 datasets were used for model training and refinement. Three additional nG datasets and all TF-rtTA::ROSA26-nMnG datasets were excluded from both initial training and subsequent fine-tuning for holdout evaluation. Evaluation on TF-rtTA::ROSA26-nMnG datasets additionally assessed the model’s generalization from EGFP-labeled to mCherry-labeled nuclei.

Germ-layer masks were predicted at five-frame intervals; at these anchor frames, each tracked cell was assigned the mask label sampled at its rounded nuclear centroid, after which missing labels were filled bidirectionally through parent–daughter links and within tracks, with intervals containing more than one label transition smoothed according to the temporally nearest anchor label.

### Definition of tissue labels

The primitive streak (PS) was defined as the compact posterior midline domain visible in transverse sections^156^. Cells undergoing delamination were included in this domain, whereas middle-layer cells that had migrated laterally or anteriorly away from it were classified as mesoderm, consistent with the persistence of Brachyury expression during delamination and its subsequent downregulation in the mesodermal wings^157^. Based on this anatomical distinction, nuclei assigned segmentation label 2 were designated as PS only when located within a 30° angular sector centered on the posterior midline in transverse view (±15° from the midline) before E7.5; all other label-2 nuclei were designated as mesoderm. The ±15° boundary was selected empirically to encompass the compact posterior midline domain.

During gastrulation, ectoderm is generated from epiblast progenitors^2^. By E7.5, molecular regionalization into neural and surface ectodermal domains is evident within the epiblast–ectoderm compartment^63^. Accordingly, cells assigned segmentation label 1 were designated as epiblast before E7.5 and as ectoderm from E7.5 onward.

### Definition of average embryo and virtual embryo

We define the average embryo as a spatiotemporal reference template that integrates cell positions, reconstructed lineage relationships, tissue identity from multiple embryos into a shared anatomical and developmental coordinate system.

The virtual embryo extends this template by integrating TF reporter expression from independently imaged embryos, bringing molecular dynamics, lineage trajectories, and morphogenesis into a common four-dimensional framework.

### Overview of the DIGTRACING pipeline

DIGTRACING integrated independently imaged embryos into a common spatiotemporal atlas of cell position, germ-layer state, TF expression and ancestry. Native cell tracks and anatomical annotations established developmental-time correspondences and spatial registration. Registered observations were aggregated into source-balanced representative cells, termed metacells, and reporter measurements were projected to their locations^158^. Native parent–daughter relationships and growth-corrected movement informed a time-dependent population flow^159,160^. Normalized flows defined Markov transitions, from which a separate constrained assignment extracted a representative single-parent lineage forest^159^.

The stages were computed sequentially. Registration established the coordinate system, aggregation determined metacell geometry and source support, and lineage inference used these observations as fixed inputs within each linking pass. Subsequent expression and label refinement used the available forest and was recorded separately. The atlas represented statistical cell states across embryos, with source identities and inference support retained throughout.

### Developmental timing alignment

Embryos were aligned by developmental progression rather than acquisition-frame number^161^. Frame-level descriptors summarized embryonic-body morphology, germ-layer organization, mesodermal-front advance and the extent of the posterior streak-associated domain. Each observed frame was represented by 138 features describing body size and aspect ratios, the proximodistal distribution of mesoderm, its angular expansion and anterior coverage, and the distribution of a posterior mesodermal candidate domain. Body dimensions were calculated from the 2nd–98th percentile coordinate ranges to reduce sensitivity to outlying observations. Relative proximodistal positions were normalized using the observed extent of an epiblast/ectoderm and endoderm reference population. Mesodermal angular organization was summarized within four proximodistal bands, each divided into 24 angular sectors. These descriptors were calculated in the established anatomical orientation before fine nonrigid registration.

Each feature was accompanied by a support score reflecting contributing cell numbers and local reference coverage. Missing or insufficiently supported features remained explicitly unavailable. A sector could be recorded as unoccupied only when its reference coverage and the mesodermal observations elsewhere in the band were sufficient. Early comparisons emphasized body size and shape, with detailed mesodermal descriptors contributing increasingly as their support improved. For early frame pairs with established but limited mesodermal representation, comparison used adequately supported coarse descriptors of body size, shape, mesodermal distribution and the posterior candidate domain.

Source and reference frames were compared to construct a pairwise matching-cost matrix. Size and shape descriptors were compared in logarithmic space, whereas positional and occupancy descriptors were compared on their normalized scales. Feature differences were scaled by predefined group-specific tolerances, bounded and combined according to observation support. Costs were first aggregated within feature groups and then combined using fixed group weights, limiting the influence of groups containing many dimensions. An additional stage-compatibility cost compared the mesodermal fraction and the proximodistal extents of mesoderm and the posterior candidate domain. Anatomical and stage-compatibility costs contributed 75% and 25% of the combined cost, respectively. Candidate pairs required sufficient feature coverage, acceptable matching costs and compatible stage evidence. Confirmed low-mesoderm states were excluded from matching to frames with established mesodermal evidence.

Candidate source–reference matches were assembled into monotone correspondence paths, subject to constraints on relative developmental rate and skipped observations^162^. Admissible frame pairs formed a directed acyclic graph, and dynamic programming selected a path with strictly increasing source and reference times. Path selection first maximized the number of matched observed source frames and then minimized cumulative matching cost among paths with equal coverage.

Reviewed anatomical landmarks anchored the common clock, and developmental time was interpolated between accepted correspondences^163^. A continuous source-to-reference time map was estimated from the selected matches using constrained piecewise-linear regression, with knots spaced every 20 native time units. Matches were weighted according to their anatomical agreement and observation coverage. A Huber loss reduced the influence of discrepant matches, while a weak unit-rate prior and a penalty on changes between adjacent segment slopes limited unnecessary temporal distortion. Segment slopes were constrained to remain between 0.5 and 2.0, ensuring a strictly increasing and invertible time map. Reviewed stage annotations entered as soft point or interval constraints, or as one-sided bounds when only an earlier-than or later-than relationship was supported. Complementary reference intervals were joined through accepted developmental correspondences by adjusting their time origins while preserving their local temporal rates. The assembled reference clock was then held fixed during source alignment; its role as a coordinate reference did not create an additional biological contribution to the average.

Every fitted correspondence was subsequently reassessed at its actual fractional position on the reference timeline. When a mapped time fell between two reference frames, reference stage descriptors were interpolated at that position, and anatomical support and stage compatibility were checked against the bracketing observations. Both brackets had to provide valid evidence and avoid stage contradictions. Model-predicted times and accepted correspondences were stored separately. Predictions failing these checks remained unavailable for downstream registration, and accepted observations were partitioned into contiguous support intervals. Extensions beyond the first or last selected path match were subject to the same checks and were restricted to the available source and reference observation ranges.

### Spatial registration

Source observations were registered at matched developmental times in a coordinate system aligned with the proximal–distal, anteroposterior and left–right axes. Epiblast/ectoderm, mesoderm and endoderm supplied the embryonic-body constraints. Extraembryonic cells were transformed with the embryo but did not determine body scaling, reducing sensitivity to differences in extraembryonic coverage.

A single similarity transform, comprising rotation, translation and isotropic scale, was estimated across representative temporal anchors for each source. Residual shape differences were modeled by a smooth stationary velocity field parameterized with radial basis functions. Integrating this field generated a nonrigid spatial map^164^. Shared control locations and initialization from the preceding accepted field promoted temporal continuity; initialization was reset across unsupported temporal segments.

The registration objective combined bidirectional geometric agreement and germ-layer domain consistency with penalties on displacement, local distortion, field roughness and Jacobian irregularity. Temporal changes in the field and native lineage motion constrained frame-to-frame variation. Held-out geometric error, compartment intrusion and deformation diagnostics were used to assess the fits. Accepted transformations preserved source cell identifiers and associated measurements. Registered coordinates represented common anatomical positions; physical cell movement was estimated from native tracks because changes in registration also contribute to apparent displacement in the atlas^165,166^.

### Metacell generation, TF expression mapping, and germ layer assignment

#### Geometry and germ layer state

At each aligned time, registered observations were aggregated into metacells using source-balanced weights. Each embryo received an equal initial contribution, adjusted for source-relative quality, local coverage and proximity to the boundary of its supported temporal window. This limited domination by embryos with denser sampling. Local cell spacing defined the scale of neighborhoods, and the target metacell count was derived from source-balanced observation mass.

A real cell could contribute to several nearby metacells through soft membership. If W denotes the membership of cell a from source s in metacell i at time t, its defining constraints were

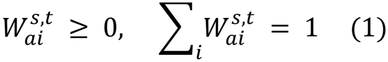

Membership costs combined spatial proximity, germ-layer compatibility, local capacity and available velocity evidence. The lowest-cost neighbors were retained, negligible contributions were removed, and the remaining weights were normalized. Spatially distributed seeds initialized the centers; predictions from native track continuations could supply additional seed positions without prescribing parent links. Alternating membership and centroid updates refined the geometry, with center displacements bounded relative to local spacing and clearance to neighboring centers.

Germ-layer probabilities were aggregated using a second set of weights normalized over the contributors to each metacell. If g(a,c) is the supplied or softened probability that real cell a belongs to compartment *c* and *β(a,i)* is its source-balanced geometry weight, the initial metacell distribution was

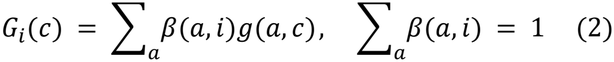

The largest component determined the initial coarse label; unresolved ties remained unknown. Softened input labels allowed uncertainty at compartment boundaries. W distributed one real observation among metacells and was used for lineage-event mapping, whereas β combined observations within a metacell. Cell mass, compartment probabilities and source support were retained separately from the hard label.

Labels were subsequently reviewed on the available lineage forest using spatial depth, neighboring states and temporal continuity. Lineage filtering followed unique ancestors and stopped forward averaging at divisions. Multiscale review penalized unsupported returns between compartments while allowing differentiation near the posterior primitive streak (PS). Mesendoderm (ME) was represented as an operational intermediate state; internal state and spatial PS designation were retained separately. Tree-based state assignment combined evidence from all daughters at shared ancestors. Direct annotation anchors and uncertain or conflicting assignments remained identifiable.

Tissue annotations were transferred from spatially matched labeled observations through source memberships, retaining unassigned mass. Distributions propagated backward by combining daughter contributions and forward through the selected parent. Conditional normalization resolved nodes with known tissue support; nodes without connected anchors used compartment-compatible spatiotemporal donors. Shared tissue and germ-layer categories were reconciled while preserving protected annotation anchors. These propagated tissue labels described association with later tissue outputs, rather than direct observation of mature tissue identity at every earlier stage.

#### TF expression mapping

Reporter intensity was measured from TF images after the channel-alignment procedure. Nuclear instance masks excluded occupied voxels from background estimation. Eligible inter-nuclear and near-surface voxels supplied local lower-percentile estimates, which were spatially smoothed and blended with a scalar baseline according to sampling support. Spatial holdout error selected the background scale. Sources with an established scalar or upstream background treatment retained that treatment. Invalid transformed borders and padding were excluded from quantification.

Background subtraction produced signed floating-point images. For a cell with nuclear mask M, valid image region V and background field B, intensity p was defined by averaging the signed signal before clipping the cell mean at zero:

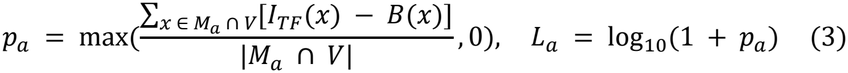

Measured anchors were reviewed using image quality, germ-layer expression summaries, cell counts and continuity between neighboring acquisitions. Sparse high-expression cells were assessed along their native trajectories rather than rejected solely as population outliers. Retained measurements supplied hard anchors for source-lineage reconstruction. Two-sided temporal interpolation, one-sided support and local spatial or movement evidence provided priors for gaps; a tree-harmonic calculation weighted by tracking reliability and elapsed time enforced continuity. Direct measurement, interpolation and extrapolation were recorded separately.

Baseline brightness calibration used a positive scalar gain for each source, estimated from overlapping developmental stages and shared spatial support. This placed sources measuring the same TF on a comparable relative scale. Source-specific predictions were then formed from nearby registered donors, using compact distance weights combined with geometry quality and expression-reconstruction support. Donors were normally drawn from compatible germ-layer pools; fallback estimates were flagged and downweighted. Predictions were interpolated between source times and combined using smooth, stage-dependent source weights shared by all targets at an average frame, avoiding cell-by-cell changes in source dominance caused only by local support fluctuations.

The projected expression field was refined in logarithmic space using same-compartment spatial neighborhoods and existing lineage connections. Data fidelity increased with observation support, allowing continuity constraints to contribute more strongly in uncertain regions. Supported source expression domains could be retained as fixed constraints during field refinement, with missing regions inferred from bounded spatiotemporal neighborhoods. Final outputs retained intensity, logarithmic intensity and measurement provenance. The resulting TF profile integrated different reporter embryos and did not imply simultaneous measurement of all factors in one physical cell.

### Markov probability flow calculation

Native parent–daughter observations were mapped through source memberships to estimate transitions between successive metacell populations^159,160,167^. For each supported source interval, ancestors were followed to their recorded descendants. Resolved living descendants and confirmed deaths contributed to the empirical estimate; incomplete or censored outcomes were distinguished from death. The resulting kernel B described expected descendant counts by destination, so its row sums could reflect continuation, division or loss. Estimates were formed within each source and then combined with source balance and resolved-risk weights. Repeated use of one native interval did not constitute independent growth observations.

Movement priors were calculated from native displacements. Germ-layer-centered coordinates were used to fit a common robust affine deformation, from which the anisotropic component corresponding to net positive volume expansion was removed. Contraction and volume-preserving deformation were retained. Corrected displacements were transported through the local differential of the registration map at the same native time. Their difference from raw registered displacements supplied a reference component for locating next-frame candidates without counting changing atlas geometry as cell migration.

Local motion was further expressed relative to a supported reference layer within each embryo and combined with the corresponding cross-embryo reference motion. This retained relative movement between layers while reducing the influence of whole-embryo expansion. Nearby targets around the predicted position formed a local movement kernel, with weak germ-state and TF-continuity terms. The empirical descendant kernel and movement prior were mixed according to the reliability of resolved native outcomes. Existing mesoderm/PS candidates moving anteriorly received a finite reward. Direct epiblast/ectoderm-to-PS/mesoderm transitions received a position-dependent penalty that increased sharply outside the posterior PS sector, while mesoderm migration across the AP boundary remained admissible.

Multiplying the combined kernel by source metacell mass produced a nonnegative mass prior. Generalized Kullback–Leibler scaling reconciled this prior with the next-frame population^134^. The fitted flow F was constrained to reproduce each target’s incoming mass after including unresolved-origin mass u; departures from source outgoing-mass priors were penalized softly. Unresolved origin had a small prior where native lineage support existed and a larger prior where it was absent. Numerical acceptance required convergence and agreement with target masses. This conditional population closure accounted for differences in aggregate support without interpreting them automatically as biological births or deaths.

Normalized flows defined a time-inhomogeneous Markov model^133^. For parent-state i, target-state j and target mass m, the forward descendant and backward origin kernels were

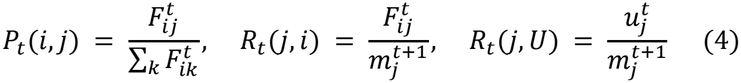

Forward normalization applied to positive outgoing rows. Known-parent and unresolved-origin probabilities summed to one for each target. Repeated backward transitions propagated ancestry over multiple intervals while preserving unresolved mass. F retained mass information and B retained descendant counts; neither was itself a normalized transition matrix. Markov dependence was conditional on the frozen observations and model state, with lineage-history information incorporated through augmented states during subsequent inference.

### Extraction of representative single-parent lineages

The probability model allowed multiple possible ancestors. A separate assignment selected a representative forest for visualization and parent-identifier export. Candidate parents were drawn from supported empirical lineage edges, positive flow edges and existing parent links. New edges required native or flow support and admissible growth-corrected displacement. Existing roots were retained, and protected annotations and downstream lineage requirements constrained admissibility.

Candidate scores combined normalized empirical and flow support, TF continuity, germ-layer compatibility and a finite prior favoring retention of an existing parent. Directed transition penalties discouraged implausible compartment changes without treating every differentiation event as an error. An augmented state recorded relevant ancestral history, including previous Endoderm identity and whether a mesoderm/PS path had passed through ME. This allowed history-dependent rules to be evaluated during sequential linking and prevented a local parent change from invalidating retained descendant states. TF evidence was fixed during each linking pass, and missing or weak expression support received reduced influence.

For a combined candidate log score ℓ and admissible parent set C, the target-conditioned parent kernel was defined as

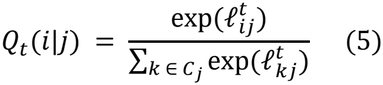

For each adjacent frame pair, sparse bipartite matching minimized the sum of negative log Q subject to one selected parent per non-root target and at most two children per parent. Two assignment slots represented each parent’s capacity. Competition for these slots could make a target select a parent other than its individually highest-scoring candidate. Lineage-history states were replayed as frames were processed. This was framewise constrained assignment, rather than a joint optimization of all times, expression fields and labels; Q represented candidate weights before capacity selection.

The selected graph was divided into maximal nonbranching track segments, with daughter segments beginning at divisions and linked to their parent segment. Validation checked temporal order, absence of cycles, parent and child capacities, root preservation and track-identifier consistency. Candidate probabilities, ambiguity, unresolved mass and source support remained associated with the full model because the single-parent forest compressed alternative ancestries. Later attribute refinement was distinguished from edge reconstruction, so stored edge scores remained linked to the observations used to calculate them. Representative branches described statistical atlas correspondences and were not counted as independently observed mitoses.

### Mapping spatial transcriptomic data onto a virtual mouse embryo

#### Spatial transcriptomic datasets

We mapped three spatial transcriptomic (ST) datasets onto the E6.75 virtual embryo reference derived from light-sheet imaging. First, we used single-cell resolved 3D transcriptomic reconstructions at E6.75 from the published ST-MAGIC atlas, which integrates single-cell transcriptomic profiles with Geo-seq-derived spatial coordinates^13^. The original Geo-seq approach and previously published gastrulation-stage spatial atlases provided the underlying spatial framework^63,82,83,168^. Second, the cycleHCR dataset comprised 8,788 cells with germ-layer annotations and measurements of five transcription-factor transcripts (T, Eomes, Foxa2, Otx2, and Sox17)^136^. Third, we analyzed an E6.75 MERFISH subset containing 2,851 cells to evaluate Sox2 expression^172^. The dataset was obtained from the publicly released Virtual Embryo Challenge E6.75 (TS9) MERFISH dataset, which contains 7,093 cells in the full release. The ST-MAGIC dataset did not include extraembryonic cells, whereas extraembryonic cells in the cycleHCR and MERFISH datasets were retained as a separate annotation class.

For cycleHCR and MERFISH, ST cells were resampled by germ-layer strata to match the 4,246-cell imaging reference at t = 184. Cells with outlying coordinates were then removed within each germ-layer group. Each reported mapping run therefore used 4,202 ST cells and 4,246 imaging-reference cells.

The E6.75 ST-MAGIC input was resampled from 1,475 cells to 2,731 embryonic cells to match the retained imaging-reference cells. Because the Geo-seq-derived dataset lacked extraembryonic cells, ExE cells were excluded from its imaging reference, leaving fewer reference cells than for cycleHCR and MERFISH.

All resampling used germ-layer-specific quotas, with sampling without replacement for downsampling and with replacement for upsampling. Resampled cell counts therefore do not necessarily correspond to the same number of unique original cells.

#### Virtual embryo reference

The imaging reference consisted of a time-resolved virtual mouse embryo spanning 450 frames. Each record included a 3D cell position, a smoothed germ-layer annotation, and quantified transcription-factor protein intensities. The E6.75 reference frame at t = 184 was used for mapping all three ST datasets. Background-subtracted, log-transformed fluorescence measurements were used for visualization.

#### Coarse spatial registration

Each ST point cloud was first brought into a common anatomical orientation relative to its stage-matched imaging reference. Initial orientation was determined from annotated germ-layer centroids, followed by germ-layer-aware Procrustes alignment with explicit resolution of axis-sign ambiguities^169^. Residual rotation about the embryo’s longitudinal axis was corrected using the primitive-streak/mesoderm centroid. For the Geo-seq-derived reconstructions, anisotropic section-based geometry required an additional sequence of axis-aligned pose search, axis-specific scaling, a 45° rotation about the longitudinal axis, and trimmed iterative closest-point (ICP) refinement^170,171^. The conversion of aligned ST coordinates to micrometers was calibrated using the median ratio of the corresponding bounding-box extents between the reference and ST point clouds.

### Unbalanced optimal transport

Fine-scale cell correspondence was estimated using entropically regularized unbalanced optimal transport (UOT), which relaxes the mass-conservation constraints to accommodate differences between the ST data and the virtual embryo reference. The transport problem was solved using Sinkhorn-type algorithms as implemented in Python Optimal Transport (POT)^133–135^. Let *X = {x_i_}^N^_i=1_ ∈ R^N×3^* denote the registered ST cell coordinates and *Y = {y_j_}^M^_j=1_ ∈ R^M×3^* denote the imaging-reference coordinates. The transport plan *P ∈ R^N×M^_≥0_* assigns nonnegative transport mass *P_ij_* from ST cell *i* to imaging metacell *j*. The pairwise transport cost was defined as

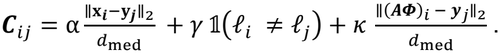

Here, the three terms quantify spatial discrepancy, tissue-label mismatch, and neighborhood consistency, respectively, with their relative contributions controlled by the parameters α, *γ*, and *κ*. Spatial discrepancy was normalized by *d*_med_, defined as the median of all nonzero pairwise Euclidean distances between the registered ST and imaging-reference point clouds:

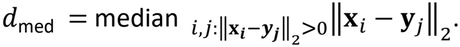

The same normalization factor was also applied to the neighborhood-consistency term, making both the spatial-discrepancy and neighborhood-consistency terms dimensionless. ℓ*_i_* and ℓ*_j_* are the germ-layer labels, and 1(⋅) is an indicator function that equals 1 when the two cells belong to different germ layers and 0 otherwise. For the neighborhood-consistency term, ***A*** ∈ ℝ*^N^*^×*N*^ is the row-normalized k-nearest-neighbor adjacency matrix of the ST cells, and ***Φ*** ∈ ℝ*^N^*^×3^ contains the current as-rigid-as-possible (ARAP)-smoothed ST cell positions. Thus, (***AΦ***)*_i_* denotes the mean of the smoothed positions in the neighborhood of ST cell *i*.

Given the cost matrix ***C***, the optimal transport plan ***P***^∗^ was obtained by solving an entropy-regularized unbalanced optimal transport (UOT) problem with relaxed source and target marginals:

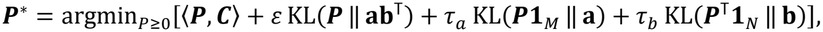

Here, *〈P,C〉 = ∑_i,j_P_ij_C_ij_* and *a(a_i_ = 1/N)* and *b(b_j_ = 1/M)* denote the source and target cell-mass vectors, respectively; *ε* controls entropy regularization, while *τ_a_* and *τ_b_* control the relaxation of the source and target marginal constraints, respectively. We used *ε* = 0.02 for all datasets, with *τ_a_* = *τ_b_* = 10. KL denotes the generalized Kullback–Leibler divergence, defined as KL(u‖v) = ∑_k_[u_k_log(u_k_/v_k_) − u_k_ + v_k_], where the sum is taken over all entries.

For cycleHCR and MERFISH, the neighborhood-consistency term was enabled (*κ* = 1) and jointly updated with the transport solution over two outer alternating iterations. Neighbor-averaged ARAP-smoothed coordinates provided the target positions for this penalty. For Geo-seq-derived data, whose reconstructed geometries were less suited to local-neighborhood constraints, the term was disabled (*κ* = 0). Geo-seq preprocessing excluded extraembryonic reference cells, removed coordinate outliers from both point clouds, and resampled the ST data to the retained reference-cell count using germ-layer quotas. The remaining solver settings were shared across modalities; random downsampling, where used, employed fixed seeds.

### Transfer of spatial transcriptomics to imaging metacells

The expression of gene *g* at imaging metacell *j* was obtained as a mass-normalized, transport-weighted average of the raw ST counts:

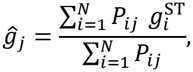

where *g^ST^_i_* is the measured RNA count in donor cell *i*; the expression estimate is defined for imaging metacells receiving nonzero transport mass.

#### Regional comparison of spatial transcriptomics and virtual embryo

To evaluate protein–RNA expression similarity across anatomically distinct directions, the embryo was partitioned into four rotated sectors (anterior, posterior, right, and left), each further subdivided into 16 equally spaced bands along the aligned dorsoventral (DV) axis. The number of DV bands was chosen to balance spatial resolution with sufficient cell counts per region for reliable regional expression averaging.

The intersections of the four anatomical sectors and 16 DV bands defined 64 candidate spatial regions. Extraembryonic cells were excluded from the regional similarity analysis because their substantial cellular and expression heterogeneity could confound the assessment of spatial protein–RNA expression similarity within the embryo proper. A region was considered valid only if it contained at least three embryonic cells. Under this partitioning scheme, 2,731 embryonic imaging-reference cells were distributed across 63 valid regions. These regions contained a median of 48 cells (range, 4–68), with regions containing fewer cells occurring primarily at the terminal ends of the DV axis.

For each TF, protein expression was quantified from the fluorescence intensity measured in individual imaging-derived cells. Each cell’s fluorescence intensity was transformed using *log*₁₀(1 + *x*), where x denotes the measured intensity. The arithmetic mean of these transformed values was then calculated across all cells within each valid region to obtain the regional protein expression value. Mapped RNA expression was processed separately. For each cell, non-positive RNA expression values were assigned zero, whereas positive values were transformed using *log*₁₀(1 + *x*). The transformed RNA values were then averaged across the same cells within each valid region to obtain the regional RNA expression value. RNA expression data were obtained from MERFISH for Sox2 and from cycleHCR for T, Eomes, Foxa2, Otx2, and Sox17.

For each TF, the regional protein and RNA expression values were independently normalized to the range [0, 1] using min–max normalization across valid regions. Protein–RNA agreement was quantified as the percentage of regions in which the ratio of min–max-normalized RNA to protein expression fell between 0.5 and 2, inclusive.

### Lineage tree reconstruction and fate analysis

#### Lineage tree reconstruction and root selection

All analyses used the exported parent-daughter graph of virtual embryo, spanning template frames t0-t449. Each recorded parent link connected cells in consecutive template frames; no missing or alternative links were added. Developmental stages were assigned by piecewise-linear interpolation through t0/E5.5, t80/E6.25, t306/E7.5 and t449/E8.5. This mapping provided a developmental display coordinate.

Epiblast roots were the 443 cells annotated as Epiblast at t0/E5.5. Primitive-streak (PS) roots were identified across the full observation period: a PS-labelled cell initiated a new root only if none of its recorded ancestors had been labelled PS. Its root assignment was then inherited by all reachable descendants, regardless of subsequent annotation changes.

For each root r, the subtree *T*(*r*) included the root and all cells reachable through recorded parent-to-daughter links. Subtree size was measured as the number of observed terminal leaves:

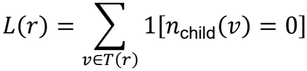

Here, *n*_child_(*v*) is the number of recorded children of cell v in the complete graph. Each leaf was counted once, including leaves ending before t449. A root without a recorded child counted as one leaf, whereas a mother cell with recorded daughters did not. Thus, *L*(*r*) counted observed terminal leaves across the full observation period, rather than cumulative cell-time records, descendants present at E8.5 or peak simultaneous descendant number. All germ-layer and tissue labels, including ExE, were included.

Let R be the set of eligible Epiblast or PS roots. The primary display retained roots with more than two observed terminal leaves:

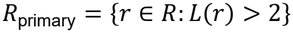

This retained 289 Epiblast roots with 33,332 observed terminal leaves and 168 PS roots with 8,067 leaves. Sensitivity displays used inclusive thresholds:

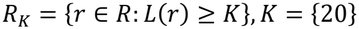

The sensitivity thresholds retained 198 Epiblast roots and 101 PS roots, respectively. Each retained root contributed its complete observed subtree, including early-ending branches. No continuation to t449, minimum observation duration or branch-continuation criterion was required. Subtrees were ordered by decreasing leaf count. Unary chains were compressed only for display, preserving branch points, germ-layer changes and all leaves. Outer rings showed root identity and each leaf’s last recorded germ-layer and tissue labels; early-ending leaves were not assigned an unobserved E8.5 fate. These root filters applied only to lineage-tree displays, not to fate-score calculation or tracking-founder selection.

#### Calculation of cell and population fate commitment scores

Fate commitment scores quantified the composition of recorded E8.5 descendants using the same parent graph. Endpoints were the 18,343 cells present at t449/E8.5. Only cells present at this frame contributed endpoints; observed leaves ending earlier were not substituted. Target cohorts were defined by their E8.5 annotations.

For cell i, let *D*_449_(*i*) denote its set of distinct reachable E8.5 descendants, including the cell itself at t449, and let *U_k_* denote the target cohort. The total and target-specific descendant counts were:

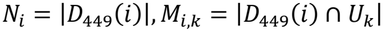

Counts were propagated backward by summing over recorded children. Each terminal cell contributed one endpoint, so daughter branches with more E8.5 descendants contributed proportionally more counts. The denominator *N_i_* included all reachable E8.5 descendants. Overlapping germ-layer and tissue targets were analyzed separately; a terminal cell was counted only once in each cell’s denominator.

The cell-level fate commitment score was the fraction of those descendants assigned to the target cohort:

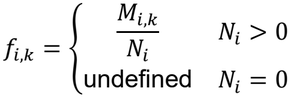

Cells without recoverable E8.5 descendants were assigned missing scores, not zero. For example, a score of 0.9 indicated that 90% of a cell’s recorded E8.5 descendants belonged to the target cohort. At t449, target cells had a score of one by definition.

For the population-level curve, *A_k_*(*t*) comprised the distinct cells at frame t with at least one target descendant. The population score was the mean of their cell-level scores weighted by target-descendant number:

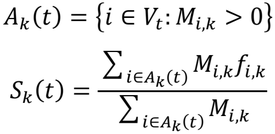

Here, *V_t_* denotes all reconstructed cells at frame t. This weighting gave each target endpoint with an observable ancestor at that frame equal weight through its ancestor’s score. Shared ancestors were represented once, with their target-descendant counts supplying the weights. The population score was therefore a target-descendant-weighted mean, not an unweighted mean or median of ancestor scores. It remained missing when no target endpoints could be traced to that frame.

Population fate bias and restriction were operationally defined as the first of three consecutive unsmoothed template frames with scores at or above 0.5 and 0.8, respectively. For threshold *θ*, the event frame was:

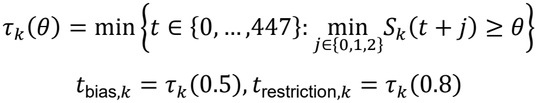

All three scores had to be finite, and the event was assigned to the first frame of the qualifying triplet. A criterion already met at t0 was left-censored at E5.5; a criterion without a qualifying triplet was recorded as unobserved within the interval. Scores were not required to remain above the threshold thereafter. These landmarks describe retrospective restriction of observed terminal output, rather than experimentally demonstrated irreversible commitment.

#### Identification of high-scoring ectoderm and notochord founders

The E8.5 ectoderm and notochord cohorts were traced backward through the recorded parent graph. Ectoderm comprised 5,705 cells with an Ectoderm germ-layer annotation, and Notochord comprised 378 cells with a Notochord tissue annotation. At each sampled stage, each distinct cell with at least one target descendant was considered once, irrespective of its current germ-layer identity. Detailed information of all E5.5 notochord ancestor cells can be seen in Table S5.

High-scoring founders were identified using the cell-level fate commitment score. For target k at frame t, the selected set was:

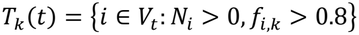

The strictly greater-than threshold was implemented using exact integer comparisons:

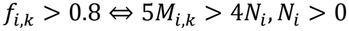

Cells with scores exactly equal to 0.8 were excluded. Selection was performed independently at each stage, so selected cells at different stages could lie along the same ancestral path. A defined score was sufficient: there was no additional minimum descendant-count requirement, and a cell with one target endpoint and no non-target endpoint could qualify. High-scoring founders were thus distinct from the Epiblast and PS roots used to construct lineage trees.

Ectoderm and notochord snapshots covered E5.5-E8.5 at half-day intervals. ExE descendants remained in the score denominator. The high-scoring cells were shown in yellow or colored by their current germ-layer annotation, without target-cell downsampling. Spatially subsampled gray cells provided anatomical context.

The notochord-PS overlap view covered E5.5-E7.0 at quarter-day intervals and included every current PS cell. Yellow marked high-scoring notochord founders outside the PS, magenta marked PS cells outside the notochord founder set, and cyan marked their intersection. The union was rendered once per cell. Notochord and PS counts were reported separately, with intersecting cells contributing to both counts.

High-scoring founders were defined retrospectively from recorded terminal output and were not treated as prospectively validated or irreversibly committed progenitors. All analyses were conditional on the selected graph, annotations and observation coverage in one reconstructed virtual embryo.

## ADDITIONAL RESOURCES

Our virtual embryo can be interactively explored at https://super-chainsaw-7z4q847.pages.github.io/

