## Supplemental information for "Continuous live imaging reconstructs a virtual mouse embryo with transcription factor programs and lineage trajectories"

### Contents



**Supplemental figures**

Figure S1. Validation of the *ex vivo* culture system supporting normal mouse embryo development from pre-streak to early organogenesis, related to Figure 1

Figure S2. Genetic strategies for generating transcription factor fluorescent reporter and dual-color reporter mice, related to Figure 1

Figure S3. Characterization of TF reporter mice, related to Figure 1

Figure S4. Single-color and dual-color image preprocessing pipelines, related to Figure 1

Figure S5. Quantitative analysis of nuclear segmentation and tracking, related to Figure 1

Figure S6. Ground-truth annotation workflow for full-stack and region-level cell segmentation in mouse embryos, related to Figure 1

Figure S7. Germ-layer segmentation, temporal label assignment and holdout evaluation, related to Figure 2

Figure S8. Sensitivity and 12-h follow-up analyses of germ layer-specific migration and PS-to-mesoderm spatial correspondence, related to Figure 2

Figure S9. Integration with Geo-seq spatial transcriptomics validating spatiotemporal gene-expression patterns in the virtual embryos, related to Figure 3

Figure S10. Characterization of PS-derivative TF states, spatial allocation and lineage structure, related to Figure 4 and 5

**Supplemental videos**

Video S1. Transcription factor expression dynamics in individual mouse embryos, related to Figure 1

Video S2. 4D digital reconstruction of cell lineages during early mouse development, related to Figure 2

Video S3. Cell lineage trajectories and tissue organization in the virtual mouse embryo, related to Figure 3

Video S4. Spatiotemporal transcription factor expression in the virtual mouse embryo, related to Figure 4

Video S5. Transcription factor expression dynamics across germ layers in primitive streak derivatives, related to Figure 4

Video S6. Retrospective tracing of the ectoderm lineage in the virtual mouse embryo, related to Figure 5

Video S7. Bidirectional tracing of the notochord lineage in the virtual mouse embryo, related to Figure 5

**Supplemental tables**

Table S1. Summary of image datasets

Table S2. Summary of datasets and annotation protocols used in this study

Table S3. Detailed information of the ground-truth cell segmentation for the test dataset

Table S4. F-TGMM parameter settings: ours vs Dominguez et al

Table S5. Notochord ancestor contribution table

**References**

Supplemental references

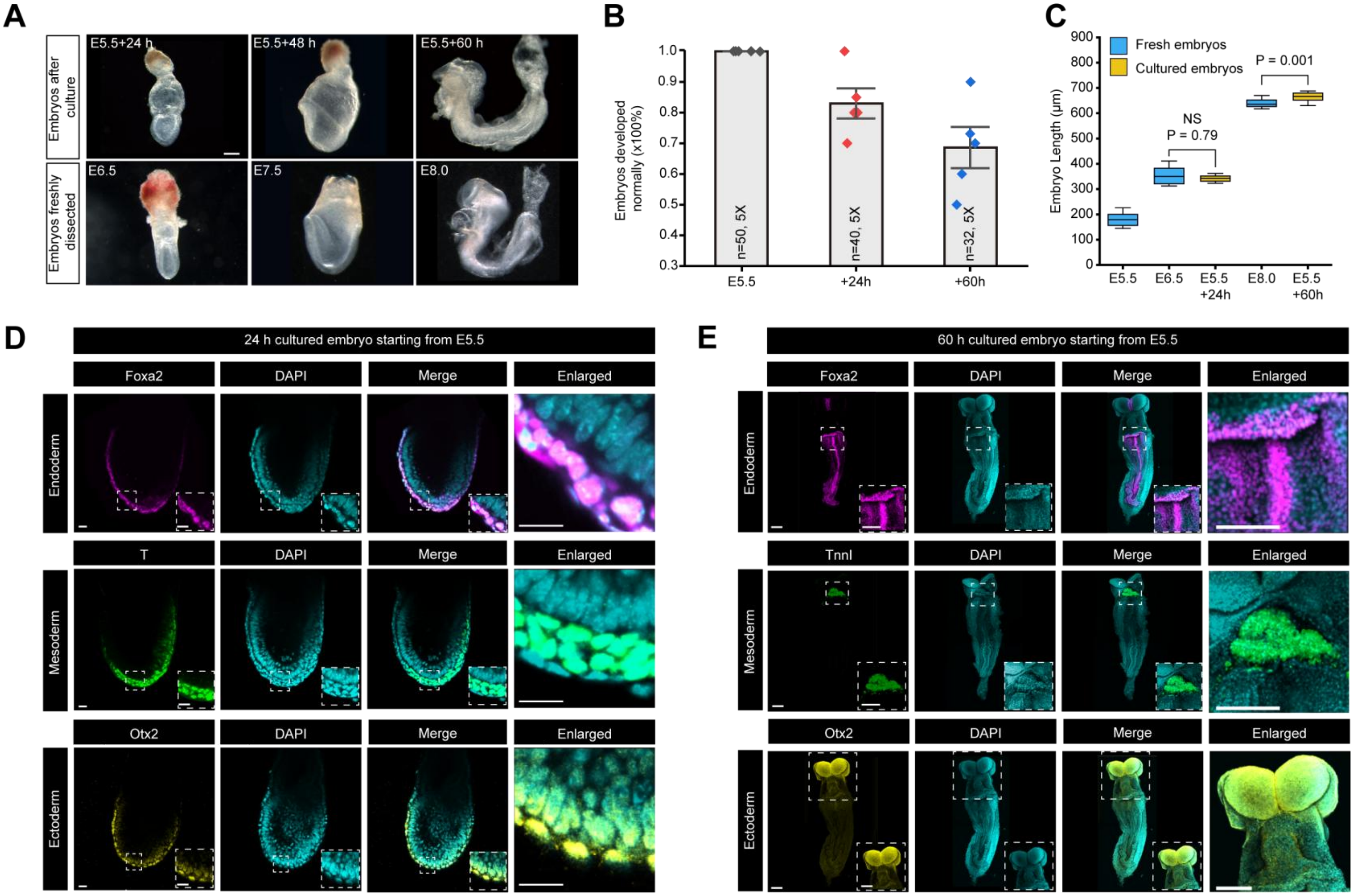


**Figure S1. Validation of the *ex vivo* culture system supporting normal mouse embryo development from pre-streak to early organogenesis, related to Figure 1**

**(A)** Representative bright-field images of mouse embryos cultured *ex vivo* from E5.5 for 24, 48, or 60 h, alongside freshly dissected embryos at E6.5, E7.5, and E8.0. Cultured embryos underwent progressive morphological development comparable to embryos collected at corresponding developmental stages. Scale bars, 100 μm.

**(B)** Quantification of the proportion of embryos exhibiting normal development at the indicated culture stages. Bars represent the mean ± SEM across five independent experiments, and individual symbols indicate independent experimental replicates. The total number of embryos analyzed is indicated in each bar.

**(C)** Morphometric comparison between freshly dissected and *ex vivo* cultured embryos . Box-and-whisker plots show embryo length at the indicated stages. Blue, freshly dissected embryos; yellow, cultured embryos. Statistical analyses were performed using T-test. NS, not significant.

**(D)** Immunofluorescence analysis of germ-layer markers in embryos cultured *ex vivo* from E5.5 for 24 h. Foxa2, T, and Otx2 mark endoderm, mesoderm, and ectoderm, respectively. DAPI labels nuclei. Enlarged views correspond to the boxed regions. Scale bars, 50 μm.

**(E)** Immunofluorescence analysis of germ-layer markers in embryos cultured *ex vivo* from E5.5 for 60 h. Foxa2, TnnI, and Otx2 mark endoderm, heart region, and ectoderm, respectively. DAPI labels nuclei. Enlarged views correspond to the boxed regions. Scale bars, 50 μm.

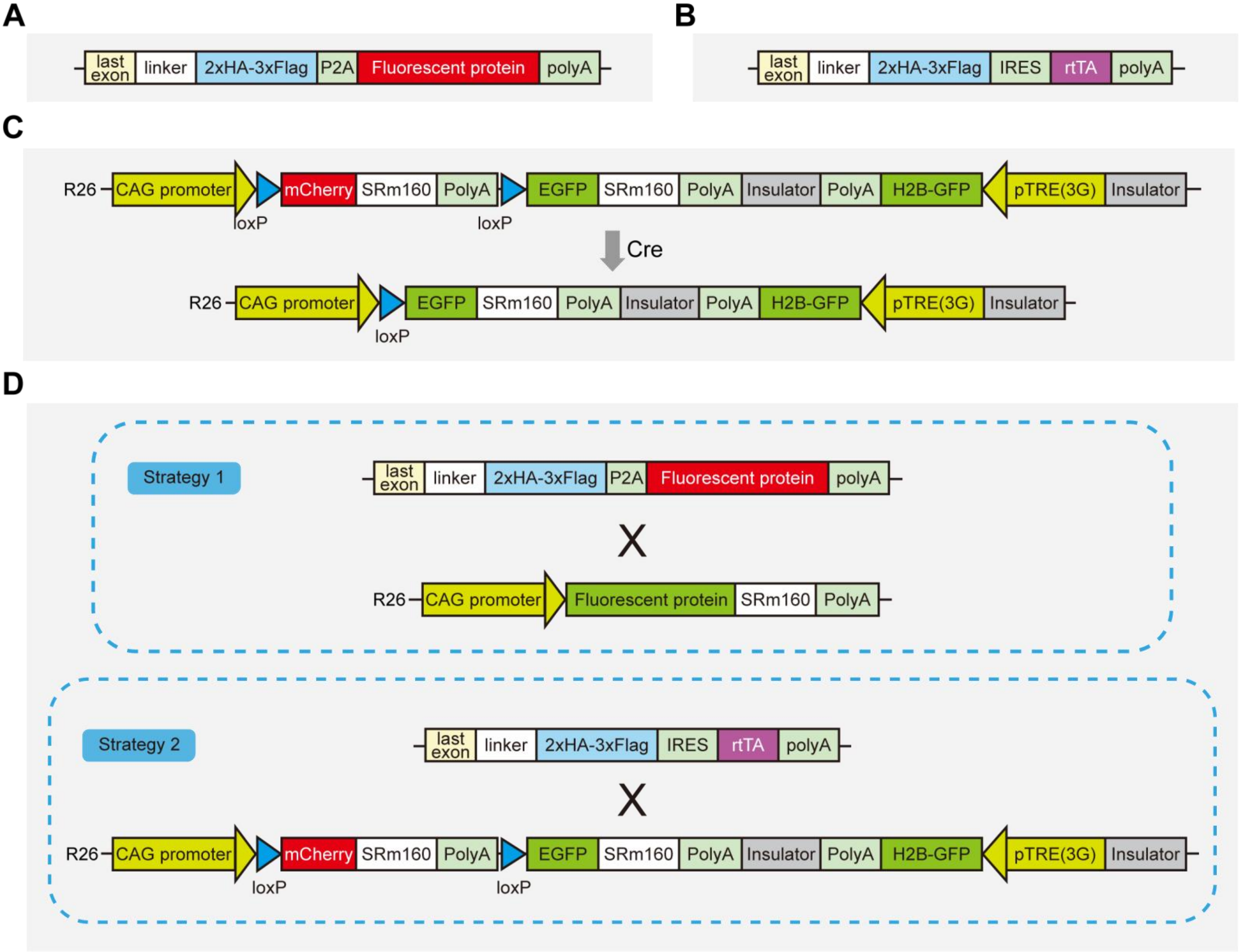


**Figure S2. Genetic strategies for generating transcription factor fluorescent reporter and dual-color reporter mice, related to Figure 1**

**(A)** Schematic of transcription factor reporter knock-in alleles. A 2xHA-3xFlag-P2A-fluorescent protein cassette was introduced at the endogenous transcription factor loci, enabling co-expression of the endogenous transcription factor and a fluorescent reporter. Representative reporter alleles include Sox17-mCherry, Otx2-mKate2, and Foxa2-EGFP.

**(B)** Schematic of transcription factor-specific rtTA knock-in alleles. A 2xHA-3xFlag-IRES-rtTA cassette was introduced downstream of the endogenous Eomes, Otx2, T, or Sox2 loci. In cells expressing the corresponding transcription factor, rtTA activates the doxycycline-responsive pTRE(3G) promoter.

**(C)** Schematic of the conditional and doxycycline-inducible dual-color reporter system. Before Cre-mediated recombination, the CAG promoter drives mCherry expression. Cre-mediated excision of the mCherry cassette enables EGFP expression from the CAG promoter. In cells expressing the transcription factor-specific rtTA driver, doxycycline induces H2B-GFP expression from the pTRE(3G) promoter, thereby providing an inducible nuclear label.

**(D)** Schematic of two strategies for generating dual-color lineage-labeling embryos. In strategy 1, transcription factor fluorescent reporter mice were crossed with mice carrying the constitutive fluorescent protein reporter allele to generate offspring combining transcription factor reporting with all embryonic cell labeling. In strategy 2, transcription factor-specific rtTA mice were crossed with mice carrying the dual-color inducible reporter allele. Following doxycycline treatment, transcription factor-expressing cells were labeled with H2B-GFP, while mCherry marked all embryonic cell population. These strategies enable simultaneous visualization of transcription factor expression and all embryonic cell populations.

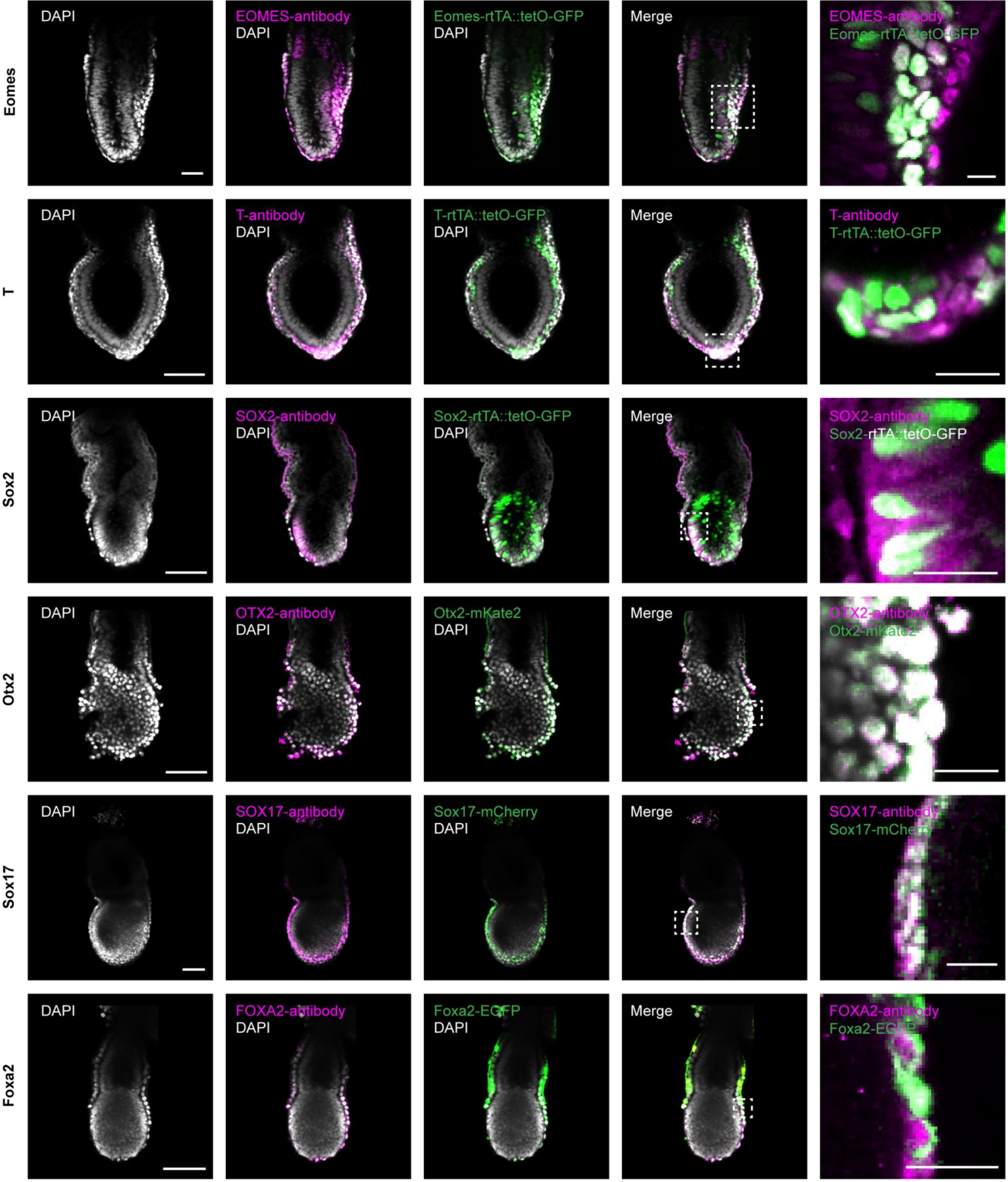


**Figure S3. Characterization of TF reporter mice, related to Figure 1**

Representative fluorescence images comparing TF reporter expression with immunostaining for the corresponding endogenous TFs in mouse embryos. Rows show Eomes-rtTA:tetO-GFP, T-rtTA:tetO-GFP, Sox2-rtTA:tetO-GFP, Otx2-mKate2, Sox17-mCherry, and Foxa2-EGFP reporter embryos, respectively. Endogenous EOMES, T (BRACHYURY), SOX2, OTX2, SOX17, and FOXA2 proteins were detected using the corresponding antibodies (magenta). Reporter fluorescence is displayed in green pseudocolor across all lines, including the mKate2 and mCherry reporters. Nuclei were counterstained with DAPI (gray). Columns show DAPI, endogenous protein, reporter fluorescence, merged images, and magnified views of the dashed-box regions in the merged images. Magnified views illustrate the spatial correspondence between reporter fluorescence and endogenous TF protein staining. Scale bars, 100 µm in overview images and 25 µm in magnified views.

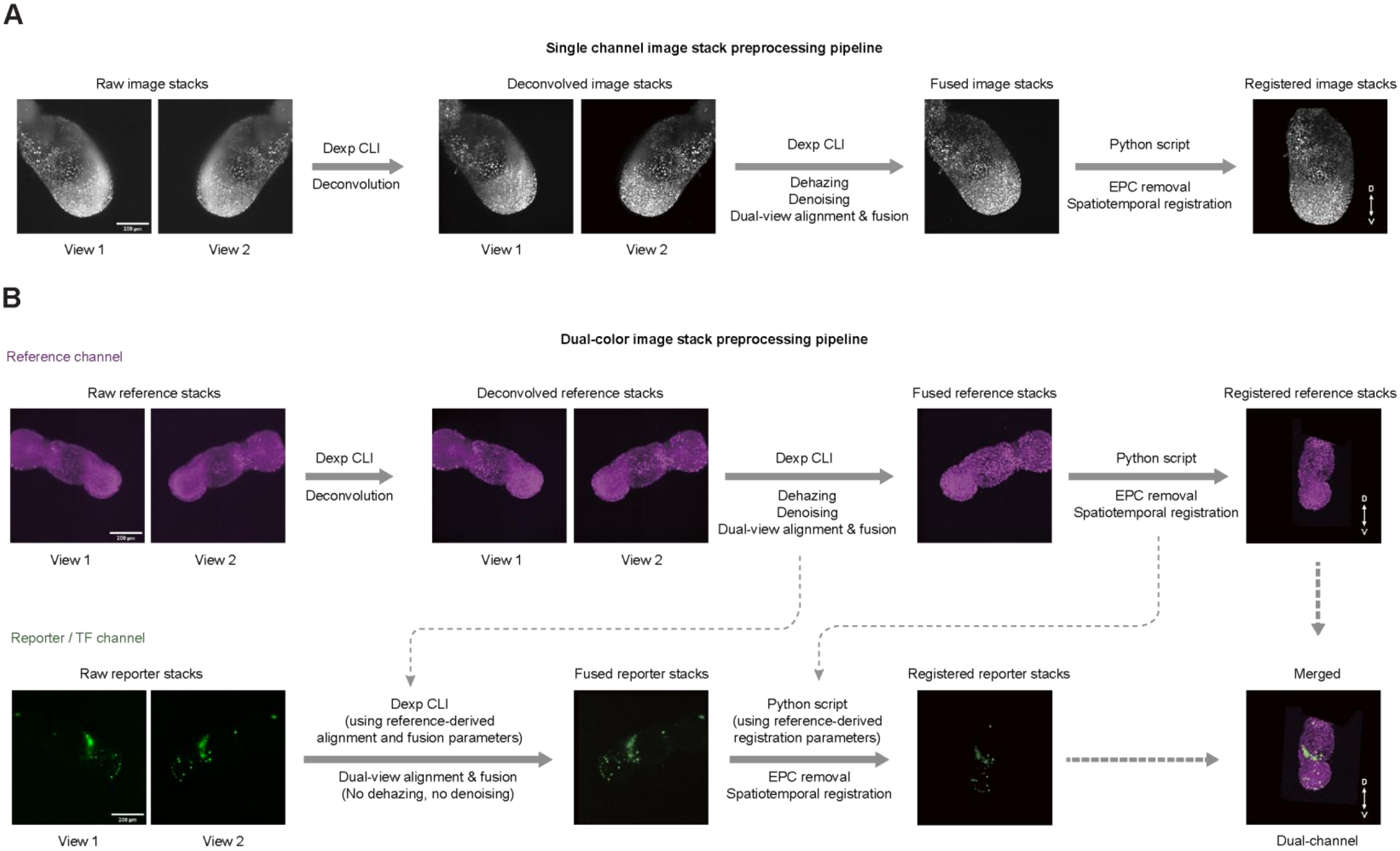


**Figure S4. Single-color and dual-color image preprocessing pipelines, related to Figure 1**

**(A)** Single-color image stack preprocessing pipeline. Raw dual-view image stacks were first deconvolved using DEXP (Dataset EXploration & Processing), a command-line image-processing library for light-sheet microscopy datasets, to generate deconvolved image stacks for each view. The deconvolved stacks were then processed using DEXP for dehazing, denoising, dual-view alignment, and fusion to produce fused image stacks. Finally, the fused stacks were processed using a Python script to remove ectoplacental region and perform spatiotemporal registration, yielding the final registered image stacks for downstream analysis.

**(B)** Dual-color image stack preprocessing pipeline. The reference channel was processed as described in (A) to generate fused and registered reference stacks, ectoplacental region masks, and reference-derived fusion and registration parameters. The reporter/TF channel was fused using the reference-derived fusion parameters without dehazing or denoising. The resulting stacks were subsequently processed using the ectoplacental region masks and spatiotemporal registration parameters derived from the reference channel to produce registered reporter stacks for downstream dual-color analysis.

Images shown in (A) are maximum-intensity projections along the z-axis from the dataset nG20220907 at time point 300. Images shown in (B) are maximum-intensity projections along the z-axis from the dataset T20250325, with the reference channel shown at time point 68 and the reporter/TF channel shown at time point 10. These two time points correspond to the same developmental stage. D and V indicate the dorsal and ventral poles, respectively. Scale bar, 200 µm.

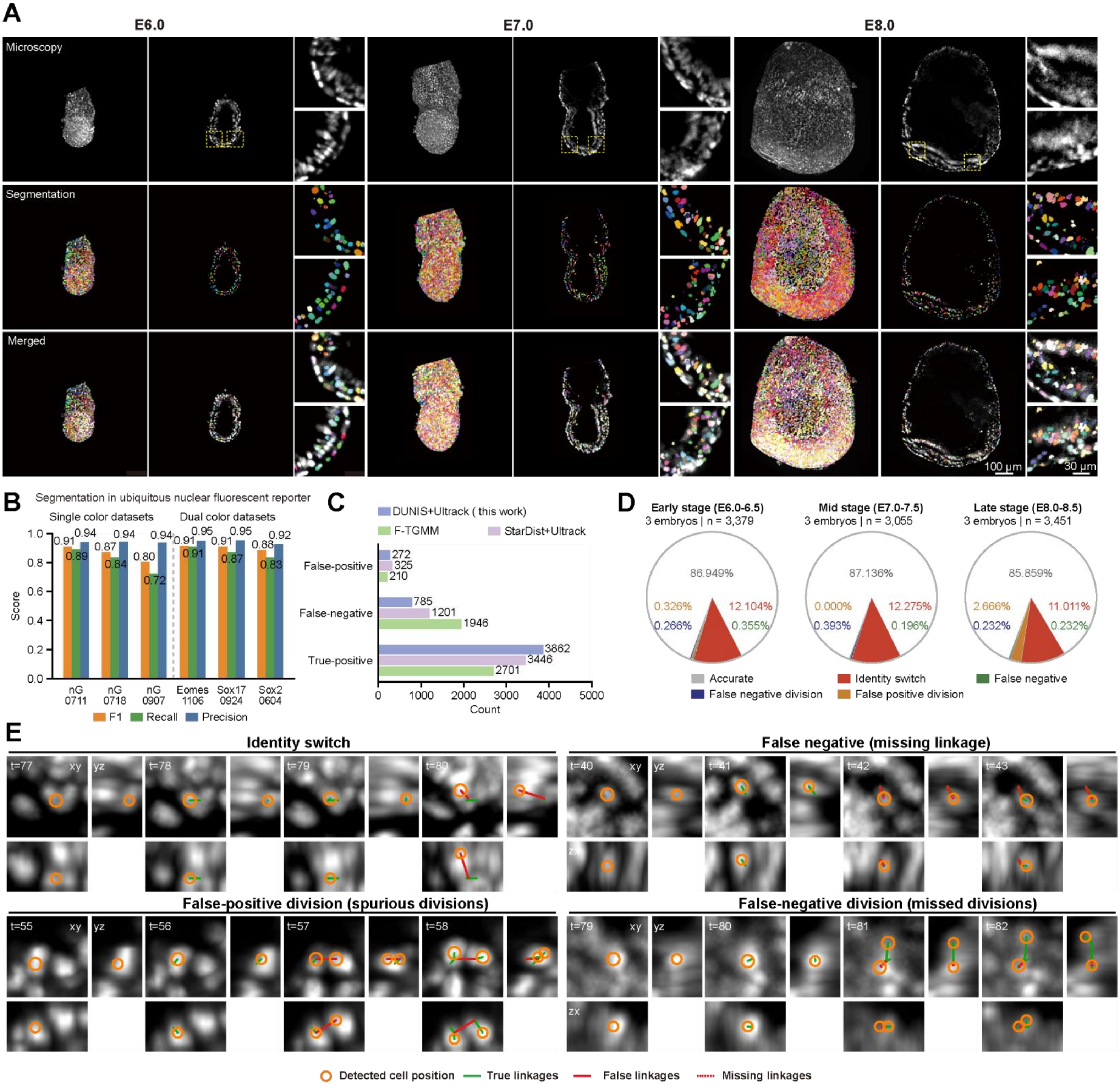

A
E6.0
E7.0
E8.0
Microscopy
Segmentation
Merged
100 µm
30 µm
B
Segmentation in ubiquitous nuclear fluorescent reporter
Single color datasets
Dual color datasets
Score
1.0
0.8
0.6
0.4
0.2
0.0
0.91 0.89 0.94
0.87 0.84 0.94
0.80 0.72 0.94
0.91 0.91 0.95
0.91 0.87 0.95
0.88 0.83 0.92
nG 0711
nG 0718
nG 0907
Eomes 1106
Sox17 0924
Sox2 0604
F1
Recall
Precision
C
DUNIS+Ultrack ( this work)
F-TGMM
StarDist+Ultrack
False-positive
272
325
210
False-negative
785
1201
1946
True-positive
3862
3446
2701
0 1000 2000 3000 4000 5000
Count
D
Early stage (E6.0-6.5)
3 embryos | n = 3,379
86.949%
0.326%
12.104%
0.266%
0.355%
Mid stage (E7.0-7.5)
3 embryos | n = 3,055
87.136%
0.000%
12.275%
0.393%
0.196%
Late stage (E8.0-8.5)
3 embryos | n = 3,451
85.859%
2.666%
11.011%
0.232%
0.232%
Accurate
Identity switch
False negative
False negative division
False positive division
E
Identity switch
t=77 xy yz
t=78
t=79
t=80
False negative (missing linkage)
t=40 xy yz
t=41
t=42
t=43
zx
False-positive division (spurious divisions)
t=55 xy yz
t=56
t=57
t=58
False-negative division (missed divisions)
t=79 xy yz
t=80
t=81
t=82
zx
Detected cell position
True linkages
False linkages
Missing linkages

**Figure S5. Quantitative analysis of nuclear segmentation and tracking, related to Figure 1**

**(A)** Representative nuclear segmentation results at E6.0, E7.0 and E8.0. Max projections, representative slice and enlarged regions are shown for the raw images, segmentation results and their overlays. Each colour in the segmentation images denotes an individual nuclear instance. Scale bars, 100 µm for low-magnification images and 30 µm for enlarged regions.

**(B)** Segmentation performance across single- and dual-colour datasets. In both configurations, segmentation was evaluated using the ubiquitous nuclei fluorescence channel. Bars show the median F1 score, recall and precision across nine manually annotated regions of interest (ROIs) per embryo, three embryos per imaging configuration and 54 ROIs in total.

**(C)** Segmentation comparison among our DUNIS+Ultrack pipeline, StarDist+Ultrack[2,3] and F-TGMM across 54 manually annotated ROIs. The F-TGMM[4] was evaluated using its post-tracking segmentation output.

**(D)** Manual linkage-level quality control of automated cell tracking across early, middle and late developmental stages. Automated trajectories were examined against the corresponding raw images in Mastodon. Three embryos were evaluated per interval, comprising 3,379, 3,055 and 3,451 linkage annotations, respectively. Correct associations accounted for 86.949%, 87.136% and 85.859% of the annotations in the three intervals; identity switches accounted for 12.104%, 12.275% and 11.011%, respectively. The remaining annotations comprised false-negative linkages, false-negative divisions and false-positive divisions.

**(E)** Representative frames illustrating the 4 tracking-error categories. An identity switch denotes an association between different biological cells in consecutive frames; a false-negative denotes a missing association between consecutive detections of the same cell; a false-positive division denotes a spurious daughter branch; and a false-negative division denotes a division that was not correctly reconstructed. Orthogonal views are indicated by xy, yz and zx. Orange circles mark detected cell positions, green lines indicate correct linkages, red solid lines indicate incorrect linkages and red dotted lines indicate missing linkages.

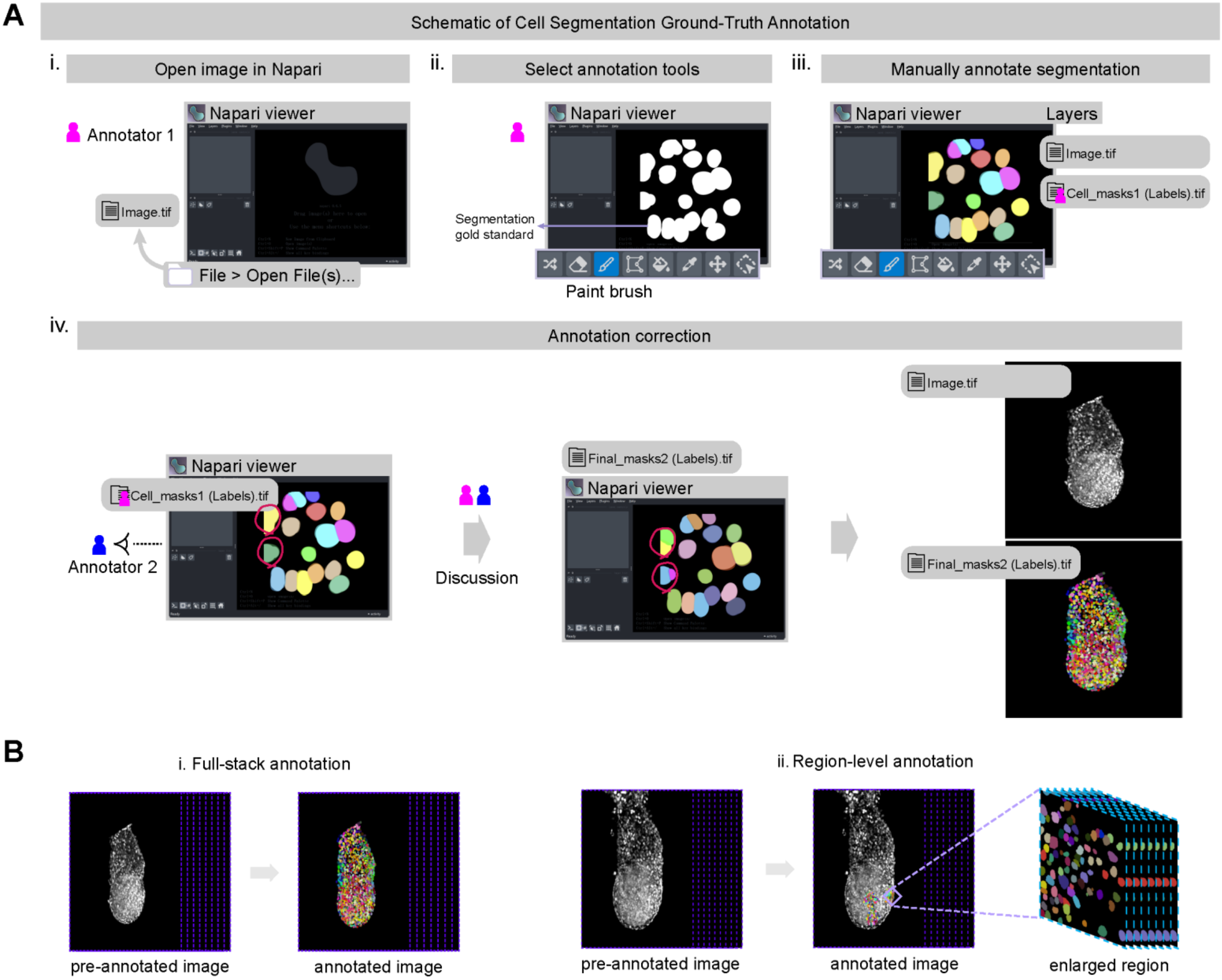


**Figure S6. Ground-truth annotation workflow for full-stack and region-level cell segmentation in mouse embryos, related to Figure 1**

**(A)** Workflow for generating and reviewing manual annotations in napari. (i) A fluorescence image stack is loaded into the viewer. (ii and iii) The first annotator delineates individual nuclei using the painting tools in a Labels layer, assigning a distinct instance label to each nucleus. (iv) A second annotator reviews the initial masks against the fluorescence images. Discrepancies are discussed, and the masks are corrected to generate the final ground-truth annotation. Magenta outlines highlight examples of instances undergoing review and correction. The fluorescence image and corresponding final instance-label mask are shown at right. Colors distinguish individual nuclear instances.

**(B)** Annotation at two spatial scales. (i) Full-stack annotation, in which nuclei are delineated throughout the acquired three-dimensional image stack. One full-stack annotation ground truth dataset was generated, including 2182 three-dimensional cells. (ii) Region-level annotation, in which nuclei are delineated within selected three-dimensional subvolumes. The enlarged view illustrates nuclear instance labels across successive optical sections of an annotated region. Ground truth of 54 ROIs from six embryos was generated, including 4,647 three-dimensional cells in total. ROI, region of interest.

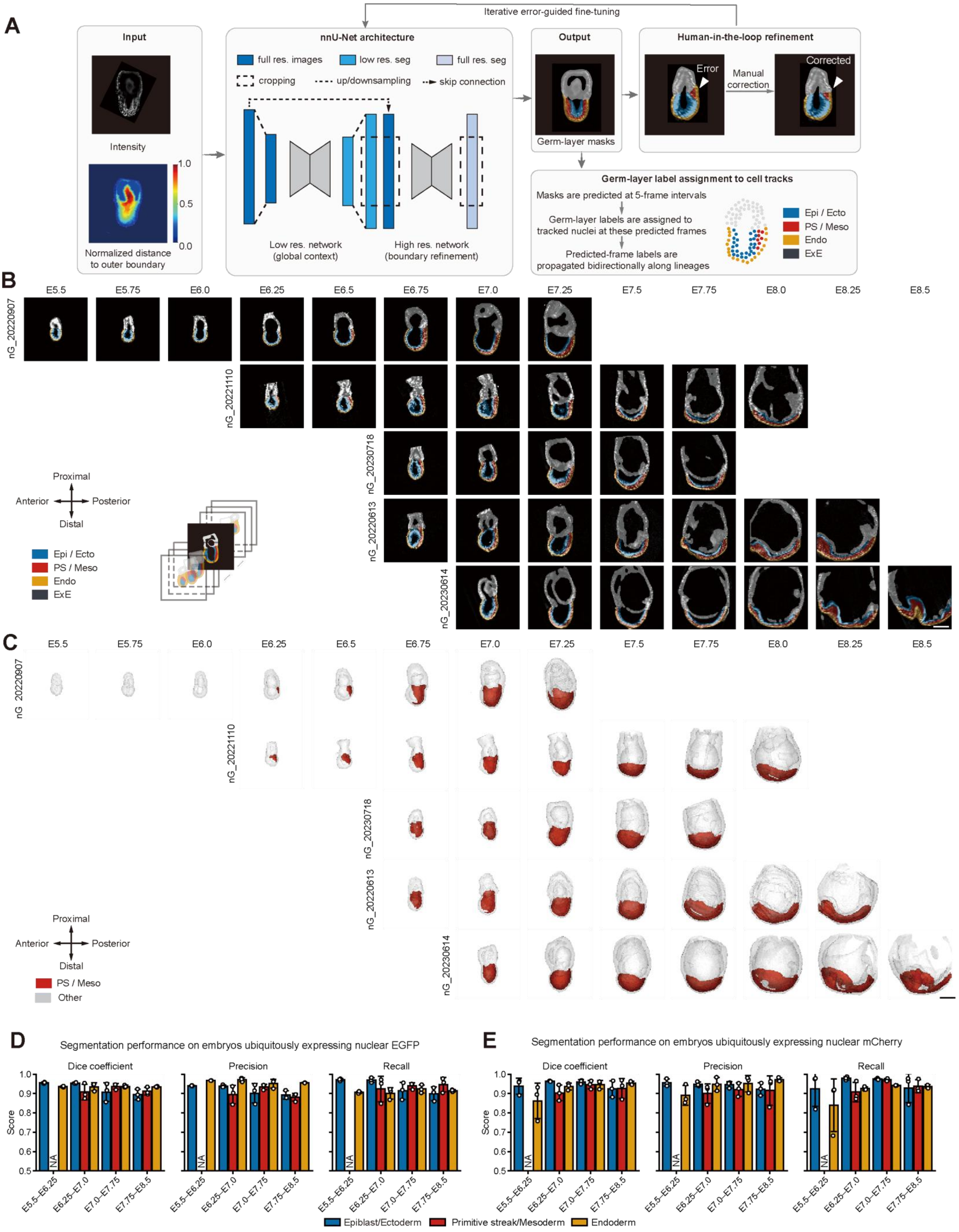

A
Iterative error-guided fine-tuning
Input
Intensity
1.0
0.5
0.0
Normalized distance to outer boundary
nnU-Net architecture
full res. images
low res. seg
full res. seg
cropping
up/downsampling
skip connection
Low res. network (global context)
High res. network (boundary refinement)
Output
Germ-layer masks
Human-in-the-loop refinement
Error
Manual correction
Corrected
Germ-layer label assignment to cell tracks
Masks are predicted at 5-frame intervals
Germ-layer labels are assigned to tracked nuclei at these predicted frames
Predicted-frame labels are propagated bidirectionally along lineages
Epi / Ecto
PS / Meso
Endo
ExE
B
E5.5
E5.75
E6.0
E6.25
E6.5
E6.75
E7.0
E7.25
E7.5
E7.75
E8.0
E8.25
E8.5
nG_20220907
nG_20221110
nG_20230718
nG_20220613
nG_20230614
Proximal
Anterior
Posterior
Distal
Epi / Ecto
PS / Meso
Endo
ExE
C
E5.5
E5.75
E6.0
E6.25
E6.5
E6.75
E7.0
E7.25
E7.5
E7.75
E8.0
E8.25
E8.5
nG_20220907
nG_20221110
nG_20230718
nG_20220613
nG_20230614
Proximal
Anterior
Posterior
Distal
PS / Meso
Other
D
Segmentation performance on embryos ubiquitously expressing nuclear EGFP
Dice coefficient
Precision
Recall
Score
1.0
0.9
0.8
0.7
0.6
0.5
NA
NA
NA
E5.5–E6.25
E6.25–E7.0
E7.0–E7.75
E7.75–E8.5
E5.5–E6.25
E6.25–E7.0
E7.0–E7.75
E7.75–E8.5
E5.5–E6.25
E6.25–E7.0
E7.0–E7.75
E7.75–E8.5
E
Segmentation performance on embryos ubiquitously expressing nuclear mCherry
Dice coefficient
Precision
Recall
Score
1.0
0.9
0.8
0.7
0.6
0.5
NA
NA
NA
E5.5–E6.25
E6.25–E7.0
E7.0–E7.75
E7.75–E8.5
E5.5–E6.25
E6.25–E7.0
E7.0–E7.75
E7.75–E8.5
E5.5–E6.25
E6.25–E7.0
E7.0–E7.75
E7.75–E8.5
Epiblast/Ectoderm
Primitive streak/Mesoderm
Endoderm

**Figure S7. Germ-layer segmentation, temporal label assignment and holdout evaluation, related to Figure 2**

**(A)** Overview of the germ-layer segmentation and cell-label assignment workflow. The two input channels were nuclear fluorescence images from the ubiquitously expressing reporter and the corresponding normalized distance-to-boundary maps. A customized two-channel nnU-Net[5] used a low-resolution network to capture whole-embryo spatial context, followed by a cascaded full-resolution network for boundary refinement (Isensee et al., 2021). Predictions containing critical errors were manually corrected and incorporated into subsequent rounds of error-guided fine-tuning. Germ-layer masks were predicted at 5-frame intervals, and germ-layer labels were assigned to tracked nuclei at these frames; labels were then propagated bidirectionally along cell lineages. Colours denote epiblast/ectoderm (blue), primitive streak/mesoderm (red), endoderm (yellow) and extraembryonic tissue (gray). Abbreviations: res, resolution; seg, segmentation; Epi/Ecto, epiblast/ectoderm; PS/Meso, primitive streak/mesoderm; Endo, endoderm; ExE, extraembryonic compartment.

**(B)** Representative slices showing germ-layer masks overlaid on the ubiquitous nuclear fluorescence in different embryos between E5.5 and E8.5. The schematic indicates the embryonic orientation and the representative slices are displayed.

**(C)** Renderings of reconstructed primitive streak/mesoderm corresponding to the embryos and developmental stages shown in B. The reconstructed tissue is highlighted in red, whereas the remaining segmented tissues are shown in light grey to illustrate its spatial distribution within the embryo. Scale bars, 200 μm (B,C).

**(D-E)** Evaluation of germ-layer segmentation in a holdout dataset from embryos ubiquitously expressing nuclear EGFP or mCherry. Dice coefficient, precision and recall were calculated independently for epiblast/ectoderm, primitive streak/mesoderm and endoderm in manually annotated three-dimensional stacks from four developmental stages. Bars show the mean, error bars indicate the s.d. and open circles denote individual 3D stacks. Three stacks were evaluated per developmental interval. Since primitive streak has not emerged before E6.25, primitive streak/mesoderm was not evaluated during the earliest interval and therefore marked as NA.

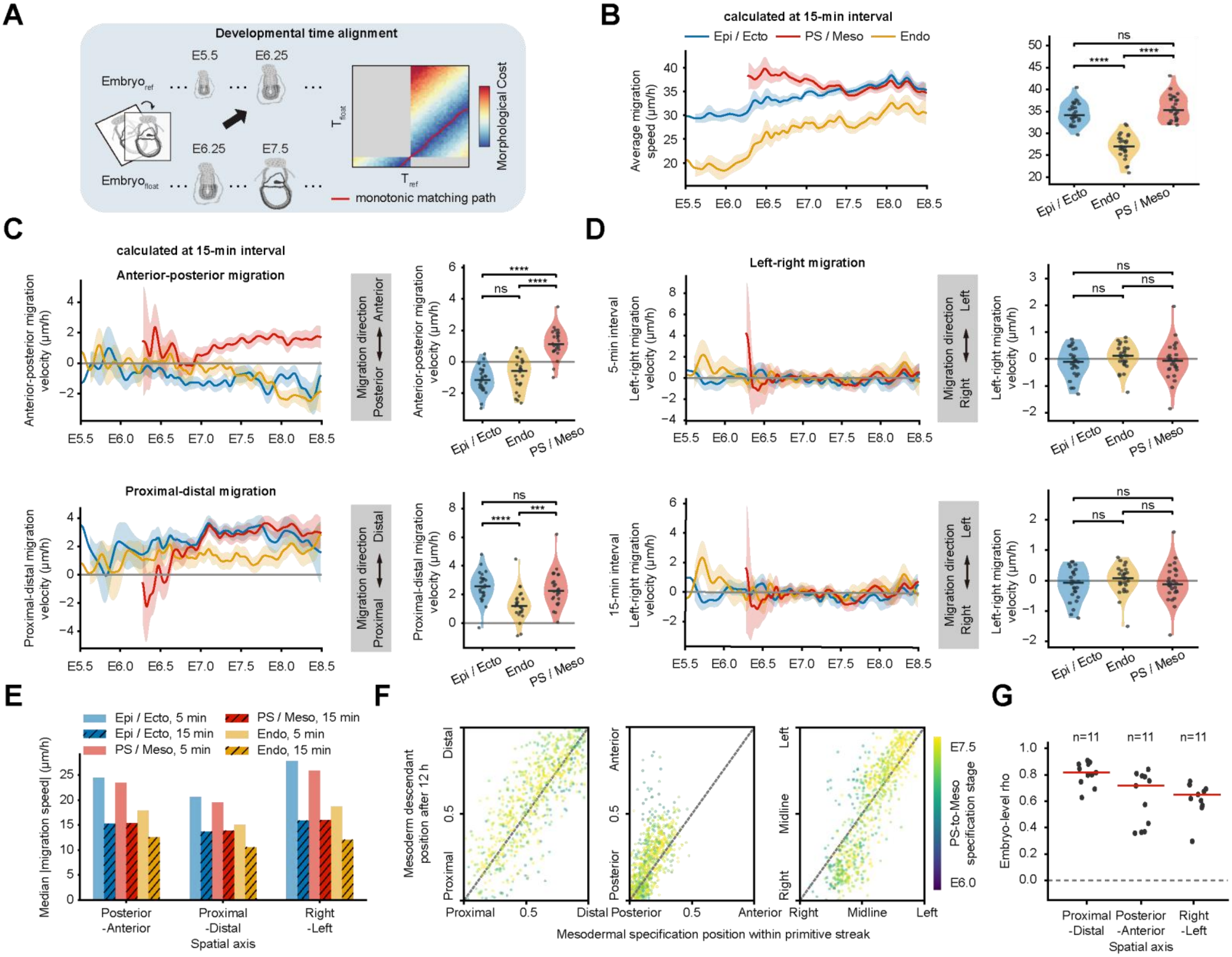

A
Developmental time alignment
E5.5
E6.25
$Embryo_{ref}$
E6.25
E7.5
$Embryo_{float}$
$T_{float}$
$T_{ref}$
Morphological Cost
monotonic matching path
B
calculated at 15-min interval
Epi / Ecto
PS / Meso
Endo
Average migration speed (μm/h)
40
35
30
25
20
E5.5 E6.0 E6.5 E7.0 E7.5 E8.0 E8.5
ns
****
****
50
45
40
35
30
25
20
Epi / Ecto
Endo
PS / Meso
C
calculated at 15-min interval
Anterior-posterior migration
Anterior-posterior migration velocity (μm/h)
4
2
0
−2
E5.5 E6.0 E6.5 E7.0 E7.5 E8.0 E8.5
Migration direction
Posterior ↔ Anterior
Anterior-posterior migration velocity (μm/h)
6
4
2
0
−2
****
ns
****
Epi / Ecto
Endo
PS / Meso
Proximal-distal migration
Proximal-distal migration velocity (μm/h)
4
2
0
−2
−4
E5.5 E6.0 E6.5 E7.0 E7.5 E8.0 E8.5
Migration direction
Proximal ↔ Distal
Proximal-distal migration velocity (μm/h)
8
6
4
2
0
ns
****
***
Epi / Ecto
Endo
PS / Meso
D
Left-right migration
5-min interval
Left-right migration velocity (μm/h)
8
6
4
2
0
−2
−4
E5.5 E6.0 E6.5 E7.0 E7.5 E8.0 E8.5
Migration direction
Right ↔ Left
Left-right migration velocity (μm/h)
3
2
1
0
−1
−2
ns
ns
ns
Epi / Ecto
Endo
PS / Meso
15-min interval
Left-right migration velocity (μm/h)
6
4
2
0
−2
E5.5 E6.0 E6.5 E7.0 E7.5 E8.0 E8.5
Migration direction
Right ↔ Left
Left-right migration velocity (μm/h)
2
1
0
−1
−2
ns
ns
ns
Epi / Ecto
Endo
PS / Meso
E
Epi / Ecto, 5 min
Epi / Ecto, 15 min
PS / Meso, 5 min
PS / Meso, 15 min
Endo, 5 min
Endo, 15 min
Median |migration speed| (μm/h)
25
20
15
10
5
0
Posterior -Anterior
Proximal -Distal
Right -Left
Spatial axis
F
Mesoderm descendant position after 12 h
Proximal 0.5 Distal
Proximal 0.5 Distal
Posterior 0.5 Anterior
Posterior 0.5 Anterior
Right Midline Left
Right Midline Left
Mesodermal specification position within primitive streak
PS-to-Meso specification stage
E7.5
E6.0
G
n=11
n=11
n=11
Embryo-level rho
1.0
0.8
0.6
0.4
0.2
0.0
Proximal -Distal
Posterior -Anterior
Right -Left
Spatial axis

**Figure S8. Sensitivity and 12-h follow-up analyses of germ layer-specific migration and PS-to-mesoderm spatial correspondence, related to Figure 2**

**(A)** Schematic of developmental time alignment. Morphological differences between reference and query embryos define a pairwise cost matrix. Dynamic programming identifies a monotonic mapping between their developmental trajectories; the red line indicates the optimal alignment path.

**(B)** Fifteen-minute sensitivity analysis of cell migration speed across different germ layers. Migration speed was calculated across a three-frame native lag ($t \rightarrow t+3$), corresponding to 15 min at a native acquisition interval of 5 min. Curves show embryo-equal stage-aligned means ± SEM; the violin plot shows one summary value per embryo, with horizontal lines indicating group medians. Each of the 26 embryos contributed only when all three tissue groups were simultaneously observed for at least 25 native frames.

**(C)** Fifteen-minute sensitivity analysis of signed anterior–posterior (AP) and proximal–distal (PD) cell migration velocity calculated across a three-frame native lag. Positive values indicate anterior and distal migration, respectively.

**(D)** Embryo-level distributions and stage-aligned time courses of left–right directional migration, shown for 5-min adjacent-frame and 15-min three-frame-lag measurements. Positive and negative values indicate left and right migration, respectively, as labeled in the panel. Each point represents one embryo; horizontal lines indicate across-embryo medians.

**(E)** Descriptive comparison of absolute directional migration velocities along the AP, PD, and LR axes. Solid bars represent 5-min adjacent-frame measurements and hatched bars represent 15-min three-frame-lag measurements. Each bar shows the median across embryos of each embryo’s median absolute migration speed. Sign is discarded, so these values quantify movement magnitude along each axis rather than movement direction.

**(F)** Twelve-hour follow-up of the spatial correspondence between PS-to-mesoderm specification position and the position of observed mesodermal descendants. Normalized positions at the stable PS-to-Meso specification were compared with branch-weighted mean normalized descendant positions 12 h later along the PD, AP and LR axes. Points are colored by the approximate stage of PS-to-Meso specification. The analysis included 11 embryos and 780 PS-to-mesoderm specification events.

**(G)** Embryo-level Spearman correlations for the 12-h spatial correspondence analysis. Each point represents one embryo, and red horizontal lines indicate across-embryo median correlations. Median $\rho$ values were 0.817 for PD, 0.717 for AP and 0.651 for LR axes. The 12-h and 6-h analyses used different embryo cohorts and are therefore presented as separate follow-up analyses rather than a longitudinal comparison.

Statistical comparisons in (B–D) were performed at the embryo level using two-sided paired Wilcoxon signed-rank tests with Benjamini–Hochberg (BH) correction. Brackets indicate pairwise comparisons between populations, with significance denoted as follows: ***, BH-adjusted $q < 0.001$; ****, $q < 0.0001$; ns, $q \geq 0.05$. SEM, standard error of the mean.

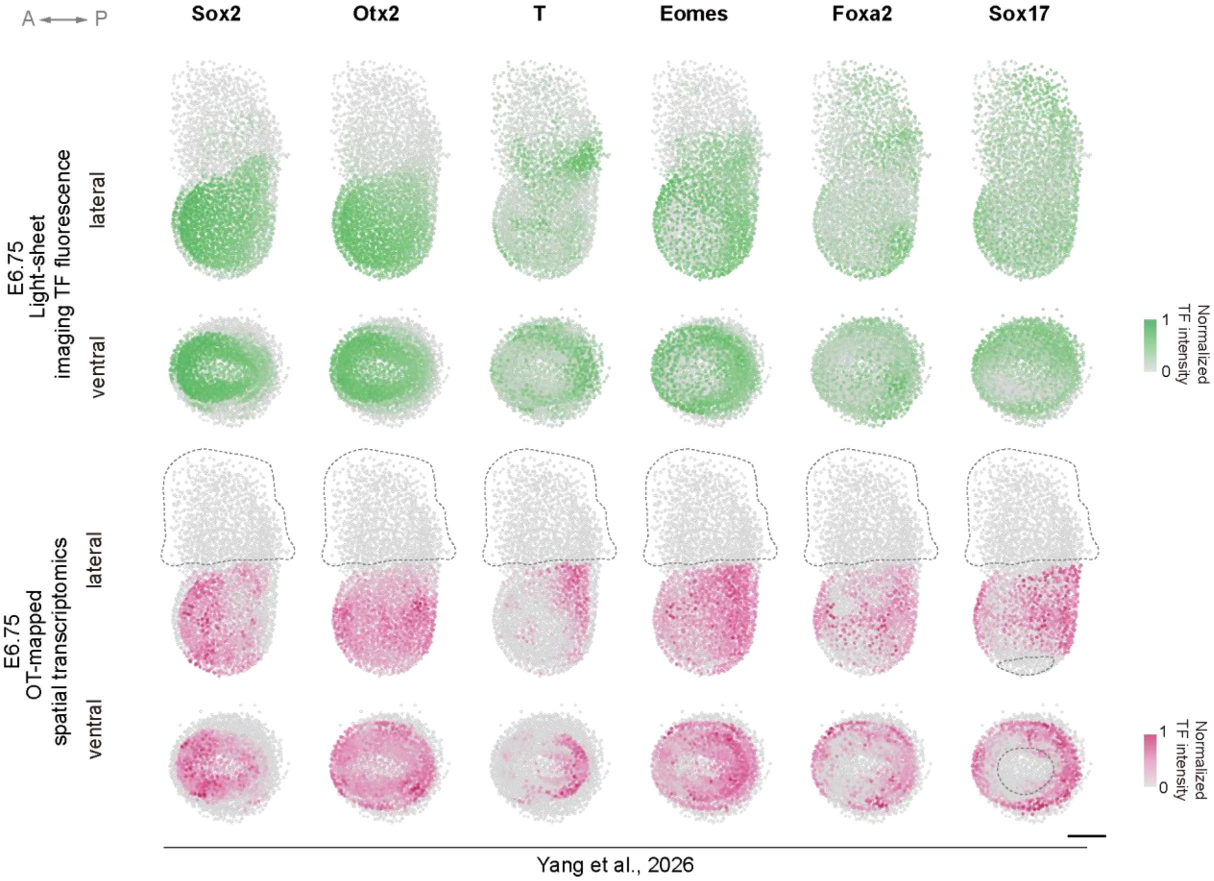


**Figure S9. Integration with Geo-seq spatial transcriptomics validating spatiotemporal gene-expression patterns in the virtual embryos, related to Figure 3**

Light-sheet imaging-derived reporter fluorescence of the virtual embryo was compared with OT-mapped reconstructed 3D spatial RNA expression for six TFs at E6.75. Previously published 3D spatial transcriptomic (ST) data, reconstructed by integrating single-cell RNA-seq profiles with Geo-seq spatial coordinates, were mapped onto target cells in stage-matched virtual embryos reconstructed from light-sheet imaging using unbalanced optimal transport (UOT). Because the Geo-seq reconstruction did not reliably preserve local neighborhood relationships relative to the light-sheet reference, neighborhood change terms were omitted. Spatial distance was retained as a positional constraint, together with a germ-layer mismatch penalty. Columns correspond to the six TFs (Sox2, Otx2, T, Eomes, Foxa2 and Sox17); rows show lateral and ventral views of reporter fluorescence, followed by the corresponding views of OT-mapped reconstructed RNA expression. Reporter fluorescence is shown in green and mapped RNA expression in magenta. Cells with zero intensity are shown in gray. Within each embryo, cells were plotted in ascending order of normalized intensity so that higher-intensity cells were overlaid on lower-intensity cells. Reporter fluorescence and mapped RNA intensities were normalized separately for each TF, with lateral and ventral views sharing the same normalization parameters within each modality. Reporter fluorescence intensities were transformed as $\log10(1 + x)$ and min–max normalized using TF-specific absolute display windows derived from the global intensity distribution across all frames of the imaging time series. Mapped RNA intensities were transformed as $\log10(1 + x)$ at display time and min–max normalized over the full intensity range without percentile clipping. Extra-embryonic cells were excluded from OT mapping because they were not represented in the Geo-seq ST data; their mapped RNA values on the virtual embryos were therefore set to zero, while their reporter fluorescence was retained. Gray dashed outlines indicate regions not covered by the Geo-seq ST data. Scale bars, 100 μm.

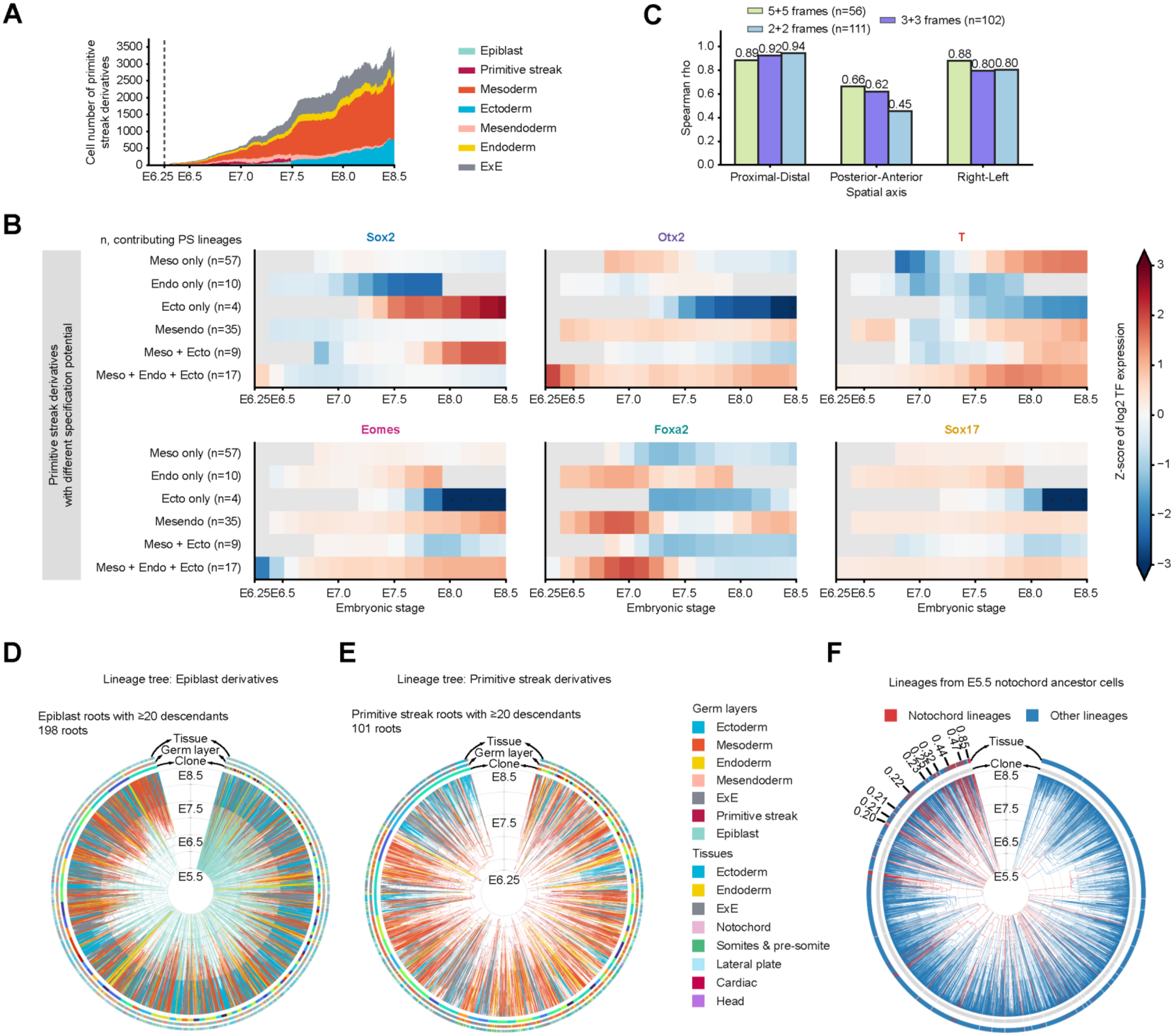

A
Cell number of primitive streak derivatives
3500
3000
2500
2000
1500
1000
500
0
E6.25 E6.5 E7.0 E7.5 E8.0 E8.5
Epiblast
Primitive streak
Mesoderm
Ectoderm
Mesendoderm
Endoderm
ExE
C
5+5 frames (n=56)
2+2 frames (n=111)
3+3 frames (n=102)
Spearman rho
1.0
0.8
0.6
0.4
0.2
0.0
0.89 0.92 0.94
0.66 0.62 0.45
0.88 0.80 0.80
Proximal-Distal
Posterior-Anterior
Right-Left
Spatial axis
B
Primitive streak derivatives with different specification potential
n, contributing PS lineages
Meso only (n=57)
Endo only (n=10)
Ecto only (n=4)
Mesendo (n=35)
Meso + Ecto (n=9)
Meso + Endo + Ecto (n=17)
Sox2
E6.25 E6.5 E7.0 E7.5 E8.0 E8.5
Otx2
E6.25 E6.5 E7.0 E7.5 E8.0 E8.5
T
E6.25 E6.5 E7.0 E7.5 E8.0 E8.5
Meso only (n=57)
Endo only (n=10)
Ecto only (n=4)
Mesendo (n=35)
Meso + Ecto (n=9)
Meso + Endo + Ecto (n=17)
Eomes
E6.25 E6.5 E7.0 E7.5 E8.0 E8.5
Embryonic stage
Foxa2
E6.25 E6.5 E7.0 E7.5 E8.0 E8.5
Embryonic stage
Sox17
E6.25 E6.5 E7.0 E7.5 E8.0 E8.5
Embryonic stage
Z-score of log2 TF expression
3
2
1
0
−1
−2
−3
D
Lineage tree: Epiblast derivatives
Epiblast roots with ≥20 descendants
198 roots
Tissue
Germ layer
Clone
E8.5
E7.5
E6.5
E5.5
E
Lineage tree: Primitive streak derivatives
Primitive streak roots with ≥20 descendants
101 roots
Tissue
Germ layer
Clone
E8.5
E7.5
E6.25
Germ layers
Ectoderm
Mesoderm
Endoderm
Mesendoderm
ExE
Primitive streak
Epiblast
Tissues
Ectoderm
Endoderm
ExE
Notochord
Somites & pre-somite
Lateral plate
Cardiac
Head
F
Lineages from E5.5 notochord ancestor cells
Notochord lineages
Other lineages
0.20
0.21
0.21
0.22
0.23
0.25
0.32
0.44
0.47
0.85
Tissue
Clone
E8.5
E7.5
E6.5
E5.5

**Figure S10. Characterization of PS-derivative TF states, spatial allocation and lineage structure, related to Figure 4 and 5**

**(A)** Size and germ-layer composition of the complete primitive-streak derivatives cohort across developmental stages. The plot shows the number of PS derived cells at each stage, partitioned by their current germ-layer information. The dashed line marks E6.25, the operational reference for PS onset.

**(B)** TF patterns of primitive-streak derivatives grouped by the complete set of observed terminal leaf labels in each first-PS-rooted lineage. Early-ending branches were retained, and no E8.5 endpoint requirement was imposed. The displayed groups are Meso only, Endo only, Ecto only, Mesendo, Meso + Ecto and Meso + Endo + Ecto; the Endo + Ecto group contained no contributing roots and was omitted. Mesendo is the composite group for subtrees without Ecto leaves that contain Mesendoderm-associated output and/or observed Meso and Endo output. Within 24-template-frame bins, the median signal of each group was compared with the median signal of all primitive-streak-history cells in the same retained frames. Primary bins required at least three active first-primitive-streak lineages in a frame and support in at least half of the frames in the bin.

**(C)** Sensitivity of PS-to-mesoderm spatial correspondence to the consecutive-frame stability definition. Bars show the Spearman correlation along the proximal-distal, posterior-anterior and right-left axes for 5+5 ($n = 56$), 3+3 ($n = 102$) and 2+2 ($n = 111$) stability windows. The primary definition was 3+3, requiring at least three consecutive PS frames before the transition and three consecutive mesoderm frames after it. Source position was measured at the last PS parent. Target position was the branch-mass-weighted centroid of observed current-mesoderm descendants at transition +72 template frames. Positions were normalized using the corresponding-frame robust embryo-proper ranges, including Mesendoderm. n denotes transition events with an observed mesoderm endpoint. The +72 template-frame follow-up is a display-coordinate interval and is not interpreted as six measured hours. These are descriptive correlations from one reconstructed average embryo.

**(D)** Sensitivity of Epiblast-derived lineage trees to observed descendants of ≥20. A descendant which is an observed terminal leaf, is the terminal node of the reconstructed representative single-parent lineage forest of the virtual embryo and may occur before E8.5; early-ending branches were retained. The lineage tree contains 198 Epiblast roots and 32,636 observed terminal leaves.

**(E)** Equivalent threshold sensitivity analysis for primitive-streak-derived lineage trees. The lineage tree contains 101 primitive-streak roots and 7,486 observed terminal leaves. In both panels, observed terminal leaves (descendants) include branches ending before E8.5 and are not required to occur at a common terminal frame. Changing the threshold alters display inclusion only; it does not impose a terminal-survival, functional-importance or branch-continuation criterion.

**(F)** Lineage tree showing all 41 E5.5 cells with at least one E8.5 Notochord descendant. Branches are red when the corresponding node has at least one E8.5 Notochord descendant in its downstream subtree and blue when it has none. The outer ring is red for E8.5 Notochord terminal cells and blue for all other terminal tissue annotations; the gray ring separates the 41 E5.5 ancestor groups. The tree contains 4,840 E8.5 terminal descendants, including 378 Notochord cells and 4,462 cells assigned to other terminal tissues. For ancestor i, the fate commitment score was marked if the score ≥ 0.2.

#### Video S1. Transcription factor expression dynamics in individual mouse embryos, related to Figure 1

Spatiotemporal single-cell visualizations of six transcription factors in individual mouse embryos, organized into three consecutive sections: Foxa2 and Sox17 (S1a), Eomes and T (S1b), and Sox2 and Otx2 (S1c). Each section presents three embryos per transcription factor, with paired ventral and lateral views. Developmental intervals are indicated within individual panels, and the moving indicator below the panels marks developmental progression. Display data ranges were set to 35–100% for Sox17, 20–100% for Foxa2, 40–100% for Eomes, 10–100% for T, 25–100% for Sox2, and 45–100% for Otx2, relative to a reference value defined as the 99.5th percentile of background-corrected, log-transformed expression across all eligible cells and time points in each embryo. Each display range is linearly mapped to the 0–1 color scale, with values beyond the range clipped to its endpoints. Dark purple and yellow indicate low and high relative expression, respectively. A, anterior; P, posterior. Scale bar, 100 µm.

#### Video S2. 4D digital reconstruction of cell lineages during early mouse development, related to Figure 2

Spatiotemporal visualization of cell trajectories in four individual mouse embryos spanning overlapping developmental intervals: E5.5–E7.5, E6.5–E8.0, E7.0–E8.5, and E7.5–E8.5, from left to right. Spheres represent tracked cells, and connecting trajectories visualize their movements during development. Cells are colored according to their annotations, as indicated in the legend. The developmental interval represented by each embryo is indicated above its panel. A, anterior; P, posterior.

#### Video S3. Cell lineage trajectories and tissue organization in the virtual mouse embryo, related to Figure 3

Spatiotemporal visualization of the reconstructed virtual mouse embryo from E5.5 to E8.5. The left column shows cells colored by germ-layer and developmental-state annotations, whereas the right column shows tissue annotations, including ectoderm, endoderm, notochord, somites and presomitic tissue, lateral plate, cardiac and head regions, epiblast, and ExE. Ventral and lateral views are shown in the upper and lower rows, respectively. Spheres and trajectories depict cell positions and reconstructed lineage trajectories, linking developmental progression to the spatial organization of annotated populations. Colors correspond to the accompanying legends. A, anterior; P, posterior.

#### Video S4. Spatiotemporal transcription factor expression in the virtual mouse embryo, related to Figure 4

Reconstructed expression patterns of Sox17, Foxa2, Eomes, T, Sox2, and Otx2 in the virtual mouse embryo from E5.5 to E8.5. Each transcription factor is presented in paired ventral and lateral views. Display data ranges were set to 35–100% for Sox17, 20–100% for Foxa2, 40–100% for Eomes, 10–100% for T, 25–100% for Sox2, and 45–100% for Otx2, relative to the 99.5th percentile of each transcription factor’s background-corrected, log-transformed expression across all cells and all 450 time points in the virtual mouse embryo. Each display range is linearly mapped to the 0–1 color scale, with values outside the range clipped to its endpoints. Dark purple and yellow indicate low and high relative expression, respectively. The current developmental stage is displayed at the upper left. A, anterior; P, posterior. Scale bar, 100 µm.

#### Video S5. Transcription factor expression dynamics across germ layers in primitive streak derivatives, related to Figure 4

Spatial and temporal visualization of transcription factor expression in primitive streak cells and their reconstructed descendants within the virtual mouse embryo from E5.5 to E8.5. Ventral and lateral views on the left highlight this population according to its current germ-layer and developmental-state annotations, with other cells shown in gray. The six plots on the right show temporally smoothed mean normalized expression of Sox17, Foxa2, Eomes, T, Sox2, and Otx2 in the corresponding annotated groups. Expression values are normalized within each transcription factor; extraembryonic cells are excluded from the expression statistics. Curves begin when the selected population becomes available. A, anterior; P, posterior. Scale bar, 100 µm.

#### Video S6. Retrospective tracing of the ectoderm lineage in the virtual mouse embryo, related to Figure 5

Retrospective visualization of the ectoderm lineage from E8.5 back to E5.5 in the reconstructed virtual mouse embryo. At each stage, highlighted cells have an ectoderm fate commitment score greater than 0.8, defined as the number of their reconstructed E8.5 descendants annotated as ectoderm divided by the total number of their reconstructed E8.5 descendants, including extraembryonic cells. The earliest identifiable ancestors meeting this criterion at E5.5 are termed ectoderm lineage founders; cells at subsequent developmental stages are labeled ectoderm lineage. The upper row highlights the selected lineage in yellow, while the lower row shows its stage-specific germ-layer annotations. Ventral and lateral views are shown in the left and right columns; other cells provide gray anatomical context. The timeline indicates developmental stage, and $n$ denotes the number of highlighted lineage cells. A, anterior; P, posterior. Scale bar, 100 μm.

#### Video S7. Bidirectional tracing of the notochord lineage in the virtual mouse embryo, related to Figure 5

Bidirectional visualization of the notochord lineage in the reconstructed virtual mouse embryo. E8.5 notochord cells are retrospectively traced to their earliest identifiable ancestors at E5.5, termed notochord lineage founders. Forward-time visualization then displays the selected high-score notochord lineage cells at successive developmental stages through E8.5, illustrating their changing spatial relationship to the primitive streak. At each stage, highlighted cells have a notochord fate commitment score greater than 0.8, defined as the number of their reconstructed E8.5 descendants annotated as notochord divided by the total number of their reconstructed E8.5 descendants, including extraembryonic cells. The upper row highlights the selected lineage in yellow, with the label “Notochord lineage founders” at E5.5 and “Notochord lineage” at later stages. The lower row displays the corresponding stage-specific germ-layer annotations and additionally highlights current primitive streak cells during forward tracing. Ventral and lateral views are shown in the left and right columns. Other cells are gray. The timeline indicates developmental stage, and $n$ reports the selected lineage-cell count, excluding the additional primitive streak cells. A, anterior; P, posterior. Scale bar, 100 μm.

**Table S1. Summary of image datasets**

| Genotype | Dataset ID | Ubiquitous-expression channel (nm) | TF channel (nm) | Z-step interval (µm) | Temporal resolution (min) Ubiquitous / TF | Retained time points | Approximate stage range |
|---|---|---|---|---|---|---|---|
| nG | nG_20220613[b,c,d,e] | 488 | — | 2.5 | 5 / — | 0–300 | E6.75–E8.0 |
| nG | nG_20220629[b,c,d,e] | 488 | — | 2.5 | 5 / — | 0–200 | E6.0–E7.5 |
| nG | nG_20220817[b,c] | 488 | — | 2.5 | 5 / — | 0–150 | E6.5–E7.5 |
| nG | nG_20220907[a,b,c,d,e] | 488 | — | 2.5 | 5 / — | 0–250 | E5.5–E7.25 |
| nG | nG_20221108[c,d,e] | 488 | — | 2.5 | 5 / — | 0–300 | E6.5–E8.5 |
| nG | nG_20221110[c,d,e] | 488 | — | 2.5 | 5 / — | 0–350 | E6.25–E8.5 |
| nG | nG_20230424[b] | 488 | — | 2.5 | 5 / — | 0–150 | E7.0–E8.0 |
| nG | nG_20230425[c] | 488 | — | 2.5 | 5 / — | 0–100 | E7.0-E7.75 |
| nG | nG_20230614[c] | 488 | — | 2.5 | 5 / — | 0–300 | E7.25-E8.5 |
| nG | nG_20230711[a,b,c] | 488 | — | 2.5 | 5 / — | 0–250 | E7.0–E8.25 |
| nG | nG_20230718[a,b,d,e] | 488 | — | 2.5 | 5 / — | 0–200 | E6.5–E7.5 |
| nG | nG_20240509[b,c,d,e] | 488 | — | 2.5 | 5 / — | 0–200 | E5.5–E7.25 |
| Eomes-rtTA::nMnG | Eomes_20251106[a,d,e] | 561 | 488 | 2.0 | 5 / 25 | 0–200 | E6.25–E8.0 |
| Eomes-rtTA::nMnG | Eomes_20251114[d,e] | 561 | 488 | 2.0 | 5 / 25 | 0–125 | E6.75–E7.75 |
| Eomes-rtTA::nMnG | Eomes_20251121[d,e] | 561 | 488 | 2.0 | 5 / 25 | 0–125 | E6.75–E7.5 |
| Eomes-rtTA::nMnG | Eomes_20251217[d,e] | 561 | 488 | 2.0 | 5 / 25 | 0–150 | E7.5–E8.5 |
| Foxa2-EGFP::nMnG | Foxa2_20251225[d,e] | 561 | 488 | 2.0 | 5 / 25 | 0–200 | E7.5–E8.5 |
| Foxa2-EGFP::nMnG | Foxa2_20260127[d,e] | 561 | 488 | 2.0 | 5 / 25 | 0–250 | E7.0–E8.5 |
| Foxa2-EGFP::nMnG | Foxa2_20260128[d,e] | 561 | 488 | 2.0 | 5 / 25 | 0–250 | E5.75–E7.25 |
| Otx2-mKate2::nG | Otx2_20250607[d,e] | 488 | 561 | 2.0 | 5 / 25 | 0–200 | E7.0–E8.25 |
| Otx2-mKate2::nG | Otx2_20260318[e] | 488 | 561 | 2.0 | 5 / 25 | 0–176 | E6.25–E7.0 |
| Otx2-rtTA::nMnG | Otx2_20260327[e] | 561 | 488 | 2.0 | 5 / 25 | 0–249 | E6.75–E8.5 |
| Sox17-mCherry::nG | Sox17_20250320[c,d,e] | 488 | 561 | 2.0 | 5 / 25 | 0–250 | E7.0–E8.5 |
| Sox17-mCherry::nG | Sox17_20250924[a,c,d,e] | 488 | 561 | 2.0 | 5 / 25 | 0–200 | E6.25–E7.5 |
| Sox17-mCherry::nG | Sox17_20251018[b,c,d,e] | 488 | 561 | 2.0 | 5 / 25 | 0–250 | E7.5–E8.5 |

**Table S1. Summary of image datasets (continued)**

| Genotype | Dataset ID | Ubiquitous-expression channel (nm) | TF channel (nm) | Z-step interval (µm) | Temporal resolution (min) Ubiquitous / TF | Retained time points | Approximate stage range |
| --- | --- | --- | --- | --- | --- | --- | --- |
| Sox2-rtTA::nMnG | Sox2_20250312[d,e] | 561 | 488 | 2.5 | 5 / 25 | 0–300 | E7.0–E8.5 |
| Sox2-rtTA::nMnG | Sox2_20250604[a,d,e] | 561 | 488 | 2.0 | 5 / 25 | 0–300 | E6.0–E7.5 |
| Sox2-rtTA::nMnG | Sox2_20250930[d,e] | 561 | 488 | 2.0 | 5 / 25 | 0–300 | E7.0–E8.5 |
| Sox2-rtTA::nMnG | Sox2_20260313[d,e] | 561 | 488 | 2.0 | 5 / 25 | 0–250 | E7.0–E8.5 |
| T-rtTA::nMnG | T_20250325[d,e] | 561 | 488 | 2.0 | 5 / 25 | 0–250 | E6.25–E8.25 |
| T-rtTA::nMnG | T_20250430[d,e] | 561 | 488 | 2.0 | 5 / 25 | 0–200 | E6.25–E7.25 |
| T-rtTA::nMnG | T_20250923[d,e] | 561 | 488 | 2.0 | 5 / 25 | 0–150 | E7.0–E7.75 |
| T-rtTA::nMnG | T_20251017[d,e] | 561 | 488 | 2.0 | 5 / 25 | 0–200 | E7.5–E8.5 |

**a.** Datasets used for training or testing the cell segmentation pipeline. **b.** Datasets used for quality control of cell tracking. **c.** Datasets used for training or testing the germ-layer segmentation pipeline. **d.** Datasets related to the analyses in Fig. 2. **e.** Datasets related to the construction of the virtual embryo.

**Table S2. Summary of datasets and annotation protocols used in this study**

| Dataset Split | Data Modality | Annotation Strategy | Dataset ID | Temporal Sampling Points | Annotated Regions | Total Cell Count |
|---|---|---|---|---|---|---|
| Training | Whole-expression | Full-stack annotation | nG_20220907_488 | 50 | Entire stack | 2182 |
| Test | Whole-expression | Region-level annotation | nG_20220907_488 | 150, 250, 350 | 9 | 844 |
| Test | Whole-expression | Region-level annotation | nG_20230711_488 | 50, 100, 150 | 9 | 793 |
| Test | Whole-expression | Region-level annotation | nG_20230718_488 | 100, 200, 300 | 9 | 837 |
| Test | Dual-channel | Region-level annotation | Eomes_20251106_561 | 100, 199, 301 | 9 | 747 |
| Test | Dual-channel | Region-level annotation | Sox2_20250604_561 | 102, 199, 299 | 9 | 692 |
| Test | Dual-channel | Region-level annotation | Sox17_20250924_488 | 103, 201, 299 | 9 | 734 |

**Table S3. Detailed information of the ground-truth cell segmentation for the test dataset**

| | ROI ID | Annotator (R1) | Cell counts (R1) | Reviewer | Corrections | Final cell counts | Error rate | Total cell counts |
|---|---|---|---|---|---|---|---|---|
| 1 | nG0711_time_050_Z85Y286X198 | xiaofeng | 132 | kexin | 8 | 136 | 5.88% | 793 |
| 2 | nG0711_time_050_Z114Y602X112 | xiaofeng | 90 | kexin | 8 | 92 | 8.70% | |
| 3 | nG0711_time_050_Z189Y456X130 | xiaofeng | 98 | kexin | 9 | 100 | 9.00% | |
| 4 | nG0711_time_100_Z73Y327X164 | yingying | 136 | kexin | 14 | 130 | 10.77% | |
| 5 | nG0711_time_100_Z198Y696X130 | yingying | 36 | kexin | 5 | 36 | 13.89% | |
| 6 | nG0711_time_100_Z218Y392X114 | shuaifang | 77 | xiaofeng | 13 | 85 | 15.29% | |
| 7 | nG0711_time_150_Z83Y238X114 | shuaifang | 84 | xiaofeng | 10 | 89 | 11.24% | |
| 8 | nG0711_time_150_Z190Y601X103 | kexin | 67 | xiaofeng | 3 | 70 | 4.29% | |
| 9 | nG0711_time_150_Z270Y420X189 | kexin | 55 | xiaofeng | 0 | 55 | 0.00% | |
| 10 | nG0718_time_100_Z112Y384X457 | shuaifang | 150 | kexin | 18 | 141 | 12.77% | 837 |
| 11 | nG0718_time_100_Z136Y558X310 | shuaifang | 85 | kexin | 7 | 91 | 7.69% | |
| 12 | nG0718_time_100_Z174Y413X354 | shuaifang | 83 | kexin | 10 | 83 | 12.05% | |
| 13 | nG0718_time_200_Z162Y284X408 | shuaifang | 61 | kexin | 12 | 57 | 21.05% | |
| 14 | nG0718_time_200_Z169Y420X202 | shuaifang | 85 | kexin | 7 | 89 | 7.87% | |
| 15 | nG0718_time_200_Z191Y572X254 | shuaifang | 87 | kexin | 7 | 91 | 7.69% | |
| 16 | nG0718_time_300_Z83Y248X316 | shuaifang | 94 | kexin | 12 | 91 | 13.19% | |
| 17 | nG0718_time_300_Z115Y464X152 | shuaifang | 89 | kexin | 25 | 81 | 30.86% | |
| 18 | nG0718_time_300_Z204Y684X200 | shuaifang | 103 | kexin | 17 | 113 | 15.04% | |

**Table S3. Detailed information of the ground-truth cell segmentation for the test dataset (continued)**

| | ROI ID | Annotator (R1) | Cell counts (R1) | Reviewer | Corrections | Final cell counts | Error rate | Total cell counts |
|---|---|---|---|---|---|---|---|---|
| 19 | nG0907_time_150_Z90Y266X294 | xiaofeng | 70 | kexin | 3 | 73 | 4.11% | 844 |
| 20 | nG0907_time_150_Z109Y415X262 | xiaofeng | 93 | kexin | 12 | 89 | 13.48% | |
| 21 | nG0907_time_150_Z140Y322X358 | xiaofeng | 130 | kexin | 5 | 127 | 3.94% | |
| 22 | nG0907_time_250_Z71Y253X255 | kexin | 80 | xiaofeng | 0 | 80 | 0.00% | |
| 23 | nG0907_time_250_Z137Y225X164 | kexin | 89 | xiaofeng | 3 | 87 | 3.45% | |
| 24 | nG0907_time_250_Z143Y436X233 | kexin | 91 | xiaofeng | 6 | 87 | 6.90% | |
| 25 | nG0907_time_350_Z128Y202X322 | xiaofeng | 119 | kexin | 2 | 117 | 1.71% | |
| 26 | nG0907_time_350_Z134Y170X384 | xiaofeng | 98 | kexin | 3 | 98 | 3.06% | |
| 27 | nG0907_time_350_Z140Y138X322 | xiaofeng | 92 | kexin | 7 | 86 | 8.14% | |
| 28 | Sox170924_time_103_Z154Y466X372 | kexin | 116 | xiaofeng | 3 | 114 | 2.63% | 734 |
| 29 | Sox170924_time_103_Z200Y596X309 | kexin | 81 | xiaofeng | 0 | 81 | 0.00% | |
| 30 | Sox170924_time_103_Z212Y598X324 | kexin | 89 | xiaofeng | 2 | 87 | 2.30% | |
| 31 | Sox170924_time_201_Z141Y570X299 | kexin | 63 | xiaofeng | 0 | 63 | 0.00% | |
| 32 | Sox170924_time_201_Z190Y500X195 | kexin | 92 | xiaofeng | 1 | 91 | 1.10% | |
| 33 | Sox170924_time_201_Z212Y431X303 | kexin | 70 | xiaofeng | 7 | 76 | 9.21% | |
| 34 | Sox170924_time_299_Z145Y358X252 | kexin | 108 | xiaofeng | 0 | 108 | 0.00% | |
| 35 | Sox170924_time_299_Z236Y533X158 | kexin | 50 | xiaofeng | 3 | 47 | 6.38% | |
| 36 | Sox170924_time_299_Z255Y419X305 | kexin | 68 | xiaofeng | 2 | 67 | 2.99% | |

**Table S3. Detailed information of the ground-truth cell segmentation for the test dataset (continued)**

| | ROI ID | Annotator (R1) | Cell counts (R1) | Reviewer | Corrections | Final cell counts | Error rate | Total cell counts |
|---|---|---|---|---|---|---|---|---|
| 37 | Eomes1106_time_100_Z187Y357X240 | yingying | 72 | xiaofeng | 24 | 69 | 34.78% | 747 |
| 38 | Eomes1106_time_100_Z215Y483X203 | yingying | 66 | xiaofeng | 5 | 67 | 7.46% | |
| 39 | Eomes1106_time_100_Z234Y426X267 | yingying | 86 | xiaofeng | 7 | 85 | 8.24% | |
| 40 | Eomes1106_time_199_Z140Y430X230 | yingying | 106 | xiaofeng | 7 | 108 | 6.48% | |
| 41 | Eomes1106_time_199_Z170Y392X170 | yingying | 90 | xiaofeng | 14 | 87 | 16.09% | |
| 42 | Eomes1106_time_199_Z223Y351X286 | yingying | 77 | xiaofeng | 7 | 75 | 9.33% | |
| 43 | Eomes1106_time_301_Z148Y310X210 | yingying | 61 | xiaofeng | 5 | 64 | 7.81% | |
| 44 | Eomes1106_time_301_Z225Y525X206 | yingying | 81 | xiaofeng | 2 | 82 | 2.44% | |
| 45 | Eomes1106_time_301_Z239Y543X315 | yingying | 110 | xiaofeng | 12 | 110 | 10.91% | |
| 46 | Sox20604_time_102_Z164Y586X241 | xiaofeng | 101 | kexin | 14 | 91 | 15.38% | 692 |
| 47 | Sox20604_time_102_Z232Y653X343 | xiaofeng | 84 | kexin | 21 | 68 | 30.88% | |
| 48 | Sox20604_time_102_Z234Y572X216 | xiaofeng | 63 | kexin | 5 | 64 | 7.81% | |
| 49 | Sox20604_time_199_Z150Y596X236 | xiaofeng | 66 | kexin | 3 | 67 | 4.48% | |
| 50 | Sox20604_time_199_Z177Y717X156 | xiaofeng | 91 | kexin | 5 | 96 | 5.21% | |
| 51 | Sox20604_time_199_Z233Y623X319 | xiaofeng | 81 | kexin | 3 | 84 | 3.57% | |
| 52 | Sox20604_time_299_Z125Y598X215 | xiaofeng | 57 | kexin | 2 | 56 | 3.57% | |
| 53 | Sox20604_time_299_Z233Y751X262 | xiaofeng | 78 | kexin | 1 | 79 | 1.27% | |
| 54 | Sox20604_time_299_Z239Y728X221 | xiaofeng | 104 | kexin | 21 | 87 | 24.14% | |

**Table S4. F-TGMM parameter settings: this work vs Dominguez et al.**

Bold rows indicate adjusted parameters: conn3D and sigmaGaussianBlurBackground differ between the two configurations; anisotropyZ, maxNucleiSize, and minNucleiSize were adjusted in the Dominguez et al. column to match our image acquisition setup, while all other values in that column retain Dominguez’s original settings.

| Parameter | This paper | Martin H. Dominguez |
| --- | --- | --- |
| alphaPercentage | 0.75 | 0.75 |
| **anisotropyZ** | **2.4631/3.08** | **2.4631/3.08** |
| backgroundThreshold | 5 | 5 |
| betaPercentageOfN_k | 2.5 | 2.5 |
| cellDivisionClassifierMethod | DominguezM2021 | DominguezM2021 |
| **conn3D** | **6** | **74** |
| conn3DsvTrim | 6 | 6 |
| maxDistKNNsupervoxel | 40 | 40 |
| maxIterEM | 50 | 50 |
| **maxNucleiSize** | **2500** | **2500** |
| maxNumKNNsupervoxel | 10 | 10 |
| maxPercentileTrimSV | 0.8 | 0.8 |
| **minNucleiSize** | **50** | **50** |
| minTau | 0 | 0 |
| nuPercentageOfN_k | 0.1 | 0.1 |
| persistanceSegmentationTau | 1 | 1 |
| radiusMedianFilter | 2 | 2 |
| regularizePrecisionMatrixConstants_lambdaMax | 0.8 | 0.8 |
| regularizePrecisionMatrixConstants_lambdaMin | 0.02 | 0.02 |
| regularizePrecisionMatrixConstants_maxExcentricity | 16 | 16 |
| **sigmaGaussianBlurBackground** | **10** | **20** |
| SLD_lengthTMthr | 5 | 5 |
| temporalWindowForLogicalRules | 5 | 5 |
| thrBackgroundDetectorHigh | 30 | 30 |
| thrBackgroundDetectorLow | 30 | 30 |
| thrCellDivisionPlaneDistance | 14 | 14 |
| thrCellDivisionWithTemporalWindow | 0.45 | 0.45 |
| thrSplitScore | -1 | -1 |
| tolLikelihood | 1.00E-06 | 1.00E-06 |
| useBlurredImageForBackgroundDetection | 0.7 | 0.7 |
| weightBlurredImageSubtract | 0.6 | 0.6 |

**Table S5. Notochord ancestor contribution table**

| E5.5 ancestor ID | Rank by notochord fate commitment score | Ancestor stage | Number of E8.5 Notochord descendants | Total number of E8.5 terminal descendants | Notochord fate commitment score | Share of all E8.5 Notochord output |
|---|---|---|---|---|---|---|
| A01 | 1 | E5.5 | 17 | 20 | 0.850 | 4.50% |
| A02 | 2 | E5.5 | 34 | 73 | 0.466 | 8.99% |
| A03 | 3 | E5.5 | 48 | 108 | 0.444 | 12.70% |
| A04 | 4 | E5.5 | 7 | 22 | 0.318 | 1.85% |
| A05 | 5 | E5.5 | 13 | 52 | 0.250 | 3.44% |
| A06 | 6 | E5.5 | 6 | 26 | 0.231 | 1.59% |
| A07 | 7 | E5.5 | 49 | 227 | 0.216 | 12.96% |
| A08 | 8 | E5.5 | 9 | 43 | 0.209 | 2.38% |
| A09 | 9 | E5.5 | 15 | 73 | 0.205 | 3.97% |
| A10 | 10 | E5.5 | 1 | 5 | 0.200 | 0.26% |
| A11 | 11 | E5.5 | 12 | 76 | 0.158 | 3.17% |
| A12 | 12 | E5.5 | 2 | 13 | 0.154 | 0.53% |
| A13 | 13 | E5.5 | 4 | 28 | 0.143 | 1.06% |
| A14 | 14 | E5.5 | 2 | 14 | 0.143 | 0.53% |
| A15 | 15 | E5.5 | 8 | 76 | 0.105 | 2.12% |
| A16 | 16 | E5.5 | 7 | 81 | 0.086 | 1.85% |
| A17 | 17 | E5.5 | 36 | 421 | 0.086 | 9.52% |
| A18 | 18 | E5.5 | 29 | 467 | 0.062 | 7.67% |

| E5.5 ancestor ID | Rank by notochord fate commitment score | Ancestor stage | Number of E8.5 Notochord descendants | Total number of E8.5 terminal descendants | Notochord fate commitment score | Share of all E8.5 Notochord output |
| --- | --- | --- | --- | --- | --- | --- |
| A19 | 19 | E5.5 | 6 | 109 | 0.055 | 1.59% |
| A20 | 20 | E5.5 | 17 | 319 | 0.053 | 4.50% |
| A21 | 21 | E5.5 | 4 | 76 | 0.053 | 1.06% |
| A22 | 22 | E5.5 | 4 | 79 | 0.051 | 1.06% |
| A23 | 23 | E5.5 | 6 | 122 | 0.049 | 1.59% |
| A24 | 24 | E5.5 | 2 | 43 | 0.047 | 0.53% |
| A25 | 25 | E5.5 | 4 | 90 | 0.044 | 1.06% |
| A26 | 26 | E5.5 | 9 | 204 | 0.044 | 2.38% |
| A27 | 27 | E5.5 | 2 | 48 | 0.042 | 0.53% |
| A28 | 28 | E5.5 | 1 | 24 | 0.042 | 0.26% |
| A29 | 29 | E5.5 | 1 | 24 | 0.042 | 0.26% |
| A30 | 30 | E5.5 | 4 | 99 | 0.040 | 1.06% |
| A31 | 31 | E5.5 | 2 | 56 | 0.036 | 0.53% |
| A32 | 32 | E5.5 | 1 | 36 | 0.028 | 0.26% |
| A33 | 33 | E5.5 | 1 | 40 | 0.025 | 0.26% |
| A34 | 34 | E5.5 | 1 | 48 | 0.021 | 0.26% |
| A35 | 35 | E5.5 | 3 | 148 | 0.020 | 0.79% |
| A36 | 36 | E5.5 | 2 | 110 | 0.018 | 0.53% |
| A37 | 37 | E5.5 | 2 | 121 | 0.017 | 0.53% |
| A38 | 38 | E5.5 | 1 | 67 | 0.015 | 0.26% |
| A39 | 39 | E5.5 | 3 | 387 | 0.008 | 0.79% |

| E5.5 ancestor ID | Rank by notochord fate commitment score | Ancestor stage | Number of E8.5 Notochord descendants | Total number of E8.5 terminal descendants | Notochord fate commitment score | Share of all E8.5 Notochord output |
| --- | --- | --- | --- | --- | --- | --- |
| A40 | 40 | E5.5 | 2 | 485 | 0.004 | 0.53% |
| A41 | 41 | E5.5 | 1 | 280 | 0.004 | 0.26% |
